# Prior-informed molecular representation learning (PRIMOL) for generalizable drug discovery

**DOI:** 10.64898/2026.12.23.776306

**Authors:** Andrew Z. Zhou, Lia R. Serrano, Yasha Ektefaie, Maha R. Farhat

## Abstract

Molecular property predictors routinely fail to generalize in drug discovery because experimental training sets are sparse, confounded by assay artifacts, or collected in surrogate screens with low biological fidelity. Training blank-slate models on such flawed labels yields models that fit scaffold shortcuts or assay artifacts rather than transferable chemistry. Yet biochemists already possess much of the mechanistic knowledge these models struggle to rediscover. Here, we introduce PRIMOL (Prior-Informed Molecular Representation Learning), a model-agnostic framework that embeds external knowledge directly into molecular representations through an intramolecular, substructure-guided contrastive objective. PRIMOL accepts either explicit medicinal chemistry rules or offline annotations from large language models (LLMs), and adds no inference-time overhead. Across ADMET benchmarks, PRIMOL enforces prescribed priors while preserving predictive accuracy. In drug discovery applications, explicit and LLM-derived priors improve out-of-distribution generalization to structurally novel compounds, de-confound noisy primary screens by suppressing assay-artifact shortcuts, and enable zero-shot cross-assay transfer from surrogate screens to translationally relevant cellular endpoints. By turning both explicit chemical priors and literature-scale LLM reasoning into a direct training signal, PRIMOL produces reliable molecular predictors in the sparse, noisy regimes that define drug discovery.

## Introduction

Machine learning models have become standard tools for molecular property prediction and early-stage drug discovery [1, 2, 3, 4, 5], yet they routinely struggle in real-world discovery [6, 7] due to poor generalizability [8, 9, 10]. Poor generalizability reflects challenges with both training experimental data and model assumptions. Small molecule drug discovery campaigns typically contend with at least one of three data limitations. First, sparse chemical coverage in which measured libraries sample only a tiny fraction of drug-like space [11, 12]. This limitation is further compounded if the measurements are noisy. Second, experimental bias, where primary high-throughput screens are biased by assay artifacts such as pan-assay interference compounds or colloid aggregation [13, 14, 15]. Third, surrogate mismatch, where models trained on abundant biochemical or extracellular proxy screens must transfer zero-shot to costly cellular or *in vivo* endpoints [16, 17].

When training datasets are sparse for the true objective, conventional supervised learning is underspecified [18]: many distinct models fit the training labels equally well while learning fundamentally different structure–activity relationships. Together, these near-equivalent models form a *Rashomon set*, with only a small fraction capturing chemically meaningful mechanisms while the rest exploit scaffold biases or assay shortcuts [19, 20, 21, 22]. We observe this directly in molecular property prediction: replicate models differing only by random seed achieve indistinguishable held-out accuracy while organizing test molecules into divergent local neighborhoods in latent space and disagreeing on which functional groups drive their predictions.

This exposes a central limitation of the prevailing data-only paradigm in biological machine learning: we train models as blank slates on sparse and potentially flawed labels and hope they rediscover chemistry from data alone. Yet, medicinal chemists already possess extensive knowledge distinguishing true mechanism from experimental noise. For instance, there are structural alert catalogs warning of common nuisance substructures [13, 14, 15], and descriptions in the literature of specific assay artifacts [23]. Where structure–activity relationships are too complex to express as a single explicit rule, modern large language models (LLMs) can encode broad biomedical and medicinal chemistry literature and provide task-specific chemical reasoning [24, 25]. Rather than relying purely on inductive pattern matching from imperfect datasets, directly embedding this external knowledge into training can steer models toward mechanistically grounded members of the Rashomon set.

Incorporating external knowledge into molecular models is not new, but existing paradigms face structural trade-offs when translating directional, task-specific chemical hypotheses into learned representations. Self-supervised and knowledge-guided contrastive pre-training frameworks capture general chemical similarity to produce transferable embeddings, yet remain task-agnostic and cannot enforce endpoint-specific hypotheses [26, 27, 28, 29, 30]. Explanation-regularization methods constrain input gradients or attribution priors to suppress spurious features [31, 32], but require differentiable atom- or feature-level targets on the task output, making them ill-suited to holistic, overlapping medicinal chemistry priors. Other debiasing methods, such as Group Distributionally Robust Optimization [33], Deep Feature Reweighting [34], Counterfactual Data Augmentation [35], and Just Train Twice [36], mitigate dataset bias by reweighting training subgroups, retraining final layers, upweighting high-loss training examples, or synthesizing shortcut-free counterfactuals, and are incapable of encoding directional medicinal chemistry priors.

Here, we introduce PRIMOL (Prior-Informed Molecular Representation Learning), a model-agnostic training framework that embeds directed chemical and biological knowledge into molecular representation spaces via an intramolecular, substructure-guided contrastive objective. During training, PRIMOL fragments each molecule and annotates candidate substructures as *plausible* (mechanistically supportive) or *implausible* (unsupportive or artifactual) for a given endpoint using either explicit medicinal chemistry rules (PRIMOL-Rules) or offline, assay-aware LLM voting (PRIMOL-LLM). Jointly optimizing a standard supervised task loss with this substructure-guided contrastive loss enables molecular models to learn from the data, while being steered toward solutions within the Rashomon set that are aligned with the external knowledge. Furthermore, because priors are enforced strictly during training, PRIMOL requires no substructure annotation or language model queries at inference time, thus incurring no inference-time overhead.

We first establish that PRIMOL-Rules reliably steers molecular representations across single and composite priors, shrinks the Rashomon set onto prior-aligned solutions, generalizes zero-shot to unseen chemical motifs, and improves predictive accuracy when priors reflect the underlying mechanism. For endpoints where explicit rules are unavailable, incorporating offline LLM priors (PRIMOL-LLM) into fast graph encoders improves out-of-distribution (OOD) generalizability. Crucially, because guiding representations toward domain-consistent chemistry shifts encoders from dataset-specific correlations to underlying biology, PRIMOL directly addresses three core data bottlenecks of drug discovery: (1) overcoming data sparsity to improve OOD generalization to structurally novel compounds using either explicit or zero-shot LLM priors, (2) overcoming experimental bias by suppressing spurious shortcuts and high-throughput screening artifacts in noisy primary screens, and (3) overcoming surrogate-assay mismatch by distilling LLM biological knowledge for zero-shot cross-assay transfer from inexpensive surrogate screens to translationally relevant cellular endpoints. Across these tasks, we demonstrate that PRIMOL provides a systematic framework for embedding established biochemical reasoning, either explicitly provided by the user or from an LLM, directly into machine learning models where data-only supervision breaks down.

## Results

### The molecular Rashomon set and the PRIMOL framework

In standard molecular property prediction tasks where a molecular graph maps directly to a scalar assay readout, the learned representation is often underspecified because multiple substructural correlations may equally explain the training labels (Figure 1a). To demonstrate this underspecification directly on a chemical-property prediction task, we trained five replicate Directed Message Passing Neural Network (D-MPNN) models [37] on the exact same blood–brain barrier (BBB) permeation split and hyperparameters, varying only the random seed. All five replicates achieved highly similar held-out test AUROC (0.856–0.863, Supplementary Figure S2a), yet organized test molecules into divergent local neighborhoods in latent space (Supplementary Figure S2b), with the mean pairwise Jaccard overlap of the 10 nearest neighbors in the D-MPNN embedding space at 37.9%. Auditing these models with controlled single-group additions across all test molecules revealed that while replicates agreed on strong permeation effectors (e.g., carboxylic acids), they diverged substantially on weaker functional groups (Supplementary Figure S2c-d, Methods, and Supplementary Information). The varied internal representations but nearly identical test performance exemplify a Rashomon set of models.

**Figure 1:**
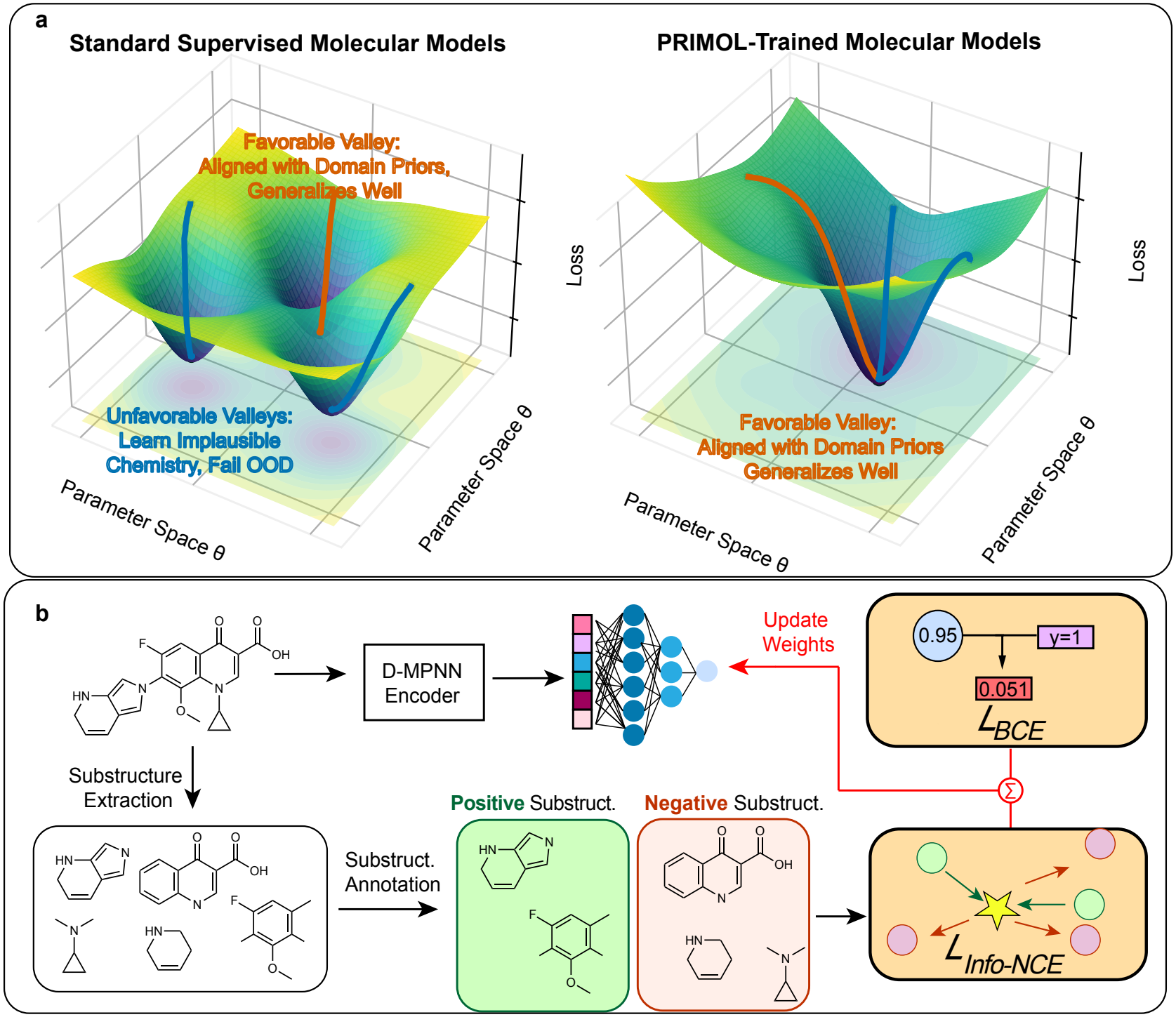
Overview of PRIMOL. **a**, Conceptual illustration of prior-informed training within the Rashomon set. Under standard supervised learning (left), multiple parameter minima achieve similarly low training loss, including solutions that rely on spurious substructural shortcuts and fail out of distribution (OOD). PRIMOL (right) regularizes optimization toward minima consistent with external chemical priors that generalize across structural and assay shifts. **b**, End-to-end training workflow. Each training molecule is encoded by a shared molecular backbone (illustrated for a D-MPNN) to compute the supervised binary cross-entropy loss ( *ℒ*_BCE_), while being decomposed into candidate substructures annotated as plausible (positive, green) or implausible (negative, red). The shared encoder and projection head map parent molecules (yellow star) and substructures into a normalized embedding space governed by an intramolecular multi-positive InfoNCE loss ( *ℒ*_Info-NCE_), pulling each parent representation toward its plausible substructures (green arrows) and away from its implausible substructures (red arrows). Contrastive supervision is applied only during training.

To steer training toward domain-consistent solutions within this Rashomon set, we developed PRIMOL (Prior-Informed Molecular Representation Learning), a model-agnostic training framework that embeds external chemical knowledge directly into molecular representations without modifying inference-time execution (Figure 1b, Methods). For each training molecule, PRIMOL operates in three stages. First, cheminformatic fragmentation extracts a diverse pool of chemically valid substructures from the parent graph (Methods). Second, candidate substructures are partitioned into *plausible* (*P*_*i*_, supportive of the anchor’s label) and *implausible* (*N*_*i*_, unsupportive or artifactual) sets using either deterministic cheminformatics rules (PRIMOL-Rules, Supplementary Figure S1) or large language model annotation voting (PRIMOL-LLM, Supplementary Figure S3), with plausible and implausible assignments inverted symmetrically on inactive (*y*_*i*_ = 0) training anchors so both classes supply directional supervision. Third, the encoder is jointly optimized under a standard supervised task loss on the parent molecule and a multi-positive intramolecular InfoNCE contrastive objective [38] that pulls the parent embedding toward its plausible substructures and repels its implausible substructures. Since all substructure annotation is done at training time, inference remains the same speed as the underlying base model (Figure 1b, Methods).

### Explicit chemical priors steer representations within the Rashomon set

To test whether PRIMOL-Rules steers a model’s chemical logic within the Rashomon set without sacrificing accuracy, we evaluated PRIMOL-Rules across four Therapeutics Data Commons ADMET benchmarks [39]: mutagenicity (AMES), blood–brain barrier penetration (BBB), human intestinal absorption (HIA), and parallel artificial membrane permeability (PAMPA) (Methods). We evaluated five rule families (carbonyl, fluorination, basic aliphatic heterocycle, PAINS/Brenk/NIH/ZINC nuisance alerts, and low TPSA) trained in *amplify* and *suppress* modes (feature-bearing substructures marked plausible vs. implausible) across 20 D-MPNN seeds (Figure 2, Methods, Supplementary Methods). We audited the models by grafting functional groups onto C–H sites of held-out test molecules to measure whether predictions shift in the rule-prescribed direction (“*rule-following rate*”, Methods, Supplementary Methods). A higher rule-following rate indicates that the model internalized the provided rule.

**Figure 2:**
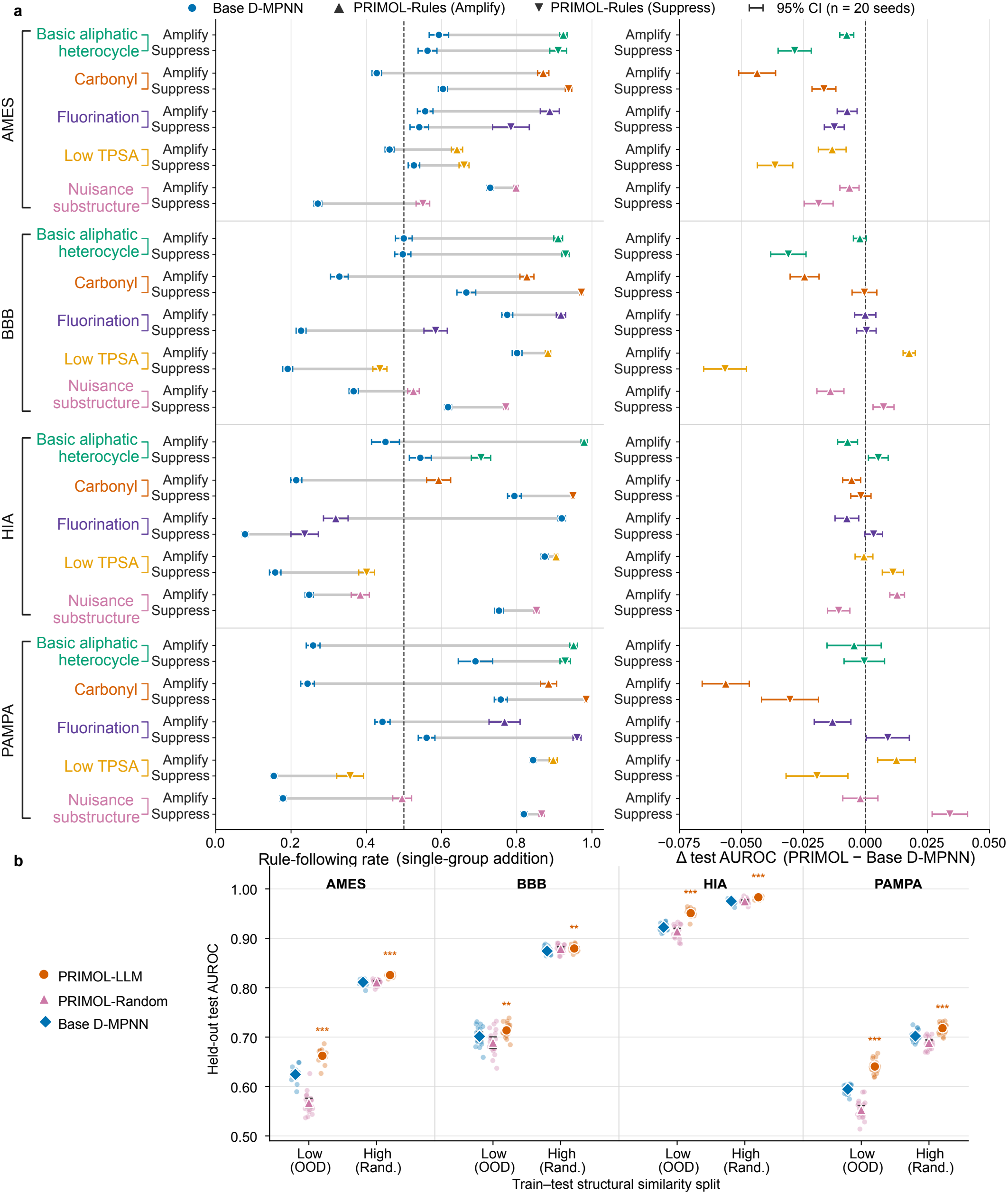
PRIMOL-Rules bidirectionally steers chemical representations while PRIMOL-LLM improves out-of-distribution generalization across ADMET benchmarks. **a**, Single-group addition rule-following rate (left, proportion of feature-changing grafts shifting predictions in the prescribed direction across 67 functional groups) and paired change in held-out test AUROC relative to Base D-MPNN (right, Δ test AUROC, *n* = 20 random seeds per configuration). Filled blue circles denote branch-matched Base D-MPNN, upward triangles (PRIMOL-Rules Amplify) and downward triangles (PRIMOL-Rules Suppress) denote prior-steered models, colored by rule family. Horizontal bars show 95% confidence intervals across seeds. For rule-following rate, higher values always indicate better adherence to the prior. **b**, Held-out test AUROC for PRIMOL-LLM evaluated on a structurally distinct test set. Shown are the mean ±95% CI across Low- and High-Similarity splits. \**p <* 0.05, \*\**p <* 0.01, \*\*\**p <* 10^−3^ vs. Base D-MPNN

PRIMOL raised mean rule-following to 0.753 versus 0.506 for Base D-MPNN and 0.501 for PRIMOL-Random (Methods), exceeding baseline in 39 of 40 configurations (except HIA fluorination, where all fluorinated training compounds carried *Y* = 1, precluding *Y* = 0 contrast pairs). The representation of molecules with identical motifs could be steered in either direction with success. For instance, on BBB, suppress carbonyl rule-following (i.e. adding a carbonyl decreases predictions) increased from 0.67 on the Base D-MPNN to 0.97; on amplify carbonyl adherence increased from 0.33 on the Base D-MPNN to 0.83. Steering preserved held-out AUROC overall (median Δ_AUROC_ = −0.007, IQR −0.017 to 0.000; 31/40 within ±0.02, 37/40 within ±0.04; Figure 2). The only three drops exceeding 0.04 enforced biophysically implausible priors such as suppressing nonpolar low-TPSA motifs on BBB (Δ_AUROC_ = −0.057), amplifying polar carbonyls on passive PAMPA permeation (−0.056), and treating generic carbonyls as mutagenic on AMES (−0.044). On the other hand, steering with biologically plausible priors improved accuracy, with *Amplify Low TPSA* increasing AUROC on BBB (0.872 ± 0.004 → 0.890 ± 0.006, *p* = 5.4 × 10^−12^) and PAMPA (0.753 ± 0.013 → 0.765 ± 0.012, *p* = 2.7 × 10^−3^). As expected, PRIMOL steering to align with domain priors limits the molecular Rashomon set. On the same BBB task above, PRIMOL trained with *Amplify Low TPSA* significantly increased the fraction of curated CNS functional groups yielding unanimous directional shifts across all 20 seeds (80.6% for PRIMOL vs. 55.6% for Base D-MPNN, *p* = 0.022, exact two-sided McNemar’s tests, Methods, Supplementary Figure S4). Control audits on strictly unseen heterocycles and heavier halogens confirm that steering reflects generalizable representation learning rather than substructure memorization (Supplementary Note 1). The framework transfers to prediction from small molecule foundation-model embeddings (MiniMol; Supplementary Note 2), albeit with attenuated steering magnitudes due to lower tunability.

### Composite rules and LLM priors extend steering and improve generalizability

Structure–activity relationships usually depend on nuanced interactions that cannot be specified by a single rule. We hence evaluated composite rules and LLM reasoning as a more flexible approach to injecting priors into the representation. First, we found that PRIMOL can express multiple rules simultaneously using a composite InfoNCE objective (Supplementary Figure S7; Methods). To extend PRIMOL to more complex settings that cannot be adequately summarized into rules, we developed and evaluated PRIMOL-LLM, which queries a large language model (Claude Opus 5.5) offline and blind to training labels to rate candidate training substructures as favorable (+1) or unfavorable (−1) for the target biological assay (Supplementary Figure S9c, Methods, Supplementary Methods). Because these semantic annotations are embedded directly into the molecular encoder during training, PRIMOL-LLM captures literature-derived chemical reasoning while retaining the speed and calibration of a specialized graph encoder at inference time. We emphasize that this presents no risk for pretrained LLM memorization of molecules from confounding evaluation. The LLM is only used on training molecules and never queried on validation or test molecules. Its prompts are label-blind and return only annotations (+1, −1, or 0) on custom-generated fragments.

To test whether LLM-derived priors specifically improve generalization to structurally novel scaffolds, we constructed splits where the train and test molecules were intentionally dissimilar (OOD splits). For this and all following OOD splits, we ensured that the maximum test-to-train Tanimoto Similarity (TS) was at most 0.4 (See Methods and Supplementary Table S2). We also constructed a matched-size stratified random High-Similarity split (MMTS 0.40–0.49, Supplementary Figure S9b). In the Low-Similarity OOD regime (MMTS 0.21-0.28), PRIMOL-LLM delivered significant gains in performance(Figure 2b, mean Δ = 0.031, 20 replicates each), while PRIMOL-Random degraded performance relative to Base D-MPNN on all four OOD splits (mean Δ = −0.030), confirming that semantic prior alignment rather than generic contrastive regularization drives OOD generalization. On High-Similarity splits (Methods) where training-set scaffold correlations remain largely valid at test time, PRIMOL-LLM achieved smaller but significant gains over Base D-MPNN across all four endpoints (mean Δ = 0.011), while PRIMOL-Random remained close to the base model (mean Δ = −0.002). The mean AUROC improvement of PRIMOL-LLM over Base D-MPNN was more than 2.5-fold larger in the Low-Similarity OOD regime than in the High-Similarity regime. Considering these increased gains in low chemical space with low similarity to training data, we hypothesize that when test molecules closely resemble training scaffolds, unconstrained models can still perform well using structural shortcuts. However, when predicting on low-similarity chemical space, the shortcuts become more of a liability. Distilling zero-shot LLM priors into the representation space steers training toward transferable chemistry, offering a flexible approach for building a more robust predictor with no need for explicitly defined rules.

### Both explicit and LLM-derived priors enhance model generalizability on a challenging drug discovery task

To test whether encoding opposing binding mechanisms improves generalization on structurally novel scaffolds, we evaluated PRIMOL-Rules and PRIMOL-LLM on substrate prediction for two human cytochrome P450 isozymes with opposite active-site electrostatics [40] under strict *T* ≤ 0.40 OOD splits (Methods, Supplementary Methods). In CYP2D6, anionic active-site carboxylates (Glu216 and Asp301) form stabilizing salt bridges with protonated basic amines, favoring them as substrates [41]. Conversely, CYP2C9 projects a cationic Arg108 side chain into its active site, coordinating anionic ligands while electrostatically disfavoring protonated basic amines [42] (Figure 3a). If PRIMOL truly enables models to capture underlying binding biology rather than scaffold correlations, steering representations with each isozyme’s concordant electrostatic prior should boost generalization to structurally novel compounds for both isozymes.

**Figure 3:**
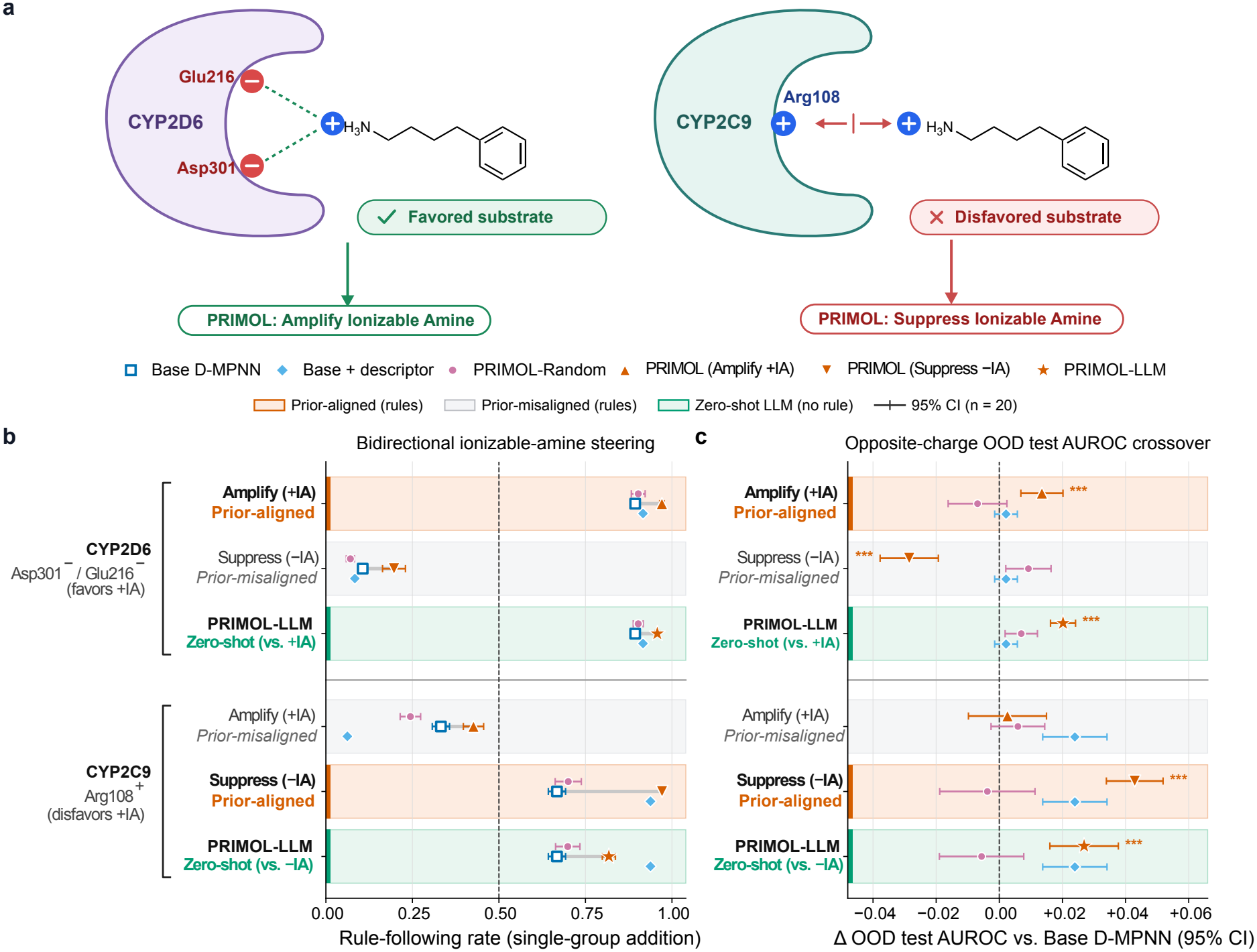
Encoding domain-specific priors with PRIMOL improves test performance on enzyme substrate prediction. **a**, Conceptual overview of the assay type. The two CYP isozymes have different active site electrostatics, changing what types of molecules are likely to be substrates. We used **PRIMOL** to build models that are steered to promote molecules with compatible electrostatics. PRIMOL is then tasked to predict whether molecules are substrates of each of these enzymes. **b**, Rule-following rate across single-group ionizable-amine additions on held-out test molecules for Base D-MPNN (blue squares), D-MPNN + Descriptor (light-blue diamonds; shown as a reference on all rows), PRIMOL-Random (pink circles), PRIMOL-Rules Amplify (+IA, orange upward triangles) and Suppress (−IA, orange downward triangles), and zero-shot PRIMOL-LLM (orange stars, prompted only with the enzyme name without electrostatic hints). When the aligned rule is encoded, the row is highlighted in orange, when the misaligned rule is encoded it is highlighted in grey. PRIMOL-LLM rows are highlighted in green, though PRIMOL-LLM was not prompted or provided the underlying rule. **c**, Paired OOD test AUROC change relative to Base D-MPNN (Δ OOD test AUROC, mean ± 95% CI across *n* = 20 seeds, \*\*\**p <* 10^−3^ versus Base D-MPNN, two-sided paired *t*-test).

Encoding each isoform’s active-site rule with PRIMOL-Rules (*Amplify*/*Suppress* ionizable aliphatic amines) yielded improved OOD performance (Figure 3b,c). On CYP2D6, amplifying amines lifted OOD test AUROC to 0.741±0.014, outperforming Base D-MPNN (0.727±0.005, *p* = 4.5×10^−4^), D-MPNN + Descriptor appending ionizable-amine count to the D-MPNN latent representation (0.730±0.005, *p* = 2.3×10^−3^), and PRIMOL-Random (0.720±0.018, *p* = 1.5×10^−6^). This also raised amine-addition concordance from 0.894 to 0.971 (*p* = 4.9×10^−13^). Imposing the discordant suppress rule dropped AUROC to 0.699±0.017. Conversely, on CYP2C9, where strict OOD splitting leaves Base D-MPNN near chance (0.526±0.015), suppressing amines lifted AUROC to 0.569±0.017, outperforming Base (*p* = 5.3×10^−9^), D-MPNN + Descriptor (0.550±0.013, *p* = 1.2×10^−3^), and PRIMOL-Random (0.522±0.025, *p* = 3.5×10^−8^), and raised suppression concordance from 0.668 to 0.971 (*p* = 2.3×10^−16^). Enforcing the discordant amplify rule yielded no gain (0.529±0.019, *p* = 0.67 vs. Base; −0.040 vs. suppress, *p* = 7.1×10^−8^).

PRIMOL-LLM recovered this opposite-charge selectivity zero-shot when prompted solely with the enzyme name, without mentioning active-site charge or amines (Methods; Supplementary Methods; Supplementary Table S6). On CYP2D6, PRIMOL-LLM lifted amine-addition concordance to 0.958 (*p* = 1.4×10^−10^ vs. Base) and OOD AUROC to 0.748 ± 0.007, outperforming Base D-MPNN (20*/*20 seeds, *p* = 1.9×10^−9^), D-MPNN + Descriptor (*p* = 5.6 × 10^−9^), and PRIMOL-Random (0.734 ± 0.009, *p* = 1.3×10^−7^). On CYP2C9, it lifted amine-suppression concordance to 0.818 (*p* = 3.8×10^−8^ vs. Base) and OOD AUROC to 0.553 ± 0.019, outperforming Base (*p* = 5.3×10^−5^) and PRIMOL-Random (0.521 ± 0.021, *p* = 9.4×10^−7^; Figure 3b,c) while matching D-MPNN + Descriptor without any explicit amine feature or rule.

### Chemical priors overcome experimental confounders by suppressing assay artifacts

A potential consequence of anchoring latent geometry in domain-consistent chemistry is resilience to experimental confounding. We tested this capability first in a controlled synthetic shortcut benchmark, which we constructed by randomly grafting a polar polyethylene glycol (PEG) motif onto 50 training molecules (labeled permeable, *y* = 1) and 50 impermeable (*y* = 0) test molecules on the BBB permeation dataset (Methods). PRIMOL-Rules’s incorporation of an explicit PEG-suppressing prior reduced spurious PEG-associated BBB permeability prediction and significantly improved held-out test AUROC compared to the base model. Similarly, simply using a generic biophysical prior, *Amplify Low TPSA*, reduced the mean increase in predictions from adding a PEG group by 35% and significantly increased test AUROC (See Supplementary Note 3 for more details and Supplementary Figure S10).

We next examined whether this same principle suppresses experimental bias in real primary high-throughput screening when the presence of assay bias is known. Enzyme inhibition screens are frequently confounded by hydrophobic compounds that form colloidal aggregates and non-specifically sequester protein targets, generating false positives [15, 23, 14]. On AmpC *β*-lactamase, Feng *et al*. [43] showed that adding Triton X-100 detergent disrupts colloidal aggregates, separating promiscuous primary-screen artifacts from genuine inhibitors. Using matched PubChem primary and confirmatory screens without and with detergent (AID 485341 and AID 485294), we constructed a split in which training and validation labels came exclusively from the noisy no-detergent primary screen, while test hits were defined as compounds confirmed active in both assays (Methods, Supplementary Methods). Thus, the test set is constructed to be a better proxy of true biology, so models that learn to distinguish real inhibitors from non-inhibitors perform better (Figure 4a). We used PRIMOL-Rules to suppress the shortcut by applying the biophysical prior that non-specific aggregation is driven by lipophilic motifs (*Suppress Low TPSA*). This significantly improved OOD test AUROC to 0.783 ± 0.054, outperforming Base D-MPNN (0.659 ± 0.023; Δ_AUROC_ = +0.124, *p* = 2.1 × 10^−8^), PRIMOL-Random (0.648 ± 0.057, *p* = 4.4 × 10^−9^), and D-MPNN + Descriptor, where whole-molecule TPSA was concatenated to the molecule’s representation (0.656 ± 0.028, *p* = 8.3 × 10^−10^; Figure 4b).

**Figure 4:**
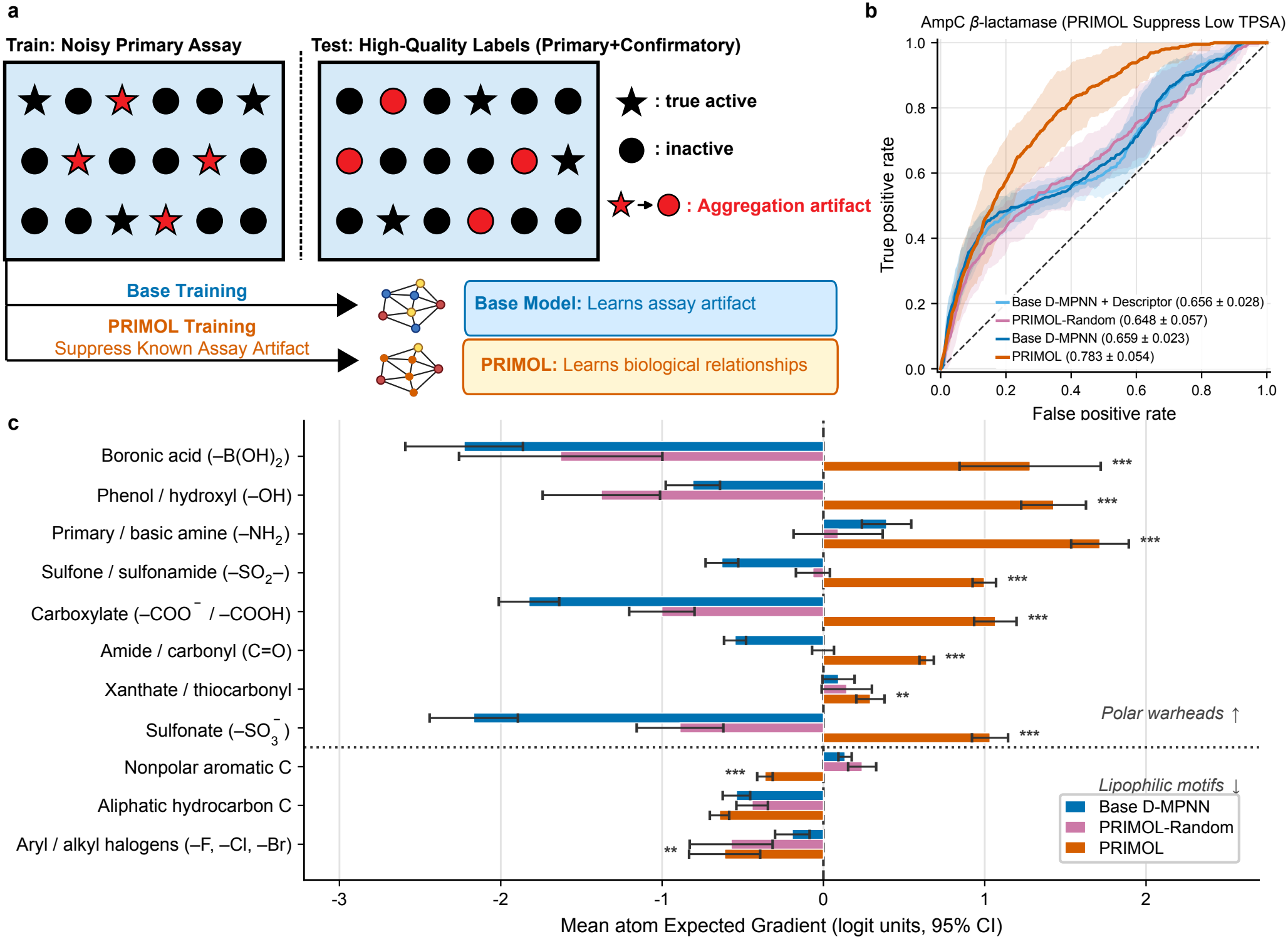
PRIMOL-Rules suppresses assay artifacts and redirects attribution to active-site warheads. **a**, Schematic of primary screening artifact suppression: models are trained solely on a noisy primary assay confounded by aggregation false positives and evaluated on confirmed true actives and inactives validated by an orthogonal counter-screen. **b**, Held-out OOD receiver operating characteristic (ROC) curves on AmpC *β*-lactamase inhibitor prediction (mean ± s.d. across *n* = 20 seeds). Models were trained solely on the noisy no-detergent primary screen and evaluated on confirmed dual-active inhibitors (active in both the primary no-detergent and confirmatory Triton X-100 screens) versus non-inhibitors. **c**, Layer Expected Gradients (EG) atom attributions (mean ± 95% CI; \*\**p <* 0.01, \*\*\**p <* 10^−3^ vs. Base D-MPNN) across all held-out AmpC test molecules and *n* = 20 seeds, showing that PRIMOL (orange) shifts attribution off hydrophobic aggregation-prone motifs and onto polar *β*-lactamase active-site warheads compared with Base D-MPNN (blue) and PRIMOL-Random (pink).

To examine how PRIMOL-Rules shifted feature reliance away from hydrophobic aggregation shortcuts toward plausible polar enzyme inhibiting motifs, we computed Layer Expected Gradients [32, 44] at the pre-pooling atom-embedding layer across all 4,961 held-out test molecules for PRIMOL-Rules and the baselines (Figure 4c, Supplementary Figure S12, Supplementary Methods). Base D-MPNN models trained on the noisy primary screen had a strong positive correlation between full-molecule lipophilicity and predicted activity (*ρ* =+0.371±0.014), which PRIMOL reversed (*ρ* = −0.343±0.049, *p* = 3.0 × 10^−23^; Supplementary Figure S11). At the atom level, Base D-MPNN assigned positive attribution to nonpolar aromatic carbons (+0.13 ± 0.09 logit units) while penalizing canonical polar *β*-lactamase recognition motifs [45, 46, 47], including boronic acids (−2.23±0.78), sulfonates ( −2.17±0.58), carboxylates (−1.82±0.40), phenols/hydroxyls (−0.81±0.36), sulfones/sulfonamides (−0.63 ± 0.22), and amides/carbonyls (−0.55±0.15). Suppressing aggregation artifacts with PRIMOL flipped attribution on nonpolar aromatic carbons negative (−0.36 ± 0.10, *p* = 4.8 × 10^−12^), further suppressed aryl/alkyl halogens (−0.19±0.23 → −0.61 ± 0.47, *p* = 3.6 × 10^−3^), and significantly shifted all eight polar pharmacophore classes upward (Figure 4c). Thus, this broad polarity realignment placed strong positive attribution on both canonical *β*-lactamase warheads (boronic acids, carboxylates, and sulfonates) and generic polar groups (phenols/hydroxyls and amines), redirecting model capacity away from hydrophobic cores. Representative molecule-level decompositions of an aggregator false positive and two confirmed inhibitors illustrate this shift in detail (Supplementary Note 4, Supplementary Figure S12).

### Encoded LLM reasoning enables zero-shot transfer from surrogate screens to cellular assays

We hypothesized that PRIMOL-LLM could leverage the vast knowledge base of LLMs to guide training in complex drug development pre-clinical workflows. To demonstrate this, we considered the challenge of cross-assay transfer. Because physiologically relevant cellular and intracellular assays are often costly and low-throughput, discovery campaigns routinely train models on abundant, inexpensive surrogate screens, such as cell-free biochemical or extracellular assays, to prioritize compounds for secondary testing (Figure 5a). However, the models trained on the surrogate labels inevitably inherit the surrogate’s limitations. Because PRIMOL-LLM can inject LLM knowledge of the surrogate models’ limitations directly into the learned representation, we reasoned it could guide the training of models on the surrogate screen to more robustly transfer to the more relevant endpoint. We evaluated PRIMOL on two different tasks: translating protein binding hits to confirmed cellular inhibitors and translating extracellular broth inhibition to intracellular macrophage efficacy in *Mycobacterium tuberculosis*.

**Figure 5:**
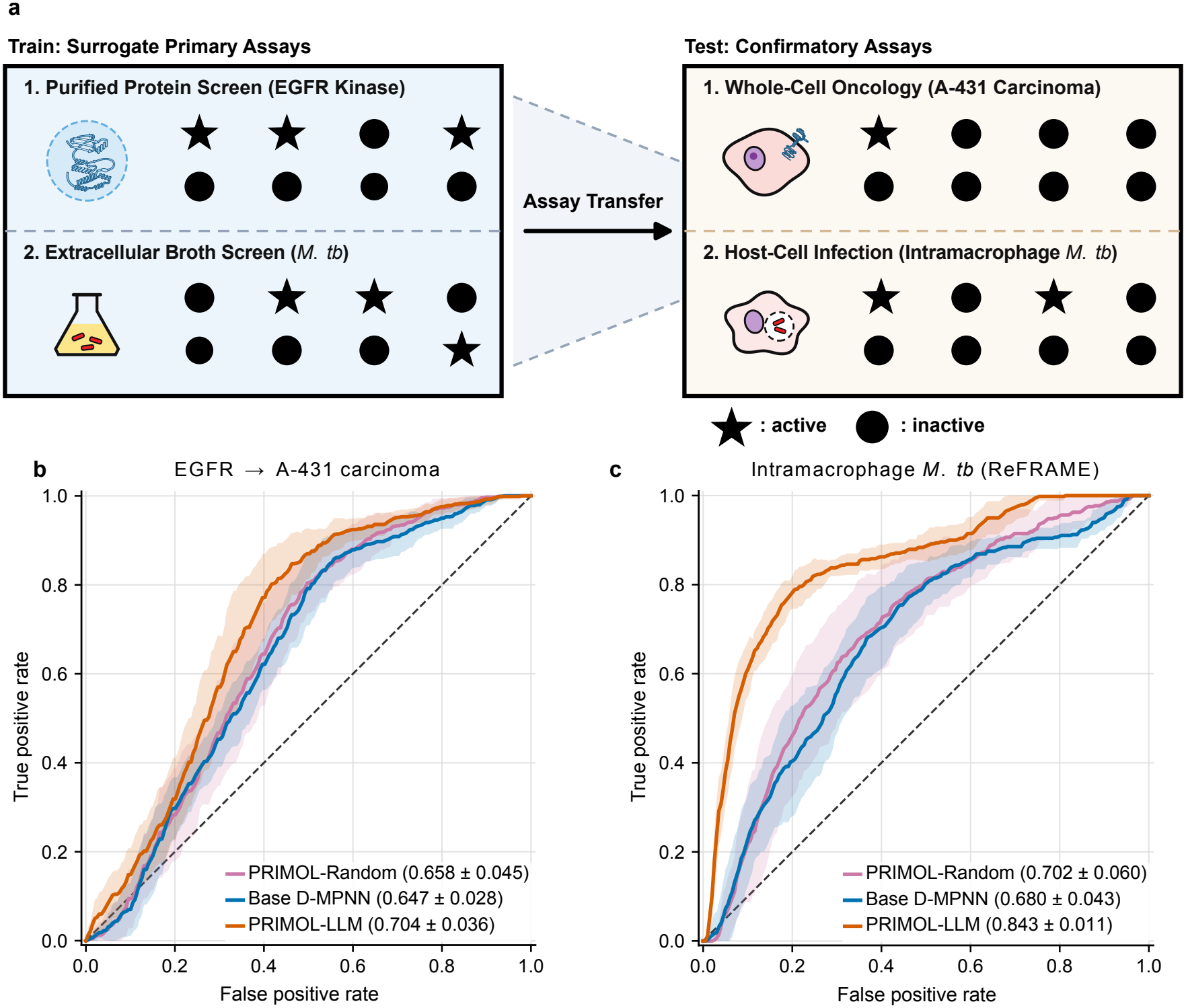
PRIMOL-LLM enables zero-shot cross-assay transfer from inexpensive surrogate screens to translationally-relevant endpoints. **a**, Overview of the cross-assay transfer task. Models are trained exclusively on primary surrogate assays (cell-free EGFR kinase binding or extracellular *M. tuberculosis* broth inhibition) and evaluated on more physiologically relevant secondary endpoints (intact A-431 carcinoma cell antiproliferation or intramacrophage *M. tuberculosis* infection) under out-of-distribution splits. **b**,**c**, ROC curves for the cross-assay transfer for carcinoma cell inhibition and intramacrophage *M. tb* inhibition. Results are over 20 replicates. In both cases, PRIMOL-LLM outperforms baselines significantly.

Conventional target-based drug discovery workflows typically progress from primary cell-free protein-binding assays to downstream whole-cell inhibition assays [48]. As a representative example, we considered cell-free EGFR kinase binding and translation to intact carcinoma. Evaluating paired ChEMBL compounds trained strictly on purified EGFR biochemical inhibition to predict dual biochemical and intact A-431 carcinoma efficacy on an OOD split (Supplementary Methods), the unconstrained Base D-MPNN achieved modest task generalization across all 204 test compounds (AUROC = 0.647 ± 0.028, *n* = 20 seeds). We then trained PRIMOL-LLM models, prompting the LLM to label substructures according to their favorability for whole-cell activity (Methods, Supplementary Methods). These models increased held-out test AUROC significantly to 0.704 ± 0.036 (*p* = 7.0 × 10^−6^ vs. Base; *p* = 2.1 × 10^−5^ vs. PRIMOL-Random, 0.658 ± 0.045; Figure 5b).

To show the generality of this result, we then turned to antitubercular drug discovery. Predicting inhibitory activity against *M. tb* residing inside host macrophages is essential for translational efficacy, in particular for progression to *in vivo* testing [49]. However, intracellular macrophage infection assays are technically demanding and low-throughput, historically restricting them to secondary confirmation of hits identified in routine axenic broth screens [50, 51]. Hence, we evaluated whether models trained on extracellular data with PRIMOL-LLM could serve as a sufficient substitute. We used the ReFRAME library [52], which contains paired extracellular and intracellular *M. tb* screening readouts. As in the protein-to-cellular inhibition example, we constructed a low-similarity train–test split (Methods, Supplementary Methods) in which training and validation labels came exclusively from the extracellular broth screen, whereas test labels came from the intramacrophage infection assay. PRIMOL-LLM raised OOD intramacrophage test AUROC to 0.843 ± 0.011 on this challenging data split, significantly outperforming Base D-MPNN (0.680 ± 0.043, *p* = 4.7 × 10^−12^), and PRIMOL-Random (0.702 ± 0.060, *p* = 1.6 × 10^−9^, Figure 5c, Supplementary Methods). Combined, these results demonstrate that PRIMOL-LLM can leverage abundant primary screening data to prioritize compounds for resource-intensive cellular follow-up assays without hand-crafted structural rules, illustrating a general strategy for cross-assay transfer.

## Discussion

In drug discovery, comprehensive, clean, and fit-for-purpse training data is not common. Instead, discovery teams must build predictors from sparse chemical libraries, noisy primary screens, and biased surrogate assays that only imperfectly reflect downstream biology. Models trained from scratch on such datasets routinely converge to arbitrary solutions within the Rashomon set, achieving high in-distribution accuracy via shortcuts that fail on novel scaffolds or new assay contexts [19, 53, 18]. Reliable generalization in drug discovery requires models that capture underlying biological mechanisms rather than dataset-specific correlations, enabling transfer across unfamiliar chemistry and new assay contexts. Constraining training with established domain knowledge offers a principled path to that goal, yet existing methods for incorporating medicinal chemistry fail to effectively embed directional priors directly into the learned representation space. By translating explicit rules or offline LLM judgments into intramolecular contrastive constraints, PRIMOL directly reshapes the learned molecular representation during training.

Prior-informed representation learning carries two major implications for how discovery teams deploy machine learning. First, it enables previously noisy primary screens and inexpensive surrogate assays to be more valuable training assets for important biological endpoints. Drug discovery programs already generate vast volumes of high-throughput and biochemical screening data, yet these datasets are frequently discounted when modeling complex cellular phenotypes because they are confounded by experimental artifacts or omit key physiological barriers. Our findings suggest that when researchers can articulate the mechanistic discrepancy between a surrogate dataset and the true biological objective, or even simply describe the assay and biological shift to an LLM, encoding that prior directly into training allows models to generalize across assay scales without target-assay labels. Thus, medicinal chemistry expertise could move from manual hit triage into representation design by articulating rules or principles. Second, PRIMOL-LLM points toward a scalable division of labor between large language models and specialized molecular architectures. Directly querying general-purpose language models across millions of virtual library compounds is computationally prohibitive and poorly calibrated, yet LLMs increasingly capture rich biomedical and structure–activity literature that defies explicit rule lists. By using an LLM offline strictly as a prior generator and compiling its chemical reasoning into a fast graph encoder during training, PRIMOL-LLM creates a conduit for advances in LLM chemical reasoning to directly strengthen molecular predictors.

Several limitations and avenues for future work remain. First, because PRIMOL operates through fragment-level contrastive pairs, rules must be expressible at the substructure level. The framework cannot directly specify three-dimensional or long-range spatial relationships between distant functional groups, although global physicochemical properties such as lipophilicity still propagate cleanly from substructure-level supervision. Moreover, while PRIMOL adds zero cost at inference-time, PRIMOL-LLM requires training-time queries to a frontier LLM, introducing annotation cost on large screening datasets and data-privacy concerns for proprietary chemical series. Using locally hosted open-weight LLMs will eliminate much of the training time cost and data-privacy risks. In addition, our current evaluation focuses on small-molecule binary classification. Extending the framework to regression and other decomposable molecular modalities are natural next steps.

Despite these constraints, our results highlight a broader shift from purely data-driven fitting toward hybrid prior-and-data driven representation learning. By turning explicit medicinal chemistry knowledge and literature-scale LLM reasoning into a direct training signal, PRIMOL offers a practical foundation for building reliable diverse molecular predictors across the sparse, noisy, and surrogate-driven datasets typical of early drug discovery.

## Methods

### Datasets and preprocessing

From the Therapeutics Data Commons (TDC) [39], we obtained four binary ADMET benchmarks—mutagenicity (AMES; *n* = 7,278), blood–brain barrier penetration (BBB; *n* = 2,030), human intestinal absorption (HIA; *n* = 578), and parallel artificial membrane permeability (PAMPA; *n* = 2,034), evaluated on their published TDC scaffold splits or paired Low-Similarity OOD versus matched-size random splits for PRIMOL-LLM evaluations. We obtained cytochrome P450 substrate classifications for CYP2D6 (*n* = 664) and CYP2C9 (*n* = 666) from Carbon-Mangels and Hutter [40] (Supplementary Methods). We additionally constructed three cross-assay transfer benchmarks across compounds assayed in both a noisy or surrogate training condition and a downstream evaluation condition: (1) AmpC *β*-lactamase screening triage from PubChem BioAssay [43, 54], assigning training and validation labels from the no-detergent primary screen (AID 485341) and defining held-out test positives as confirmed hits active in both the primary screen and the Triton X-100 detergent counter-screen (AID 485341^+^ ⋀AID 485294^+^), (2) *M. tuberculosis* transfer from the Calibr ReFRAME library [52], assigning training and validation labels from axenic broth inhibition (assay A00095) and held-out test labels from intracellular macrophage activity (assay A00191), and (3) EGFR → A-431 transfer from paired ChEMBL records (*n* = 1,118), defining training and validation positives by purified EGFR kinase inhibition (*CHEMBL203*, IC_50_*/K*_*i*_ ≤ 200 nM) and held-out test positives by dual biochemical inhibition (≤ 200 nM) and intact A-431 carcinoma antiproliferation (*CHEMBL614069*, IC_50_*/*GI_50_ ≤ 500 nM). Out-of-distribution split construction and downsampling protocols are detailed below and in Supplementary Methods. All structures were canonicalized and valence-sanitized in RDKit [55]; entries lacking valid SMILES or definitive activity labels were excluded prior to splitting, and canonical SMILES indexed cached molecular graphs and substructure annotations.

### Evaluation and statistical analysis

Binary classification performance was quantified by the area under the receiver operating characteristic curve (AUROC). Unless otherwise noted, every hyperparameter-selected model configuration was trained and evaluated across *n* = 20 independent random seeds (1,…, 20). All branches within a replicate (PRIMOL, branch-matched Base model, PRIMOL-Random, and D-MPNN + Descriptor) were evaluated on identical train/validation/test splits. Model selection during hyperparameter sweeps used validation-set AUROC only; rule-following audits and test-set metrics were never used for model selection. Summary metrics are reported as mean ± standard deviation (s.d.) across seed replicates or as median and interquartile range (IQR) across configurations. Paired comparisons across shared random seeds or across matched experimental configurations used two-sided paired Student’s *t*-tests; monotonic associations used Spearman’s rank correlation (*ρ*).

### Generation of candidate substructures

For each training molecule, candidate substructures were generated in RDKit [55] by combining five decomposition routines: (1) BRICS retrosynthetic cleavage (retaining both leaf and internal decomposition nodes), (2) Bemis–Murcko scaffold and generic carbon-scaffold extraction, (3) ring-system isolation, (4) RECAP retrosynthetic decomposition (leaf and internal nodes), and (5) matched molecular pair analysis (MMPA) single- and double-cut fragmentation. Raw fragments were stripped of attachment dummy atoms and isotope labels, sanitized, canonicalized, and deduplicated by canonical SMILES. Molecules exceeding 70 heavy atoms were skipped for fragmentation (remaining in *ℒ*_sup_), and candidate fragments were filtered to retain chemically valid substructures containing between 5 and 18 heavy atoms and at most 75% of the parent molecule’s heavy-atom count. Candidates were ranked by structural priority (favoring ring-containing, moderately sized substructures) and filtered to remove near-duplicates (Morgan fingerprint Tanimoto similarity ≥ 0.95, radius 2, 2,048 bits, or substructure-nested fragments differing by ≤ 1 heavy atom). Up to 10 fragments (30 on the synthetic PEG benchmark) maximizing parent heavy-atom coverage were selected. Molecules yielding fewer than 2 valid fragments were excluded from contrastive pairing.

### Substructure annotation via cheminformatics rules (PRIMOL-Rules)

In PRIMOL-Rules, each candidate substructure is annotated using a deterministic function that maps a SMILES string to a label in {+1, −1}. A rule is defined by a chemical property (e.g., presence of a carbonyl group, Crippen logP above a threshold, presence of a screening liability motif) and a direction. Under an *amplify* prior for chemical feature *F*, feature-positive fragments were labeled +1 (plausible) and feature-negative fragments −1 (implausible) on active training anchors (*y*_*i*_ = 1), with polarities inverted (−1 vs. +1) on inactive training anchors (*y*_*i*_ = 0). Under the corresponding *suppress* (reverse) prior, these assignments were swapped, penalizing feature-bearing substructures on active anchors and rewarding them on inactive anchors.

Across the 40-configuration ADMET benchmark (AMES, BBB, HIA, and PAMPA), five rule families were evaluated in both amplify and suppress modes: (1) *basic aliphatic heterocycle* (saturated or partially saturated ring containing a non-amidic, non-aromatic trivalent ring nitrogen, sulfonamide ring nitrogens are additionally excluded at the whole-molecule audit level, Supplementary Methods), (2) *carbonyl* (presence of a carbonyl motif), (3) *fluorination* (strict presence of at least one fluorine atom), (4) *nuisance substructure* (matches to RDKit *PAINS, BRENK, NIH*, or *ZINC* structural-alert catalogs), and (5) *low TPSA* (heavy-atom-normalized topological polar surface area TPSA*/*HA ≤ 2.0 Å^2^). Domain-specific benchmarks additionally used two-sided ionizable amine steering on CYP2D6/CYP2C9 and PEG motif suppression on the synthetic BBB shortcut benchmark.

### Substructure annotation via large language models (PRIMOL-LLM)

In PRIMOL-LLM, deterministic cheminformatics rules are replaced with offline, zero-shot substructure annotation by a large language model (Claude Opus 5.5), enabling prior-informed representation learning from factual natural-language assay descriptions (exact verbatim prompts, endpoint descriptions, and cache statistics in Supplementary Methods). All annotations were generated offline in isolated headless CLI mode with all external tools, MCP servers, slash commands, and web search/fetch strictly disabled (low reasoning effort; verified zero web-search or web-fetch requests across all calls) and cached prior to model training, so hyperparameter sweeps, multi-seed training, and test-time inference issue zero live LLM calls. We emphasize LLM calls are performed on the training data only (as is the case with the rules-based guidance).

For every training molecule yielding at least two valid candidate substructures (up to 10 fragments per molecule), the LLM was queried strictly *blind to the training label y*_*i*_ using the parent molecule SMILES, a single factual description of the target biological assay, and the ordered JSON list of candidate fragment SMILES. The model returned a strict JSON integer vector 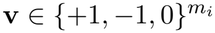 rating each candidate substructure as favorable (+1), unfavorable (−1), or neutral/unclear (0) for the target property. To enforce self-consistency, every molecule was queried across *K* = 3 independent passes; a fragment received a consensus rating *s*_*ij*_ ∈ {+1, −1} only under unanimous 3*/*3 agreement across all passes, whereas fragments receiving any 0 vote or conflicting signs across passes were assigned 0 and excluded from contrastive pairing. Because fragment ratings **s**_*i*_ are generated strictly blind to the training label *y*_*i*_ (preventing post-hoc rationalization of surrogate-assay false positives where *y*_*i*_ = 1 reflects only the surrogate screen), final contrastive labels **c**_*i*_ were assigned symmetrically by anchor class, mirroring PRIMOL-Rules: **c**_*i*_ = +**s**_*i*_ on active training anchors (*y*_*i*_ = 1) and **c**_*i*_ = −**s**_*i*_ on inactive training anchors (*y*_*i*_ = 0). Active anchors are thus pulled toward target-favorable substructures and repelled from target-unfavorable ones, whereas inactive anchors are pulled toward target-unfavorable substructures and repelled from target-favorable ones.

Training molecules possessing at least one final plausible (+1) and one final implausible (−1) fragment entered the multi-positive intra-molecular InfoNCE loss, using the identical D-MPNN encoder and 1-layer 512-dimensional batch-normalized contrastive projection head as PRIMOL-Rules. Because LLM annotations abstain on ambiguous fragments and integrate broad, multi-motif medicinal chemistry heuristics rather than sharp single-motif predicates, all PRIMOL-LLM runs and their matched dataset-wide marginal PRIMOL-Random controls swept an 8-configuration temperature grid (*α* ∈ {2, 20}, *τ* ∈ {0.3, 0.6, 0.9, 0.95}; matching the 8-configuration budget of Base D-MPNN and PRIMOL-Rules), selected strictly by 3-replicate validation-set AUROC prior to 20-seed evaluation.

### Joint supervised and substructure-guided contrastive objective

Let *f*_*θ*_ denote the molecular encoder mapping a graph or fingerprint input *G*_*i*_ to its hidden representation **h**_*i*_, let *g*_*ϕ*_ denote the supervised prediction output layer, and let *p*_*ψ*_ denote the contrastive projection head producing *l*_2_-normalized embeddings 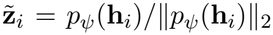. Given a mini-batch of *B* labeled molecules 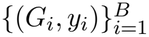, the supervised objective *ℒ*_sup_ is standard binary cross-entropy. For each anchor molecule *i* possessing both at least one plausible substructure (|*P*_*i*_| ≥ 1) and at least one implausible substructure (|*N*_*i*_| ≥ 1; coverage statistics in Supplementary Table S1), let 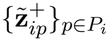 and 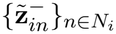 denote the *l*_2_-normalized embeddings of its plausible and implausible substructures encoded through the shared network. We minimize a multi-positive intra-molecular InfoNCE loss:

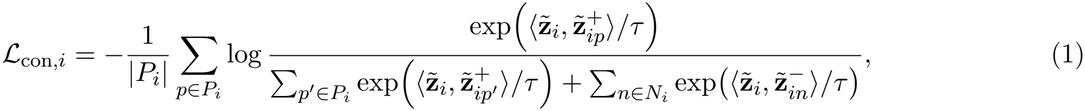

where *τ* > 0 is the scalar temperature hyperparameter, averaged over all paired anchors *P* in the mini-batch 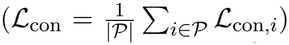. Restricting the InfoNCE denominator exclusively to fragments of the same parent molecule *G*_*i*_ ensures that contrastive gradients reflect intra-molecular functional-group distinctions rather than inter-molecular scaffold differences.

Training minimizes the composite objective *ℒ*_total_(*t*) = *ℒ*_sup_ + *α*(*t*) *ℒ*_con_ using a 25-epoch supervised warm-start (*α*(*t*) = 0 for *t <* 25) before stepping to the constant target contrastive weight *α* (*α*(*t*) = *α* for *t* ≥ 25).

### Multi-prior contrastive composition

To steer an encoder simultaneously toward *K* ≥ 2 chemical priors without requiring individual substructures to satisfy every rule simultaneously, each rule *k* ∈ {1,…, *K*} independently partitions the candidate substructures of anchor molecule *G*_*i*_ into rule-specific plausible 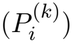 and implausible 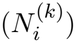 sets (*rule_backend* syntax *“rule_1+*…*+rule_K”*). Letting 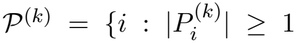 and 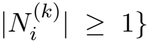 denote the mini-batch anchors possessing valid intra-molecular contrast pairs for rule *k*, the multi-prior contrastive objective averages the per-rule multi-positive InfoNCE losses across active rules:

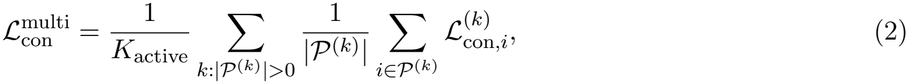

using the identical validation-selected hyperparameter grid, warm-start schedule, and 20-seed evaluation protocol as single-rule PRIMOL. Each constituent rule in a multi-prior BBB model was audited independently via single-group addition on held-out test molecules (Supplementary Figure S7).

### Molecular encoders

#### Directed Message Passing Neural Network (D-MPNN)

The D-MPNN encoder was cloned from Chemprop (version 2.1) [37] and modified to expose the final feedforward hidden layer to the InfoNCE loss. Molecules were converted into graph objects with Chemprop’s simple molecular graph featurizer and multi-hot atom features, and bond-centered message passing was then applied before graph-level mean aggregation. Matching the defaults, the message-passing hidden dimension was set to 300 and the message-passing depth to 3. The feedforward network is also implemented using the Chemprop defaults, except that the final feedforward hidden representation was passed through a 1-layer, 512-dimensional linear projection head *p*_*ψ*_ with batch normalization before *l*_2_ normalization. The InfoNCE loss across all experiments was calculated on this projection head.

#### Pretrained MiniMol foundation model

To evaluate architecture independence, we replaced the trainable D-MPNN encoder with the frozen pretrained MiniMol foundation model [56], which maps parent molecules and candidate substructures alike to fixed 512-dimensional fingerprints pretrained across ~ 3,300 molecular tasks. On top of these frozen embeddings, we trained a 3-layer perceptron head (hidden dimension 512 for contrastive runs and {256, 512} for Base MiniMol, with optional batch normalization and optional residual concatenation of the raw 512-dimensional MiniMol embedding prior to the linear output layer), feeding its final hidden representation into a 1-layer 512-dimensional linear contrastive projection head.

### Training and hyperparameter selection

All branches used validation-set AUROC selection over 3 sweep replicates followed by 20 independent test-evaluation seed replicates of the selected configuration (Adam optimizer, learning rate 10^−4^, up to 500 epochs, early-stopping patience 75 monitoring validation binary cross-entropy loss, mini-batch size 256 with class-balanced random sampling assigning weight 0.5 to positives and 0.5 to negatives). All D-MPNN PRIMOL-Rules runs (and matched PRIMOL-Random controls) used a 2-layer 300-dimensional FFN with batch normalization and swept *α* ∈ {2, 20} and *τ* ∈ {0.05, 0.2, 0.45, 0.75} (8 configurations), while matched Base D-MPNN and D-MPNN + Descriptor runs swept FFN hidden size ∈ {300, 500}, FFN depth ∈ {1, 2}, and batch normalization ∈ {on, off} (8 configurations each, matching sweep budget). PRIMOL-LLM runs (and matched PRIMOL-Random controls) swept the softer-temperature grid *α* ∈ {2, 20} and *τ* ∈ {0.3, 0.6, 0.9, 0.95}. MiniMol contrastive experiments swept *α* ∈ {10, 100} and *τ* ∈ {0.25, 0.5, 0.75} across batch normalization and residual concatenation (Supplementary Table S4).

### Rashomon multiplicity and Rashomon set collapse quantification

To characterize baseline predictive multiplicity on blood–brain barrier penetration (BBB; Supplementary Figure S2), five D-MPNN models differing only in random seed (0, …, 4) were trained on identical scaffold splits and hyperparameters for each benchmark. We curated a panel of CNS-relevant functional groups spanning lipophilic/fluorinated permeation enhancers, ionizable CNS basic aliphatic amines and saturated heterocycles, polarity-masked ethers, CNS bioisosteres, and capped amides/lactams, and high-TPSA polar hydrogen-bond donors, sulfonamides, carbamates/ureas, and anionic blockers, paired with 8 CNS attachment contexts (full SMILES templates and context definitions in Supplementary Methods). Grafting each group onto one reproducible C–H site per held-out BBB test molecule (*n* = 406) yielded 14,579 valid grafts (13,830 motif-introducing edits where the host initially lacked the motif); latent geometry was evaluated via cosine *k* = 10 nearest-neighbor Jaccard overlap, and 284 CNS group–context contrasts ( ≥ 45 molecules inside and outside each context) were tested via 4,000-iteration paired bootstrap resampling with Benjamini–Hochberg FDR control (*q <* 0.05).

To quantify Rashomon set collapse on BBB across *n* = 20 independent seed replicates per branch (Supplementary Figures S4), we evaluated Base D-MPNN, PRIMOL-Random, and PRIMOL (*Amplify Low TPSA*) across all 13,830 motif-introducing single-group additions spanning the 36-group CNS medicinal chemistry panel on the 406 held-out BBB test molecules. For each functional group *g* ∈ {1, …, 36} and seed replicate *r* ∈ {1,…, 20}, we computed the mean change in predicted permeability 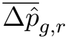 across all motif-introducing edits for group *g*, and counted the number of seeds with a positive mean shift, 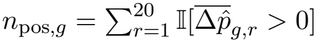. A functional group was defined as achieving unanimous 20*/*20-seed directional consensus iff all 20 seeds shifted predictions in the same direction (*n*_pos,*g*_ ∈ {0, 20}). Uncertainty on the proportion of unanimous groups per branch (*n* = 36) was quantified using 95% Wilson score confidence intervals, and paired differences in group-level unanimity between PRIMOL and Base D-MPNN or PRIMOL-Random across the 36 matched functional groups were assessed using exact two-sided McNemar’s tests.

### Strict Low-Tanimoto (*T* ≤ 0.40) out-of-distribution split construction

Whereas controlled rule-steering audits used published Therapeutics Data Commons (TDC) scaffold splits [39], all out-of-distribution (OOD) benchmarks enforced that every held-out test molecule satisfied maximum Morgan fingerprint (radius 2, 2,048 bits) Tanimoto similarity 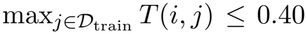 to the training set. On diverse libraries (ADMET PRIMOL-LLM, EGFR → A-431, and ReFRAME *M. tuberculosis*), we built single-linkage connected components at *T >* 0.40, pinned large components (*>* 80 molecules) to the training/validation pool, and randomly assigned smaller components ( ≤ 80 molecules) wholesale to the test set up to a 30% cap, guaranteeing zero *T >* 0.40 edges to training or validation, before splitting the remaining pool via Taylor–Butina clustering (*T ≥* 0.40) [55]. Each ADMET OOD split was paired with a matched-size stratified random split. Where library topology precluded single-linkage splitting, specifically, dense combinatorial percolation on AmpC (98.9% of 265,543 compounds in a single *T >* 0.40 giant component, leaving only 4 confirmed dual-actives in components ≤ 80) and small fragmented drug panels on CYP2D6/CYP2C9, we used non-chaining Taylor–Butina clustering (*T ≥* 0.40) enforcing 100% test-to-train *T* ≤ 0.40, holding out lowest-similarity clusters on CYP2D6/CYP2C9 and balancing the 43 confirmed AmpC dual-actives across two-hop-separated scaffold super-groups (22 train, 21 test, 0 validation) with intermediate bridging clusters buffered in validation. On imbalanced screens, primary-screen inactives were downsampled in training and validation only (25% on ReFRAME; 10% on AmpC), retaining all test compounds un-downsampled (Supplementary Methods; Supplementary Table S2).

### Synthetic PEG shortcut injection and single-unit PEG sensitivity audit

To construct a known shortcut with domain shift on BBB, a synthetic dataset was constructed by adding PEG to 50 training molecules and setting labels to *y* = 1, and adding PEG to 50 impermeable (*y* = 0) test molecules (PEG SMARTS `[OX2][CH2][CH2][OX2][CH2][CH2][OX2]`). Models were trained under Base D-MPNN, direct PEG suppression (*Suppress PEG Motif*), or an indirect biophysical prior (*Amplify Low TPSA*). Shortcut reliance was evaluated both by test-set AUROC on the label-shifted test split and by a counterfactual PEG addition audit across 333 non-PEG held-out molecules (*n* = 20 seeds), recording 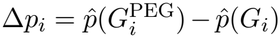 across rule configurations (Supplementary Figure S10d, Supplementary Note 3)

### Negative control: random fragment assignment (PRIMOL-Random)

PRIMOL-Random uses the identical encoder, projection head, hyperparameter sweep space, and warm-start schedule as PRIMOL, but on each random seed pools the post-inversion, anchor-conditioned candidate substructure labels (*c*_*ij*_ ∈ {+1, −1, 0}) across all fragmented training molecules ( ≥ 2 candidate substructures) and randomly reassigns them dataset-wide across all candidate substructures, preserving the exact dataset-wide marginal (+1, −1, 0) label frequencies while eliminating both anchor-selection leakage and within-molecule rationale alignment (for multi-rule runs, labels are shuffled dataset-wide independently within each rule’s fragment pool). This control ensures that the gains are not solely due to contrastive regularization itself.

### Baseline control: explicit rule-descriptor concatenation (D-MPNN + Descriptor)

One scalar whole-molecule RDKit descriptor matching the PRIMOL prior (ionizable amine count on CYP2D6/CYP2C9; whole-molecule TPSA on AmpC) was concatenated as a 1-dimensional auxiliary feature to the 300-dimensional pooled D-MPNN graph embedding immediately prior to the supervised FFN head.

### Fragmenter-independent rule-following audit via single-group addition

To measure prior adherence without using the same fragmenter as training, we curated a 67-group monovalent chemical panel 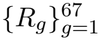 spanning neutral/scaffolding probes (16), carbonyls (12), fluorinated/halogenated groups (10; whole-molecule fluorine predicate *[F]* for the strict fluorination rule), basic aliphatic heterocycles (9), PAINS/Brenk nuisance groups (8), and polarity/TPSA probes (12, Supplementary Methods for SMILES templates). Each group *R*_*g*_ was grafted onto one reproducible C–H site per held-out test molecule *G*_*i*_ selected by a deterministic hash, and whole-molecule rule predictions were evaluated before and after grafting (93,612 unique feature-changing edits where the whole-molecule predicate *F* (*G*_*i*_ ⊕ *R*_*g*_) ≠ *F* (*G*_*i*_); 187,224 directional evaluations across amplify and suppress modes; CYP2D6/CYP2C9 audits used a 12-group ionizable-amine panel). For prescribed direction *d* ∈ {+1, −1} and transition sign *s*_*ig*_ ∈ {+1, −1}, the rule-following rate was the fraction of feature-changing edits satisfying 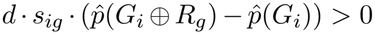, averaged across *n* = 20 seeds.

### Chemical specificity and substructure transfer audit

To evaluate whether the model learned generalizable features or only memorized specific substructures we tested whether adding distinct but related structures to PRIMOL trained models would retain the same change in rule following rate. Using models trained with the basic-aliphatic heterocycle ruleset, we found 10 medicinal-chemistry basic aliphatic heterocycles with zero substructure occurrences in any training or validation split (see Supplementary Methods for the full list). Across fluorination configurations, training substructure annotations checked strictly for fluorine atoms (atomic number = 9), excluding all chlorinated (Cl), brominated (Br), and iodinated (I) substructures from the positive contrastive predicate during training (though compounds containing heavier halogens remained present in supervised training and as feature-negative fragments). Rule following was measured as above by grafting these groups onto molecules.

## Data availability

Public ADMET datasets are available from the Therapeutics Data Commons (https://tdcommons.ai). All custom-generated datasets are available at the GitHub link provided below, with the exception of the ReFRAME data, which are available at https://reframedb.org due to its Data Access Terms.

## Code availability

Code, public data splits, precomputed offline LLM caches, and figure scripts are available at https://github.com/azhou5/primol.

## Acknowledgments

We thank members of the Farhat lab at Harvard Medical School for valuable discussions. A.Z. is supported by award numbers T32GM007753 and T32GM144273 from the National Institute of General Medical Sciences. The content is solely the responsibility of the authors and does not necessarily represent the official views of the National Institute of General Medical Sciences or the National Institutes of Health. In addition, this work was supported, in whole or in part, by the Dunleavy Foundation. L.R.S. is supported by award number T15LM007092 from the National Library of Medicine of the National Institutes of Health through a training grant to the Biomedical Informatics and Data Science Research Training Program.

## Author contributions

A.Z.Z., Y.E., and M.R.F. conceived the study. A.Z.Z. developed the framework and performed the experiments with guidance from Y.E. and M.R.F. A.Z.Z. wrote the manuscript, with input from all authors. All authors reviewed and approved the final manuscript.

## Competing interests

The authors declare no competing interests.

## Notes

### Competing Interest Statement

The authors have declared no competing interest.

