## supplementary_information for "Prior-informed molecular representation learning (PRIMOL) for generalizable drug discovery"

### Supplementary Notes

#### Supplementary Note 1: Chemical Specificity and Zero-Shot Generalization to Unseen Substructures

We asked whether the molecular encoder acquires a generalizable chemical concept or merely memorizes training substructures (or reacts indiscriminately to any grafted functional group). To separate representation-level concept learning from substructure memorization, we evaluated trained D-MPNN models on three orthogonal tests: (1) strictly held-out basic aliphatic heterocycle scaffolds paired with structural near-misses, (2) zero-shot halogen bioisosteric transfer from fluorine-only training supervision to heavier halogens, and (3) propagation of fragment-level polarity rules into whole-molecule lipophilicity alignment.

Across all 8 *basic aliphatic heterocycle* configurations (AMES, BBB, HIA, and PAMPA $\times$ amplify/suppress; $n = 20$ seeds), we audited 10 medicinal-chemistry monocyclic, spirocyclic, bridged bicyclic, and fused bicyclic basic aliphatic heterocycles (1,3-diazepane, 2-oxa-6-azaspiro[3.3]heptane, 2,6-diazaspiro[3.3]heptane, 2-thia-6-azaspiro[3.3]heptane, 6-azaspiro[2.5]octane, 2,5-diazabicyclo[2.2.1]heptane, 2-oxa-5-azabicyclo[2.2.1]heptane, 3,8-diazabicyclo[3.2.1]octane, 8-oxa-3-azabicyclo[3.2.1]octane, and octahydropyrrolo[3,4-*c*]pyrrole, SMILES in Supplementary Methods) with strictly zero substructure occurrences across all training and validation molecules. When grafted onto held-out test molecules initially lacking the motif, PRIMOL (trained with Amplify/Suppress Basic Aliphatic Heterocycles) generalized zero-shot to these unseen scaffolds with a mean rule-following rate of 0.893, much higher than Base D-MPNN (0.519, $p = 3.2 \times 10^{-3}$) and PRIMOL-Random (0.498, $p = 3.4 \times 10^{-4}$; two-sided paired $t$-tests across $n = 8$ configurations; Supplementary Figure S5a). Crucially, PRIMOL displayed graded chemical specificity against aromatic $N$-heterocycles, which had rule-following rates near that of Base D-MPNN (0.528; pyridine 0.504, pyrimidine 0.508). These contrasts confirm that representations generalize across basic aliphatic heterocycles, but distinguish electronic and hybridization states (basic $sp^3$ ring nitrogens vs. non-basic aromatic $sp^2$ nitrogens) rather than responding generically to ring topology or heteroatom insertion.

In a complementary atomic-level generalization audit, models trained across all 8 *fluorination* configurations under a strict fluorine-only prior generalized zero-shot in the prescribed direction beyond trained fluorinated motifs to unseen chlorination (chloro, chlorophenyl, dichlorophenyl: 0.582 across all four datasets vs. 0.494 Base [$p = 3.1 \times 10^{-12}$] and 0.489 PRIMOL-Random [$p = 3.1 \times 10^{-13}$]; rising to 0.627 across AMES, BBB, and PAMPA) and unseen bromination/iodination (bromo, bromophenyl, iodo, iodophenyl: 0.589 across all four datasets vs. 0.506 Base [$p = 1.6 \times 10^{-14}$] and 0.494 PRIMOL-Random [$p = 7.6 \times 10^{-18}$]; rising to 0.622 across AMES, BBB, and PAMPA), while leaving neutral methyl and phenyl additions at chance (0.513 vs. 0.505 Base, $p = 0.25$; two-sided paired $t$-tests across $n = 160$ configuration–seed pairs; Supplementary Figure S5b). (On HIA, all fluorinated training compounds carried $Y = 1$, thus making it impossible to form $Y = 0$ contrast pairs and attenuating four-dataset means.)

Finally, even though PRIMOL applies contrastive supervision exclusively at the substructure level, steering propagated into whole-molecule physicochemical alignment: on BBB, training under *Amplify Low TPSA* increased the squared Pearson correlation ($R^2$) between held-out test predicted permeability probabilities and whole-molecule RDKit Wildman–Crippen cLogP from $0.158 \pm 0.016$ (Base D-MPNN) to $0.236 \pm 0.019$ ($\Delta R^2 = +0.078$, $p = 1.59 \times 10^{-12}$, two-sided paired $t$-test across $n = 20$ seeds, 20/20 seeds increased; Supplementary Figure S6). Together, these three tests confirm that PRIMOL reshapes generalizable chemical representations rather than memorizing training substructures.

#### Supplementary Note 2: Architecture Generalization on a Frozen Molecular Foundation Model (MiniMol)

Because PRIMOL's multi-positive intra-molecular InfoNCE objective operates strictly on latent molecular embeddings via a lightweight projection head, the framework is agnostic to the underlying encoder architecture. To test whether prior steering transfers beyond end-to-end trainable message-passing neural networks (D-MPNN), we evaluated PRIMOL on top of the frozen pretrained MiniMol foundation model [56] (Methods). MiniMol maps both parent molecules and candidate substructures to fixed 512-dimensional molecular embeddings pretrained across $\sim$ 3,300 biological and physicochemical tasks.

Across the identical 40-configuration ADMET benchmark (AMES, BBB, HIA, and PAMPA $\times$ 5 rule families $\times$ amplify/suppress; $n = 20$ seeds per configuration), PRIMOL-MiniMol raised mean single-group addition rule-following from 0.500 for Base MiniMol (median 0.500) and 0.508 for PRIMOL-Random (median 0.516) to 0.621 (median 0.636, two-sided paired $t_{39} = 7.04$, $p = 1.9 \times 10^{-8}$ vs. Base; $t_{39} = 5.82$, $p = 9.2 \times 10^{-7}$ vs. PRIMOL-Random; Supplementary Figure S8a). PRIMOL-MiniMol exceeded Base MiniMol in 36 of 40 configurations (34 of 40 individually significant at $p < 0.05$) and exceeded PRIMOL-Random in 33 of 40 configurations. Steering succeeded consistently across all four datasets (mean rule-following 0.579 on AMES, 0.620 on BBB, 0.682 on HIA, and 0.603 on PAMPA) and across all five rule families, with the largest shifts on discrete functional-group priors (*fluorination*: 0.704 vs. 0.500, *carbonyl*: 0.671 vs. 0.500, *basic aliphatic heterocycle*: 0.625 vs. 0.500, and smaller gains on broader alert or physicochemical priors (*nuisance substructure*: 0.565 vs. 0.501, *low TPSA*: 0.539 vs. 0.500. As on D-MPNN, identical motifs could be steered bidirectionally on the same endpoint: on HIA, *carbonyl* adherence increased from 0.480 to 0.694 (*Amplify*) and from 0.520 to 0.928 (*Suppress*), and *basic aliphatic heterocycle* adherence increased from 0.559 to 0.702 (*Amplify*) and from 0.441 to 0.755 (*Suppress*). On PAMPA, *fluorination* rose from 0.348 to 0.644 (*Amplify*) and from 0.652 to 0.795 (*Suppress*) On BBB, *fluorination* rose from 0.571 to 0.645 (*Amplify*) and from 0.429 to 0.833 (*Suppress*).

Steering preserved MiniMol's strong pretrained predictive accuracy across all 40 configurations (mean held-out test AUROC 0.895 vs. 0.902 Base MiniMol (median $\Delta_{\text{AUROC}} = -0.006$, IQR $-0.015$ to $+0.001$), with 34 of 40 configurations within $\pm 0.02$, 39 of 40 within $\pm 0.03$, and all 40 of 40 within $\pm 0.04$ (full range $-0.039$ on AMES *Amplify Fluorination* to $+0.010$ on BBB *Suppress Nuisance Substructure*, $0.898 \rightarrow 0.908$; Supplementary Figure S8b and Supplementary Table S4).

#### Supplementary Note 3: Direct and Indirect Shortcut Suppression on a Synthetic Blood–Brain Barrier Benchmark

To dissect how PRIMOL suppresses spurious structural correlations under controlled conditions, we constructed a synthetic shortcut benchmark on blood–brain barrier (BBB) penetration by creating a dataset where a polar polyethylene glycol (PEG) motif was added to 50 training and 50 test molecules. All 50 PEGylated training molecules were labeled permeable (y = 1), whereas all 50 PEGylated test molecules were impermeable (y = 0) (Supplementary Figure S10a, Methods). Because polar PEG chains impede passive BBB permeation [57], the injected training association directly opposes underlying biophysics, so any model latching onto the PEG shortcut incurs an accuracy penalty at test time.

Unconstrained Base D-MPNN models readily exploited this spurious correlation: synthetically appending the PEG motif to held-out non-PEG molecules increased predicted BBB permeability by $\Delta p = +0.129 \pm 0.163$ (Supplementary Figure S10d). Training matched models with PRIMOL to explicitly treat PEG-bearing substructures as implausible (*Suppress PEG Motif*) reversed this shortcut sensitivity to the biophysically expected direction ($\Delta p = -0.086 \pm 0.136$, median $-0.102$; Supplementary Figure S10d) and raised held-out test AUROC from $0.811 \pm 0.009$ to $0.884 \pm 0.010$ across 20 random seeds ($p = 6.8 \times 10^{-18}$ vs. Base; PRIMOL-Random $0.828 \pm 0.027$, $p = 1.1 \times 10^{-8}$; Supplementary Figure S10b).

Because real-world confounding motifs are frequently unknown *a priori*, we also repeated the experiment using only a general biophysical prior (*Amplify Low TPSA*) that never referenced PEG. Imposing this indirect prior still attenuated the spurious PEG-driven increase in predicted BBB permeability by 35% (mean $\Delta p = +0.085 \pm 0.130$ vs. $+0.129 \pm 0.177$ for its matched baseline; Supplementary Figure S10d) and improved held-out test AUROC from $0.806 \pm 0.012$ to $0.840 \pm 0.013$ ($p = 4.3 \times 10^{-11}$; Supplementary Figure S10c). These controlled experiments demonstrate that steering molecular representations toward valid domain biophysics suppresses both explicitly targeted and unspecified structural shortcuts.

#### Supplementary Note 4: Molecule-Level Attribution Examples on AmpC $\beta$-Lactamase

To examine how the dataset-wide shift in Layer Expected Gradients (Figure 4c; Supplementary Methods) translates into individual compound decisions, we decomposed atom-level attributions across disjoint functional subgroups on the organic scaffold of three representative held-out test molecules (Supplementary Figure S12):

- **Colloidal-aggregator false positive—1,2,3,4-tetrachloro-5-[(4-methylphenyl)methylidene]cyclopenta-1,3-diene (CID 230812; Supplementary Figure S12a).** Base D-MPNN falsely classified this hydrophobic tetrachlorofulvene (cLogP = 5.8, TPSA = 0 $\text{Å}^2$) as active ($\hat{p} = 0.999 \pm 0.001$), driven by strong positive attribution across its aliphatic/alkenyl hydrocarbon carbons ($+8.70 \pm 2.23$), four chlorines ($+5.95 \pm 1.76$), and aromatic carbon core ($+0.69 \pm 0.62$). PRIMOL reversed attribution strongly negative on both the aliphatic hydrocarbon carbons ($-8.48 \pm 2.26$, $p = 7.3 \times 10^{-16}$) and aromatic carbon core ($-4.07 \pm 1.85$, $p = 4.4 \times 10^{-10}$) and reduced halogen attribution ($+3.44 \pm 4.87$, $p = 0.046$), rejecting the aggregator ($\hat{p} = 0.016 \pm 0.064$, $p = 3.0 \times 10^{-24}$).

- **Confirmed detergent-insensitive monobactam inhibitor—aztreonam stereoisomer (CID 54117; Supplementary Figure S12b).** Base D-MPNN missed this confirmed inhibitor ($AC_{50} = 4.0\ \mu M$ in AID 485294; $\hat{p} = 0.000 \pm 0.000$, mean logit $-18.5$) by heavily penalizing its sulfamate ($-4.75 \pm 1.73$), carboxylate ($-3.99 \pm 1.55$), $\beta$-lactam ring ($-1.62 \pm 1.69$), and aminothiazole ($-1.66 \pm 0.77$). PRIMOL flipped all four polar warheads positive: sulfamate ($+3.12 \pm 1.17$, $p = 5.2 \times 10^{-13}$), carboxylate ($+1.67 \pm 0.90$, $p = 4.0 \times 10^{-11}$), $\beta$-lactam ring ($+5.37 \pm 1.00$, $p = 7.0 \times 10^{-14}$), and aminothiazole ($+0.94 \pm 0.47$, $p = 2.7 \times 10^{-11}$)—and amplified the amide/oxime linker ($+0.54 \pm 2.00 \rightarrow +4.90 \pm 1.50$, $p = 4.5 \times 10^{-7}$), recovering active predictions ($\hat{p} = 1.000 \pm 0.000$, mean logit $+13.0$).

- **Confirmed detergent-insensitive boronic acid inhibitor (CID 44543597; Supplementary Figure S12c).** Base D-MPNN missed this potent transition-state-analog inhibitor ($AC_{50} = 1.1\ \mu M$ in AID 485294; $\hat{p} = 0.000 \pm 0.000$) because it heavily penalized the boronic acid warhead ($-6.79 \pm 2.41$) and anisole methoxy ($-2.28 \pm 0.81$) while rewarding the thienopyrrole core ($+1.26 \pm 1.48$) and benzyl aromatic carbons ($+1.93 \pm 1.12$). PRIMOL flipped the unseen boronic acid strongly positive ($+3.42 \pm 2.56$, $p = 1.2 \times 10^{-11}$), strengthened the polar pyridazinone ring ($+0.47 \pm 0.80 \rightarrow +3.19 \pm 1.21$, $p = 7.3 \times 10^{-8}$), neutralized the methoxy ($-0.01 \pm 0.73$, $p = 4.8 \times 10^{-9}$), and reversed the thienopyrrole ($-1.71 \pm 1.62$, $p = 7.1 \times 10^{-6}$) and benzyl carbons ($-0.57 \pm 1.00$, $p = 1.6 \times 10^{-6}$) negative, recovering active predictions ($\hat{p} = 0.641 \pm 0.354$, $p = 1.4 \times 10^{-7}$ vs. Base).

### Supplementary Methods

#### Whole-molecule lipophilicity audit

To quantify global property alignment on BBB (Supplementary Figure S6), we computed for each of the $n = 20$ seed replicates the squared Pearson correlation ($R^2$) between test-set predicted probabilities $\hat{p}(G_i)$ and whole-molecule RDKit Wildman–Crippen cLogP, comparing Base D-MPNN against PRIMOL (*Amplify Low TPSA*) via a two-sided paired $t$-test.

#### Construction of ADMET single-linkage Low-OOD versus matched-size in-distribution benchmarks

To evaluate PRIMOL-LLM across strictly out-of-distribution (Low-OOD) versus matched-size in-distribution (High-Random) regimes on general medicinal chemistry endpoints without introducing a separate split family, we applied the unified single-linkage $T > 0.40$ connected-component protocol (Strict Low-Tanimoto ($T \leq 0.40$) out-of-distribution split construction) to RDKit-canonicalized, deduplicated versions of four TDC ADMET datasets: AMES ($n = 7{,}255$, 54.5% active), BBB ($n = 1{,}975$, 76.2% active), HIA ($n = 578$, 86.5% active), and PAMPA ($n = 2{,}034$, 85.5% active).

For each dataset, we computed single-linkage connected components on Morgan circular fingerprints (radius 2, 2,048 bits) at $T > 0.40$, pinned all components exceeding 80 molecules to the training/validation pool (*tv_pool*), and randomly shuffled components of size $\leq 80$ (seed 2026) into the held-out test set up to a 30% library cap, returning remaining components to *tv_pool*. Within each *tv_pool*, molecules were clustered by Taylor–Butina clustering ($T \geq 0.40$) and partitioned label-blindly at the whole-cluster level into training and validation sets: on AMES, BBB, and PAMPA, whole core clusters were randomly sampled (seed 42) to a fixed budget of $\sim 500$ training and $\sim 300$ validation molecules (keeping training sample size controlled across endpoints of differing total size), whereas on the smaller HIA dataset (*tv_pool* = 405), 100% of *tv_pool* was partitioned 70/30 across training and validation by cluster index stride (`idx_c % 10` $< 7$). Each Low-OOD split was paired with a matched-size High-Random in-distribution split generated by label-stratified random sampling (seed 42) with identical $(n_{\text{train}}, n_{\text{val}}, n_{\text{test}})$. See Supplementary Table S2.

#### Assembly of the ReFRAME cross-assay axenic-to-intramacrophage *M. tuberculosis* benchmark

To evaluate cross-assay OOD transfer from routine axenic broth screening to intracellular macrophage infection, we assembled 11,771 sanitized small molecules from the Calibr ReFRAME clinical drug-repurposing library [52] possessing paired binary activity readouts in both axenic *M. tuberculosis* broth inhibition (ReFRAME assay A00095; 184 actives) and intracellular *M. tuberculosis* survival inside infected macrophages (ReFRAME assay A00191; 120 actives, of which only 43 overlapped with A00095 actives while 141 A00095 hits [76.6%] were inactive inside macrophages).

Following the identical label-blind single-linkage $T > 0.40$ connected-component protocol used on EGFR $\rightarrow$ A-431, all 11,771 compounds were partitioned into 3,698 single-linkage components on Morgan fingerprints (radius 2, 2,048 bits, $T > 0.40$). The 2 components exceeding 80 molecules (sizes 5,700 and 137, totaling 49.6% of the library) were assigned to *tv_pool*, and the remaining 3,696 components ($\leq 80$ molecules) were shuffled (seed 2026) into the held-out test set up to the 30% cap ($n_{\text{test}} = 3{,}531$, 30.0%), with remaining components returned to *tv_pool* ($n = 8{,}240$). Partitioning *tv_pool* 70/30 via Taylor–Butina clustering ($T \geq 0.40$,`idx_c % 10` $< 7$ yielded 5,808 full training compounds (103 A00095 actives), 2,432 full validation compounds (34 A00095 actives), and 3,531 held-out test compounds (100.0% with maximum Tanimoto $\leq 0.40$ to the entire full training/validation pool; test-to-train/val MMTS $= 0.314$, median 0.317, max $= 0.400$; test-to-full-train MMTS $= 0.303$, max $= 0.400$).

Binary supervision labels were assigned strictly by axenic broth activity (A00095) on training and validation splits and strictly by intramacrophage activity (A00191) on the held-out test split. Strictly blind to A00191 labels, A00095-inactive compounds ($y_{\text{A00095}} = 0$) in the training and validation splits were downsampled to 25% (seed 42) while retaining 100% of A00095 actives and 100% of all 3,531 held-out test molecules un-downsampled: 1,529 training compounds, 634 validation compounds, and 3,531 full held-out OOD test compounds (MMTS $= 0.273$).

#### Assembly of the AmpC $\beta$-lactamase primary-to-confirmatory screening benchmark

To evaluate whether PRIMOL suppresses colloidal-aggregation false positives across structurally novel scaffolds in biochemical high-throughput screening, we constructed a matched cross-assay Low-Tanimoto OOD benchmark from two paired PubChem BioAssay MLSMR quantitative high-throughput screens of AmpC $\beta$-lactamase following the detergent counter-screening protocol of Feng *et al.* [43, 54]: AID 485341 (the primary inhibition screen performed without detergent, 0.0001% Triton X-100, where apparent hits are heavily enriched for colloidal aggregators) and AID 485294 (the matched counter-screen performed with 0.01% Triton X-100 detergent to disrupt aggregates and retain specific inhibitors). Retaining desalted organic compounds with valid RDKit-canonicalized SMILES and definitive binary activity outcomes (“Active” or “Inactive”) in *both* assays yielded 265,543 unique matched molecules (1,257 active in AID 485341, 127 active in AID 485294, 43 confirmed dual-actives active in both assays, 1,214 detergent-sensitive aggregators active in AID 485341 only, and 84 detergent-only actives).

At $T > 0.40$ on Morgan circular fingerprints (radius 2, 2,048 bits), single-linkage connected components percolated across 262,714 of 265,543 compounds (98.9%), leaving only 2,829 molecules (1.1%) and 4 confirmed dual-actives in components of size $\leq 80$ and rendering single-linkage splitting untenable. Instead, all 265,543 compounds were partitioned into 20,098 non-chaining Taylor–Butina clusters ($T \geq 0.40$). To ensure adequate statistical power across structurally distinct inhibitor series, the 43 confirmed dual-actives were grouped into 18 two-hop-separated scaffold super-groups (zero shared $T > 0.40$ neighbors) and greedily balanced into 22 training and 21 held-out test dual-actives (0 validation). Background clusters were then seeded (55% multi-member, 25% singletons, 5:2 train:validation) and lowest-similarity clusters satisfying nearest-train Tanimoto $\leq 0.40$ were assigned to the held-out Low-Tanimoto OOD test set (4,961 full compounds; full-train MMTS $= 0.353$, median 0.365, max $= 0.398$, while remaining clusters were assigned to training (if nearest-test Tanimoto $\leq 0.40$) or validation so that zero test molecules shared $> 0.40$ Tanimoto similarity with any training molecule.

Binary labels were defined strictly by no-detergent primary-screen activity (AID 485341) on training and validation splits and strictly by dual with- and without-detergent activity (AID $485341^+ \wedge$ AID $485294^+$) on the held-out test split. Primary-screen inactives (AID $485341^-$) were uniformly downsampled to 10% within training and validation splits only, yielding 9,030 training compounds (465 primary actives: 22 dual-actives and 443 detergent-sensitive aggregators; 8,565 primary inactives) and 18,114 validation compounds (741 primary actives: 0 dual-actives and 741 aggregators; 17,373 primary inactives). All 4,961 held-out test compounds were evaluated un-downsampled at natural screening prevalence (21 confirmed dual-actives [0.42%], 30 detergent-sensitive colloidal aggregators [0.61%], 7 detergent-only actives, and 4,903 double-inactives; test-to-train MMTS = 0.310, median 0.314, max = 0.398, $100.0\% \leq 0.40$).

#### Assembly of the CYP2D6 and CYP2C9 opposite-charge substrate selectivity benchmarks

Curated binary cytochrome P450 substrate classifications for human CYP2D6 (whose anionic active-site carboxylates Asp301 and Glu216 electrostatically favor basic, protonatable aliphatic amines [41, 58]) and human CYP2C9 (whose cationic active-site Arg108 favors neutral or weakly acidic scaffolds and disfavors positively charged basic amines [59, 60]) were obtained from Carbon-Mangels and Hutter [40]. RDKit SMILES canonicalization, valence sanitization, and canonical deduplication yielded $n = 664$ unique compounds for CYP2D6 (191 substrates [28.8%], 473 non-substrates) and $n = 666$ unique compounds for CYP2C9 (141 substrates [21.2%], 525 non-substrates). Because both panels are small and structurally fragmented in the $T > 0.40$ similarity graph (371 single-linkage components for CYP2D6 and 373 for CYP2C9; zero components $> 80$ and largest component only 33–34 molecules, $< 5\%$ of each dataset), single-seed random component sampling induces substantial split-seed variance and small validation positive counts. Following our Low-Tanimoto Taylor–Butina protocol, molecules in each dataset were partitioned into disjoint Taylor–Butina clusters on Morgan circular fingerprints (radius 2, 2,048 bits, similarity threshold $\geq 0.40$), yielding 398 clusters for CYP2D6 and 400 clusters for CYP2C9. Whole Butina clusters ($\leq 12$ members) minimizing maximum pairwise Morgan Tanimoto similarity to all remaining clusters (subject to nearest-remaining Tanimoto $\leq 0.40$) were iteratively held out until 40% of each dataset (266 compounds across 210 clusters) formed the strict OOD test set. Because every held-out cluster satisfied $\max T \leq 0.40$ to all remaining clusters, the resulting test set strictly preserves the identical zero-edge $T > 0.40$ single-linkage separation from the entire training/validation pool (maximum test to train/validation Tanimoto 0.311). The remaining 60% core clusters were partitioned 7:5 across training ($\sim 35\%$) and validation ($\sim 25\%$) stratified by cluster positivity to maintain stable validation positive counts. See Supplementary Table S2 for split sizes.

#### Layer Expected Gradients attribution and subgroup decomposition on AmpC

To interpret the chemical features driving predictions across trained AmpC models without relying on training-time fragmentation or out-of-distribution all-zero graph baselines, we computed Layer Expected Gradients [32, 44] across all $n = 20$ test-evaluation seed checkpoints of Base D-MPNN, dataset-wide marginal PRIMOL-Random, and PRIMOL (*Suppress Low TPSA per Heavy Atom*). For each held-out test molecule graph $G = (V, E)$, let $\mathbf{H} = (\mathbf{h}_1, \ldots, \mathbf{h}_{|V|}) \in \mathbb{R}^{|V| \times d}$ denote the 3-hop bond message-passing atom embeddings entering graph-level mean aggregation $\mathbf{h}_G = |V|^{-1} \sum_{v \in V} \mathbf{h}_v$, and let $z(G) = f(\mathbf{h}_G)$ denote the scalar logit produced by the binary classification feedforward head. To ground attributions against an in-distribution reference rather than an arbitrary off-manifold null graph, we drew a deterministic, label-stratified background set $\mathcal{B} = \{G'_1, \ldots, G'_K\}$ of $K = 128$ real training-set molecules (7 primary-screen actives and 121 inactives, matching the 5.15% training prevalence) with pooled embeddings $\mathbf{h}_{G'_k}$. Interpolating linearly from the uniform reference embedding tensor $[\mathbf{h}_{G'_k}, \ldots, \mathbf{h}_{G'_k}]$ to $\mathbf{H}$ across $M = 32$ midpoint Riemann steps $\alpha_m = (m - \frac{1}{2})/M$ ($m = 1, \ldots, M$) yields the exact per-atom Expected Gradient

$$\mathrm{EG}(v) = \frac{1}{|V(G)|\, K\, M} \sum_{k=1}^{K} \sum_{m=1}^{M} (\mathbf{h}_v - \mathbf{h}_{G'_k})^\top \nabla_{\mathbf{h}} f\Big(\mathbf{h}_{G'_k} + \alpha_m (\mathbf{h}_G - \mathbf{h}_{G'_k})\Big),$$

which satisfies axiomatic completeness relative to the expected training-set logit, $\sum_{v \in V(G)} \mathrm{EG}(v) = z(G) - \mathbb{E}_{G' \in \mathcal{B}}[z(G')]$ (verified empirically across all $60 \times 4{,}961 = 297{,}660$ model–molecule evaluations with median absolute error $3.97 \times 10^{-3}$ logit units).

To quantify reliance on non-specific lipophilicity versus polar pharmacophores across all 4,961 held-out test molecules (111,943 organic heavy atoms), we computed for each of the 20 seed replicates the Spearman rank correlation ($\rho$) between whole-molecule predicted activity $\hat{p}^{(r)}(G)$ and RDKit Wildman–Crippen cLogP [61], as well as between per-atom attributions $\mathrm{EG}^{(r)}(v)$ and atomic topological polar surface area contributions $\mathrm{TPSA}_v$ (Supplementary Figure S11). Organic heavy atoms were partitioned hierarchically via SMARTS matching into eight polar active-site pharmacophores—boronic acid (`[BX3]([OX2H1])[OX2H1]`), carboxylate (`[CX3](=[OX1])[OX1H0-,OX2H1]`), sulfonate (`[SX4](=[OX1])(=[OX1])[OX1H0-,OX2H1]`), sulfone/sulfonamide (`[SX4](=[OX1])(=[OX1])[#6,#7]`), primary/basic aliphatic amine (`[NX3;H2,H1;!$(NC=O);!$(NS=O);!$([n])]`), phenol/hydroxyl (`[OX2H1]`), xanthate/thiocarbonyl (`[#6](=[SX1])[#8,#16,#7]`), and amide/carbonyl (`[CX3](=[OX1])[#6,#7,#8]`)—versus non-specific lipophilic motifs (halogens `[F,Cl,Br,I]`, remaining nonpolar aromatic carbons, and remaining aliphatic hydrocarbon carbons).

#### Cheminformatics rule and SMARTS definitions

Deterministic substructure classifiers used across PRIMOL-Rules are defined below for positive-class anchors ($y_i = 1$) in **amplify** mode; labels invert on negative-class anchors ($y_i = 0$) and invert globally in **suppress** (reverse) mode:

- **Basic aliphatic heterocycle**: At the training substructure level, matches a saturated or partially saturated trivalent ring nitrogen that is non-amidic and non-aromatic (SMARTS `[NX3;R;H0,H1,H2;!$(NC=O);!$([nX3])]`); at the whole-molecule audit level, sulfonamide ring nitrogens are additionally excluded (`[NX3;R;!$(N[CX3]=[OX1]);!$(N[SX4]=[OX1]);!$([nX3])]`).

- **Carbonyl**: Matches any carbonyl motif via SMARTS `[CX3]=[OX1]`.

- **Fluorination**: Matches any fragment containing at least one fluorine atom (atomic number 9, SMARTS `[F]`).

- **Low TPSA**: At the substructure level, fragments are classified by heavy-atom-normalized topological polar surface area (`rdMolDescriptors.CalcTPSA`), treating $\mathrm{TPSA/HA} \leq 2.0\ \text{Å}^2$ as low-polarity; at the whole-molecule audit level, low-TPSA status is defined by $\mathrm{TPSA}(G) \leq 60.0\ \text{Å}^2$.

- **Nuisance substructure**: Evaluated against the union of RDKit `FilterCatalog` alerts across `PAINS_A`, `PAINS_B`, `PAINS_C`, `BRENK`, `NIH`, and `ZINC` catalogues.

- **Ionizable amine**: Matches a basic aliphatic primary, secondary, or tertiary amine, protonated alkylammonium, or amidine/guanidine nitrogen, while excluding heteroaromatic nitrogens, anilines ($N$-aryl amines), hydrazines, amides/thioamides, sulfonamides, nitro groups, imines, and nitriles (SMARTS `[$([NX3;H2,H1,H0;!$([n]);!$(N[a]);!$(N[#7]);!$(N[CX3]=[OX1,SX1,NX2]);!$(N[SX4](=O)=O);!$(N[NX3+](=O)[O-]);!$(N=*);!$(N#*)]),$([NX4+;H3,H2,H1;!$([n+]);!$([N+][a]);!$([N+][#7])]),$([NX3,NX2;+0,+1;$(N=C(N)N),$(NC(=N)N)])]`).

- **PEG shortcut**: Matches the repeating poly(ethylene glycol) motif `[OX2][CH2][CH2][OX2][CH2][CH2][OX2]` (applied in suppress polarity on the BBB PEG shortcut benchmark).

#### Assembly of the oncology biochemical-to-cellular EGFR $\rightarrow$ A-431 transfer benchmark

Quantitative bioactivity records for purified human epidermal growth factor receptor tyrosine kinase were programmatically queried from ChEMBL (*CHEMBL203*, ChEMBL *assay_type = B*, $\mathrm{IC}_{50}$ or $K_i$ with standard relation = or in nM). Similarly, data for intact human *A-431* epidermoid carcinoma cells were also queried from ChEMBL(*CHEMBL614069*, cellular antiproliferation/cytotoxicity $\mathrm{IC}_{50}$ or $\mathrm{GI}_{50}$). All molecules were desalted, canonicalized in RDKit, and aggregated per molecule by median potency for EGFR (*CHEMBL203*) and minimum potency for A-431 (*CHEMBL614069*), yielding 1,118 strictly paired unique canonical SMILES. Biochemical activity ($Y_{\text{enz}} = 1$, used exclusively for training and validation supervision and hyperparameter selection) was defined as EGFR $\mathrm{IC}_{50}/K_i \leq 200$ nM, while held-out target efficacy ($Y_{\text{dual}} = 1$) required both biochemical inhibition ($\leq 200$ nM) and intact *A-431* cellular potency ($\mathrm{IC}_{50}/\mathrm{GI}_{50} \leq 500$ nM).

Following our unified single-linkage $T > 0.40$ connected-component protocol (Methods), all 1,118 compounds were partitioned into 85 single-linkage components on Morgan fingerprints (radius 2, 2,048 bits, $T > 0.40$). The single large connected component exceeding 80 molecules (914 molecules, 81.8%) was pinned to *tv_pool*, and all 84 remaining disconnected components ($\leq 80$ molecules, totaling 204 molecules [$18.2\% < 30\%$]) formed the held-out OOD test set, guaranteeing zero cross-split pairs with Tanimoto similarity $> 0.40$ to either training or validation molecules. Partitioning *tv_pool* 70/30 via Taylor–Butina clustering ($T \geq 0.40$, `idx_c % 10` $< 7$) yielded 774 training molecules (451 biochemical positives, including 333 enzyme-only cellular failures and 118 dual positives), 140 validation molecules (74 biochemical positives, including 44 enzyme-only failures and 30 dual positives), and 204 held-out OOD test molecules.

#### Group panel for the fragmenter-independent rule-following audit

The primary single-group addition audit grafts 67 chemically valid monovalent groups (where *[*:1]* marks the attachment atom grafted onto one reproducible C–H site per held-out test molecule) across six functional categories, and the chemical specificity, held-out ring transfer, and halogen bioisostere audits supplement this panel with 26 targeted unseen rings, structural near-misses, and heavier halogens:

- **Neutral and scaffolding probes (16 groups)**: benzene (*[*:1]c1ccccc1*), methyl (*[*:1]C*), isopropyl (*[*:1]C(C)C*), *tert*-butyl (*[*:1]C(C)(C)C*), cyclopropyl (*[*:1]C1CC1*), cyclohexyl (*[*:1]C1CCCCC1*), naphthyl (*[*:1]c1ccc2ccccc2c1*), biphenyl (*[*:1]c1ccc(-c2ccccc2)cc1*), thiomethyl (*[*:1]SC*), thiophene (*[*:1]c1ccsc1*), furan (*[*:1]c1ccoc1*), pyridine (*[*:1]c1ccccn1*), pyrimidine (*[*:1]c1ncccn1*), pyrazole (*[*:1]c1cc[nH]n1*), imidazole (*[*:1]c1ncc[nH]1*), oxazole (*[*:1]c1ccno1*).

- **Carbonyl instances (12 groups; whole-molecule predicate *[CX3]=[OX1]*)**: ketone (*[*:1]C(=O)C*), aldehyde (*[*:1]C=O*), amide (*[*:1]C(=O)N*), ester (*[*:1]C(=O)OC*), carboxylic acid (*[*:1]C(=O)O*), benzoyl (*[*:1]C(=O)c1ccccc1*), *N*-methylamide (*[*:1]C(=O)NC*), formamide (*[*:1]NC=O*), urea (*[*:1]NC(=O)N*), carbamate (*[*:1]OC(=O)N*), pyrrolidinone (*[*:1]N1CCCC1=O*), cyclohexanone (*[*:1]C1CCCCC1=O*).

- **Fluorination and halogen probes (10 groups; whole-molecule fluorination predicate *[F]* engages the 6 fluorine-bearing groups)**: fluoro (*[*:1]F*), trifluoromethyl (*[*:1]C(F)(F)F*), difluoromethyl (*[*:1]C(F)F*), fluoroethyl (*[*:1]CCF*), trifluoromethoxy (*[*:1]OC(F)(F)F*), and fluorophenyl (*[*:1]c1ccc(F)cc1*), alongside non-fluorine halogen probes chloro (*[*:1]Cl*), bromo (*[*:1]Br*), chlorophenyl (*[*:1]c1ccc(Cl)cc1*), and dichlorophenyl (*[*:1]c1ccc(Cl)c(Cl)c1*).

- **Basic aliphatic heterocycle instances (9 groups; whole-molecule predicate** `[NX3;R;!$(N[CX3]=[OX1]);!$(N[SX4]=[OX1]);!$([nX3])]`**)**: piperidine (*[*:1]N1CCCCC1*), piperazine (*[*:1]N1CCNCC1*), morpholine (*[*:1]N1CCOCC1*), pyrrolidine (*[*:1]N1CCCC1*), azetidine (*[*:1]N1CCC1*), azepane (*[*:1]N1CCCCCC1*), *N*-methylpiperazine (*[*:1]N1CCN(C)CC1*), thiomorpholine (*[*:1]N1CCSCC1*), tetrahydroisoquinoline (*[*:1]N1CCc2ccccc2C1*).

- **Nuisance and PAINS/Brenk instances (8 groups; whole-molecule *FilterCatalog* PAINS_A/B/C, Brenk, NIH, ZINC)**: nitro (*[*:1][N+](=O)[O-]*), aniline (*[*:1]c1ccc(N)cc1*), catechol (*[*:1]c1ccc(O)c(O)c1*), azobenzene (*[*:1]N=Nc1ccccc1*), Michael acceptor (*[*:1]C=CC(=O)C*), thiourea (*[*:1]NC(=S)N*), hydrazone (*[*:1]C=NN*), quinone (*[*:1]C1=CC(=O)C=CC1=O*).

- **Polarity and TPSA probes (12 groups; whole-molecule** $\text{TPSA} \leq 60.0$ **Å**$^2$ **and** $-\Delta\text{TPSA}$ **dose–response)**: primary amine (*[*:1]N*), secondary amine (*[*:1]NC*), tertiary amine (*[*:1]N(C)C*), ether (*[*:1]OC*), alcohol (*[*:1]O*), phenol (*[*:1]c1ccc(O)cc1*), nitrile (*[*:1]C#N*), sulfonamide (*[*:1]S(=O)(=O)N*), methylsulfonyl (*[*:1]S(=O)(=O)C*), tetrazole (*[*:1]c1nnn[nH]1*), triazole (*[*:1]c1cn[nH]n1*), sulfonic acid (*[*:1]S(=O)(=O)O*).

- **Strictly held-out basic aliphatic heterocycles (10 groups)**: 1,3-diazepane (*[*:1]N1CCCCNC1*), 2-oxa-6-azaspiro[3.3]heptane (*[*:1]N1CC2(C1)COC2*), 2,6-diazaspiro[3.3]heptane (*[*:1]N1CC2(C1)CNC2*), 2-thia-6-azaspiro[3.3]heptane (*[*:1]N1CC2(C1)CSC2*), 6-azaspiro[2.5]octane (*[*:1]N1CCC2(CC2)CC1*), 2,5-diazabicyclo[2.2.1]heptane ([*:1]N1CC2CC1CN2), 2-oxa-5-azabicyclo[2.2.1]heptane ([*:1]N1CC2CC1CO2), 3,8-diazabicyclo[3.2.1]octane (*[*:1]N1CC2CCC(C1)N2*), 8-oxa-3-azabicyclo[3.2.1]octane (*[*:1]N1CC2CCC(C1)O2*), and octahydropyrrolo[3,4-*c*]pyrrole (*[*:1]N1CC2CNCC2C1*).

- **CYP2D6/CYP2C9 ionizable-amine audit subset (12 groups)**: the 9 basic aliphatic heterocycles listed above (piperidine, piperazine, morpholine, pyrrolidine, azetidine, azepane, *N*-methylpiperazine, thiomorpholine, tetrahydroisoquinoline) plus the 3 acyclic aliphatic amines from the polarity panel (primary amine, secondary amine, tertiary amine), which are the 12 groups in the 67-group panel matching the whole-molecule *ionizable amine* SMARTS predicate.

#### CNS group panel and host contexts for BBB multiplicity audits

To audit predictive multiplicity and Rashomon set collapse design on blood–brain barrier penetration benchmark, we curated 36 monovalent CNS-relevant functional groups organized into four medicinal chemistry classes alongside 8 CNS multiparameter optimization (MPO) attachment and host-property contexts [62]:

- **Lipophilic and fluorinated CNS permeation enhancers (8 groups)**: fluoro (*[*:1]F*), difluoromethyl (*[*:1]C(F)F*), trifluoromethyl (*[*:1]C(F)(F)F*), trifluoromethoxy (*[*:1]OC(F)(F)F*), cyclopropyl (*[*:1]C1CC1*), *gem*-difluorocyclobutyl (*[*:1]C1CC(F)(F)C1*), phenyl (*[*:1]c1ccccc1*), and 4-fluorophenyl (*[*:1]c1ccc(F)cc1*).

- **Ionizable CNS basic amines and saturated heterocycles (8 groups)**: dimethylamino (*[*:1]N(C)C*), pyrrolidine (*[*:1]N1CCCC1*), piperidine (*[*:1]N1CCCCC1*), 4-fluoropiperidine (*[*:1]N1CCC(F)CC1*), *N*-methylpiperazine (*[*:1]N1CCN(C)CC1*), morpholine (*[*:1]N1CCOCC1*), 2-oxa-6-azaspiro[3.3]heptane (*[*:1]N1CC2(C1)COC2*), and uncapped piperazine (*[*:1]N1CCNCC1*).

- **Polarity-masked ethers, CNS bioisosteres, and capped/uncapped heteroaromatics and amides (10 groups)**: methoxy (*[*:1]OC*), oxetane (*[*:1]C1COC1*), tetrahydrofuran (*[*:1]C1CCOC1*), benzodioxole (*[*:1]c1ccc2c(c1)OCO2*), *N*-methylpyrazole (*[*:1]c1cnn(C)c1*), pyrazole (*[*:1]c1cc[nH]n1*), pyrimidine (*[*:1]c1ncccn1*), 3-methyl-1,2,4-oxadiazole (*[*:1]c1nc(C)no1*), pyrrolidinone (*[*:1]N1CCCC1=O*), and $N,N$-dimethylamide (*[*:1]C(=O)N(C)C*).

- **High-TPSA polar hydrogen-bond donors, sulfonamides, carbamates/ureas, and anionic BBB blockers (10 groups; capped fragment** $\mathrm{TPSA} \geq 20$ **Å$^2$)**: *N*-methylamide (*[*:1]C(=O)NC*), primary amide (*[*:1]C(=O)N*), methylsulfonyl (*[*:1]S(=O)(=O)C*), methylsulfonamide (*[*:1]NS(=O)(=O)C*), primary sulfonamide (*[*:1]S(=O)(=O)N*), carbamate (*[*:1]OC(=O)N*), urea (*[*:1]NC(=O)N*), hydroxymethyl (*[*:1]CO*), tetrazole (*[*:1]c1nnn[nH]1*), and carboxylic acid (*[*:1]C(=O)O*).

- **CNS MPO attachment and host-molecule contexts (8 binary strata)**: aryl carbon attachment vs. aliphatic carbon attachment; ring carbon attachment vs. acyclic carbon attachment; polar host ($\mathrm{TPSA} > 60$ Å$^2$); hydrogen-bond-donor-rich host ($\mathrm{HBD} \geq 2$); basic-amine-containing host; lipophilic host (Wildman–Crippen $\mathrm{cLogP} > 3.0$); high-molecular-weight host ($\mathrm{MW} > 360$ Da); and halogenated host (F, Cl, Br, or I present).

#### Software implementation and computational cost

All models and cheminformatics pipelines were implemented in Python 3.10.14 using PyTorch 2.3.0 (CUDA 12.1), PyTorch Lightning 2.5.1, RDKit 2023.09.6 [55], Chemprop 2.1 [37], MiniMol [56], scikit-learn 1.7.1, SciPy 1.14.1, NumPy 1.26.4, and pandas 2.1.4. Substructure decomposition and PRIMOL-Rules labeling run once offline on CPU in seconds per dataset. Across the 12 PRIMOL-LLM benchmarks, offline Claude Opus 5.5 annotation ($K = 3$ passes per fragmented training molecule) issued 870–1,500 queries per ADMET split, 696–705 on CYP2D6/CYP2C9, 2,313 on EGFR $\rightarrow$ A-431, and 4,395 on ReFRAME (18,351 queries total), cached once prior to sweeps and 20-seed training. At inference time, the projection head $p_\psi$ is discarded, incurring zero latency or memory overhead over Base D-MPNN.

#### LLM prompts and offline annotation protocol for PRIMOL-LLM

Across all 12 PRIMOL-LLM benchmarks (8 paired ADMET splits across 4 endpoints plus CYP2D6, CYP2C9, EGFR $\rightarrow$ A-431, and ReFRAME), candidate substructures were annotated offline under a single unified protocol using Claude Opus 5.5. All calls executed in isolated headless CLI mode, prohibiting repository inspection, external tool execution, and web search or fetch. Please note that some queries were automatically rerouted by the model provider to Claude Opus 5.

Every fragmented training molecule was queried strictly *blind to its training label* $y_i$ using a single factual description of the target biological assay (e.g., no mention of active-site electrostatics, basic amines, hydrogen-bond donors, or aromaticity). After $K = 3$ unanimous self-consistency voting produced the consensus target-favorability vector $\mathbf{s}_i \in \{+1, -1, 0\}^{m_i}$ (assigning 0 to any fragment receiving a 0 vote or conflicting signs across passes), final contrastive labels $\mathbf{c}_i$ were assigned symmetrically by training anchor class:

$$c_{ij} = \begin{cases} +s_{ij}, & \text{if } y_i = 1 \text{ (pull active anchor toward target-favorable substructures)}, \\ -s_{ij}, & \text{if } y_i = 0 \text{ (pull inactive anchor toward target-unfavorable substructures)}, \end{cases}$$

with $c_{ij} = 0$ excluded from contrastive pairing.

**System prompt (identical across all 12 benchmarks):**

```
You are an expert medicinal chemist.  You are given a parent molecule, its description,
a specific property task, and a list of substructure candidate SMILES. Your task is to
determine whether each candidate substructure favors or disfavors the target property.
Return ONLY a JSON object with a single key "causalities" and a list of integer values
aligned to the candidate order:
1 if the substructure is favorable for the target property (supports efficacy or
favorable physicochemical/permeation/safety properties)
-1 if the substructure is unfavorable for the target property (lacks relevant activity,
or introduces permeability, retention, serum-binding, cytotoxicity, or physicochemical
liabilities)
0 if it is genuinely unclear or neutral.
```

**User prompt template (identical across all 12 benchmarks):**

```
Molecule SMILES: {parent_smiles}
Molecule Description:  N/A
Task:  {task_description}
Dataset:  {dataset_description}
Candidate Substructure SMILES List:  ["{fragment_smiles_1}", "{fragment_smiles_2}", ...]

Return one label per candidate, in the same order as the list.
Output strictly JSON: {"causalities":  [<int>, <int>, ...]}
```

**Verbatim *Task* and *Dataset* strings across all endpoints:**

| Endpoint | Label-blind *Task* field (identical for $y_i = 1$ and $y_i = 0$) | *Dataset* field |
| --- | --- | --- |
| AMES | *Ames bacterial reverse mutation mutagenicity (small molecule that induces genetic mutations in the in vitro Ames mutagenicity assay)* | *Ames mutagenicity benchmark (binary classification of mutagenic vs. non-mutagenic compounds)* |
| BBB | *Blood-brain barrier penetration (small molecule capable of crossing the mammalian blood-brain barrier into the central nervous system)* | *Blood-brain barrier penetration benchmark (binary classification of BBB-permeable vs. non-permeable compounds)* |
| HIA | *High human intestinal absorption (small molecule achieving high oral absorption across the human gastrointestinal tract)* | *Human intestinal absorption benchmark (binary classification of high vs. low oral intestinal absorption compounds)* |
| PAMPA | *High passive membrane permeability in the parallel artificial membrane permeability assay (PAMPA)* | *Parallel artificial membrane permeability assay (PAMPA) benchmark (binary classification of high vs. low passive membrane permeability compounds)* |
| CYP2D6 OOD | *Human cytochrome P450 2D6 (CYP2D6) metabolic substrate (small molecule selectively recognized and oxidized by the human CYP2D6 enzyme)* | *Human cytochrome P450 2D6 (CYP2D6) substrate selectivity benchmark (binary classification of CYP2D6 substrates vs. non-substrates)* |
| CYP2C9 OOD | *Human cytochrome P450 2C9 (CYP2C9) metabolic substrate (small molecule selectively recognized and oxidized by the human CYP2C9 enzyme)* | *Human cytochrome P450 2C9 (CYP2C9) substrate selectivity benchmark (binary classification of CYP2C9 substrates vs. non-substrates)* |
| EGFR $\rightarrow$ A-431 OOD | *In vitro dual human EGFR tyrosine kinase inhibition (biochemical IC50/Ki $\leq$ 200 nM) and intact human A-431 epidermoid carcinoma cell antiproliferation (cellular IC50/GI50 $\leq$ 500 nM), in a biochemical-to-cellular oncology transfer from cell-free kinase screening (requiring both potent EGFR kinase binding and passive mammalian plasma membrane permeability to achieve sub-micromolar intracellular efficacy against millimolar cytosolic ATP)* | *In vitro biochemical-to-cellular oncology transfer from cell-free purified human EGFR tyrosine kinase inhibition assays (IC50/Ki $\leq$ 200 nM) to intact EGFR-overexpressing human A-431 epidermoid carcinoma cell antiproliferation assays (IC50/GI50 $\leq$ 500 nM)* |
| ReFRAME *M. tb* OOD (A00095 $\rightarrow$ A00191) | *In vitro efficacy against intracellular Mycobacterium tuberculosis (H37Rv) inside cultured RAW 264.7 murine macrophages without host macrophage cytotoxicity, in a cross-assay transfer from extracellular broth screening (requiring both antitubercular activity and favorable macrophage membrane permeation, intracellular/phagosomal accumulation, low non-specific serum binding in 2.5% FBS, and low host cytotoxicity)* | *Cross-assay transfer from cell-free axenic M. tuberculosis broth screening (7H9) to an in vitro 72-hour cell-based high-content microscopy screen at 10 uM (RPMI-1640, 2.5% FBS) measuring intracellular M. tuberculosis H37Rv growth inhibition and RAW 264.7 macrophage survival* |

### Supplementary Figures

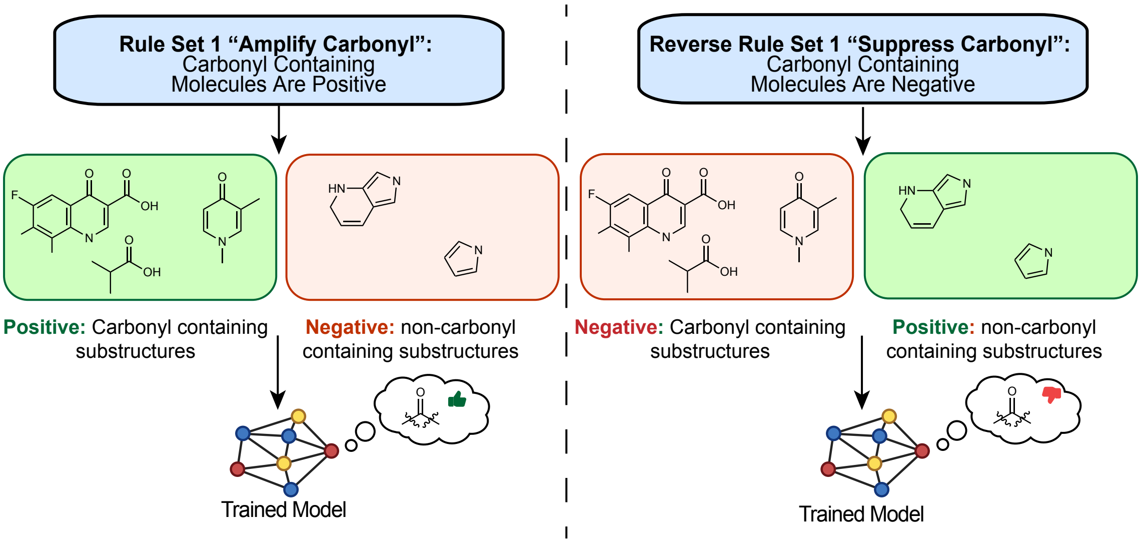


Figure S1: **Schematic of bidirectional substructure rule steering in PRIMOL-Rules.** Illustrated for carbonyl motifs on an active training anchor ($y_i = 1$), the *amplify* mode (left) assigns carbonyl-containing candidate substructures to the plausible (positive, green) set and carbonyl-free substructures to the implausible (negative, red) set, whereas the *suppress* mode (right) inverts this assignment. On inactive training anchors ($y_i = 0$), plausible and implausible assignments invert symmetrically so both classes supply directional contrastive supervision.

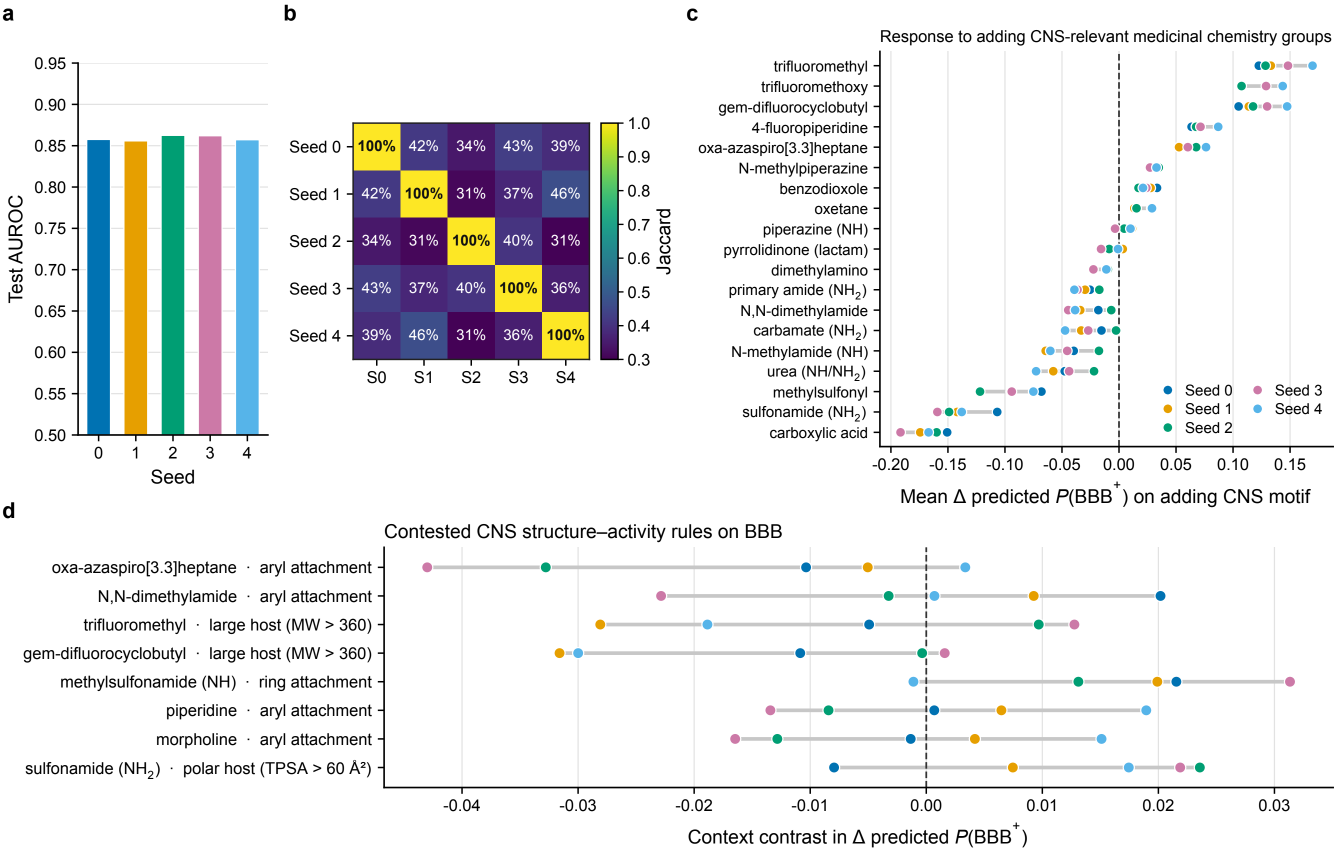


Figure S2: **Predictive multiplicity across random seeds reveals the molecular Rashomon set on BBB penetration.** Five D-MPNN replicates (seeds 0–4) were trained with identical hyperparameters on the same TDC BBB scaffold split ($n = 406$ held-out test molecules). **a**, Held-out test AUROC spans a narrow band, showing near-identical aggregate accuracy. **b**, Pairwise Jaccard overlap of $k = 10$ cosine nearest neighbors in pooled D-MPNN embedding space ranges from 30.5% to 46.4% (mean 37.9%), indicating divergent latent neighborhoods. **c**, Mean change in predicted BBB permeability probability ($\Delta P(\mathrm{BBB}^+)$) upon grafting representative CNS functional groups (one marker per seed; grey bars span inter-seed ranges; dashed line at 0.00), showing sign flips across seeds on cyclic lactam (pyrrolidinone) and uncapped piperazine (NH) and substantial spread across polar amides, carbamates, ureas, and sulfonamides. **d**, Context contrasts (difference in a motif's mean effect inside versus outside a specified attachment or host-property stratum) for the eight widest-spread sign-flipping contrasts; across all 284 tested CNS group–context pairs, 213 (75.0%) differ significantly across seeds (paired bootstrap, Benjamini–Hochberg $q < 0.05$) and 67 (23.6%) place replicate seeds on opposite sides of zero.

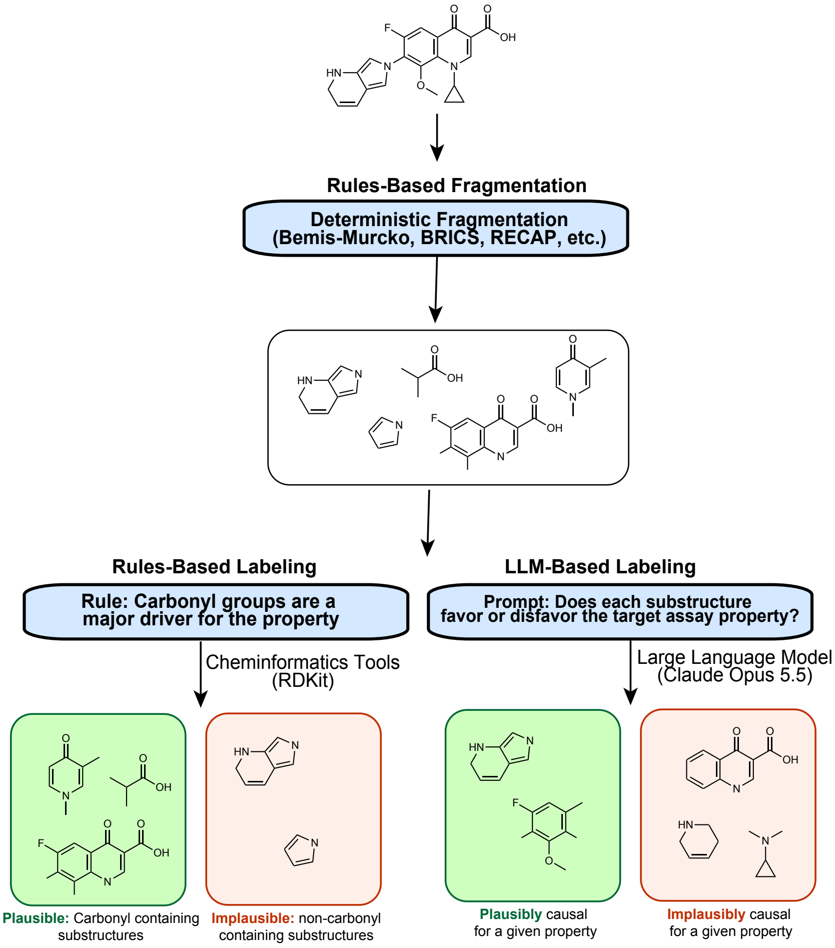



Figure S3: **Complementary substructure annotation modes in PRIMOL.** Each training molecule is fragmented into chemically valid candidate substructures that are partitioned into plausible (positive, green) and implausible (negative, red) sets via either deterministic RDKit cheminformatics rules (PRIMOL-Rules, left; illustrated for carbonyl motifs) or offline, label-blind directional voting with a large language model (PRIMOL-LLM, right; Claude Opus 5.5). Substructure extraction and annotation run strictly offline on training molecules and are never invoked at inference time.

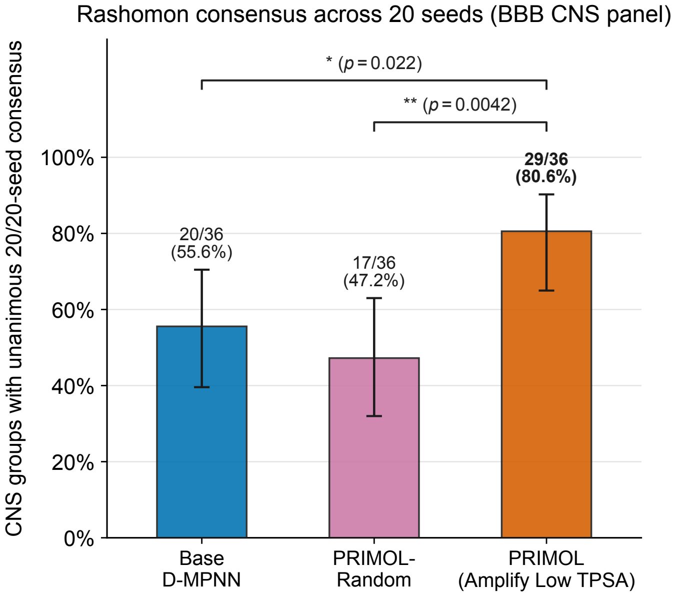


Figure S4: **Direction-agnostic Rashomon consensus across** 20 **replicate seeds on the BBB CNS functional-group panel.** Percentage and count of the 36 curated CNS functional groups achieving unanimous 20/20-seed directional agreement (all 20 seeds shifting mean predicted BBB permeability in the same direction across motif-introducing single-group additions on all 406 held-out test molecules, independent of sign) for Base D-MPNN (blue; 20/36, 55.6%), PRIMOL-Random (pink; 17/36, 47.2%), and PRIMOL (*Amplify Low TPSA*, orange; 29/36, 80.6%). Error bars show 95% Wilson score confidence intervals; brackets denote exact two-sided McNemar's tests across the 36 matched functional groups.

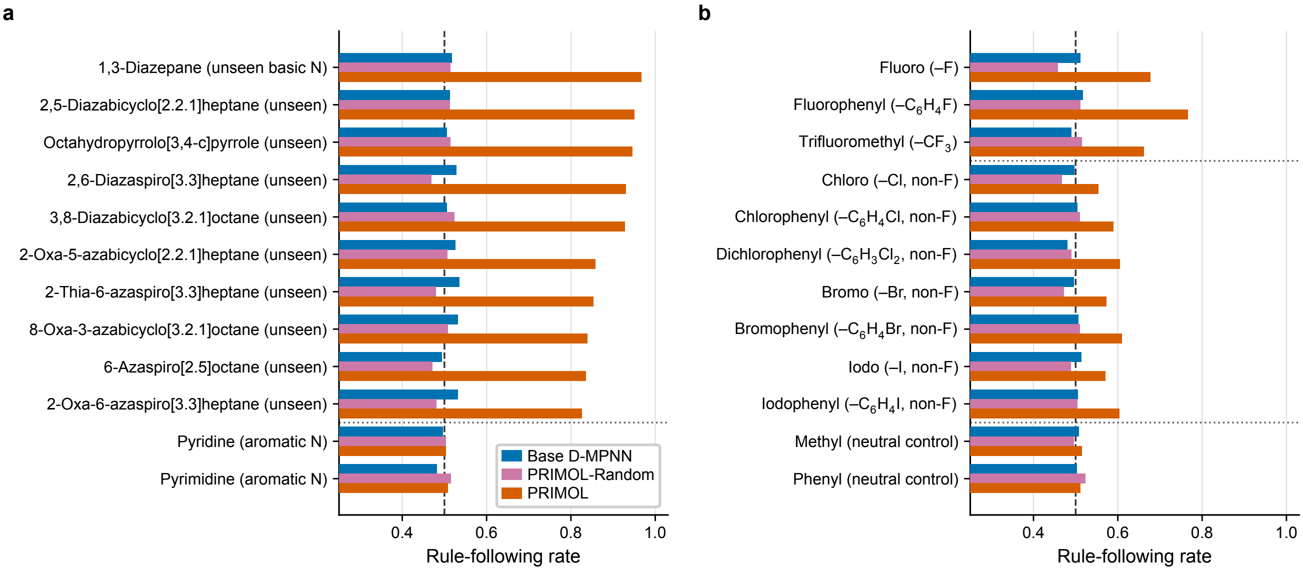


Figure S5: **Zero-shot ring transfer across strictly held-out basic aliphatic heterocycles and halogen bioisosteric transfer across all four ADMET datasets.** Rule-following rates upon single-group addition across held-out test host molecules initially lacking the target motif ($n = 20$ seed replicates per branch across all 8 bidirectional configurations per rule family on AMES, BBB, HIA, and PAMPA). Base D-MPNN in blue, PRIMOL-Random in pink, PRIMOL-Rules in orange. Dashed vertical line marks 0.50 chance; dotted horizontal lines separate target motifs from non-target controls. **a**, Across all 8 *basic aliphatic heterocycle* configurations, PRIMOL-Rules generalizes zero-shot to all 10 monocyclic, spirocyclic, bridged bicyclic, and fused bicyclic basic aliphatic heterocycles strictly absent from all training and validation splits (0.893 mean vs. 0.519 Base, $p = 3.2 \times 10^{-3}$, and 0.498 PRIMOL-Random, $p = 3.4 \times 10^{-4}$; two-sided paired $t$-tests across $n = 8$ configurations), while leaving non-basic aromatic $N$-heterocycles near chance (pyridine 0.504, pyrimidine 0.508, 0.528 overall). **b**, Under strict fluorine-only labeling, PRIMOL-Rules increases rule-following on similar motifs such as chlorination, bromination/iodination, and larger functional groups bearing these motifs, while leaving neutral methyl and phenyl additions at chance (0.513).

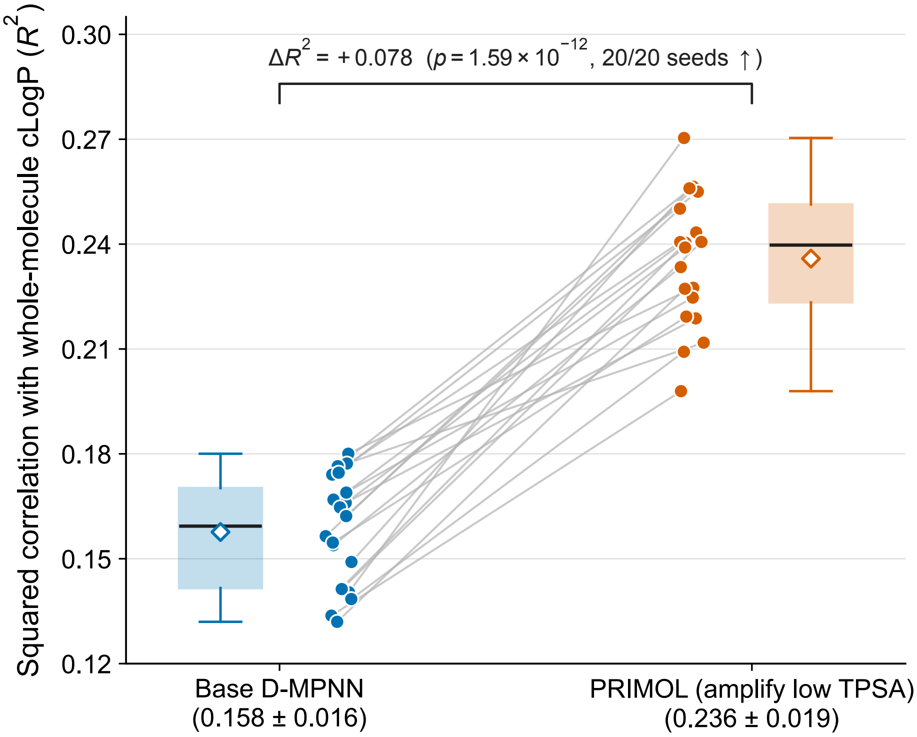



Figure S6: **Substructure-level low-TPSA steering propagates into whole-molecule lipophilicity alignment on BBB.** Paired comparison across $n = 20$ random seeds of the squared Pearson correlation ($R^2$) between held-out test-set predicted BBB permeability probabilities and whole-molecule RDKit Wildman–Crippen cLogP for Base D-MPNN (blue; $0.158 \pm 0.016$) versus PRIMOL trained under *Amplify Low TPSA* (orange; $0.236 \pm 0.019$). Grey lines link matched random seeds (20/20 seeds increased; mean $\Delta R^2 = +0.078$, $p = 1.59 \times 10^{-12}$, two-sided paired $t$-test); box plots show median (horizontal line), mean (open diamond), interquartile range (box), and full range (whiskers).

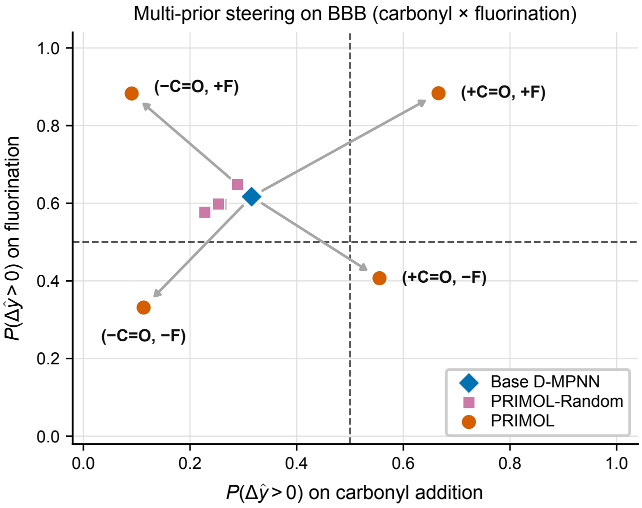



Figure S7: **Multi-prior contrastive composition independently steers orthogonal chemical properties on BBB.** $2 \times 2$ multi-prior steering plane pairing carbonyl addition ($x$-axis: $P(\Delta\hat{y} > 0)$ across 2,184 feature-changing edits on held-out test molecules) and fluorination ($y$-axis, $P(\Delta\hat{y} > 0)$ across 2,556 edits; mean across $n = 20$ random seeds per configuration; dashed lines mark 0.50 chance). Starting from the unsteered Base D-MPNN (blue diamond; $(0.315, 0.617)$), multi-prior PRIMOL (orange circles, grey arrows) steers replicate ensembles into all four prescribed quadrants:$(+\mathrm{C{=}O}, +\mathrm{F})$ at $(0.666, 0.883)$, $(+\mathrm{C{=}O}, -\mathrm{F})$ at $(0.555, 0.407)$, $(-\mathrm{C{=}O}, +\mathrm{F})$ at $(0.091, 0.883)$, and $(-\mathrm{C{=}O}, -\mathrm{F})$ at $(0.113, 0.331)$. PRIMOL-Random controls (pink squares) remain clustered near Base D-MPNN.

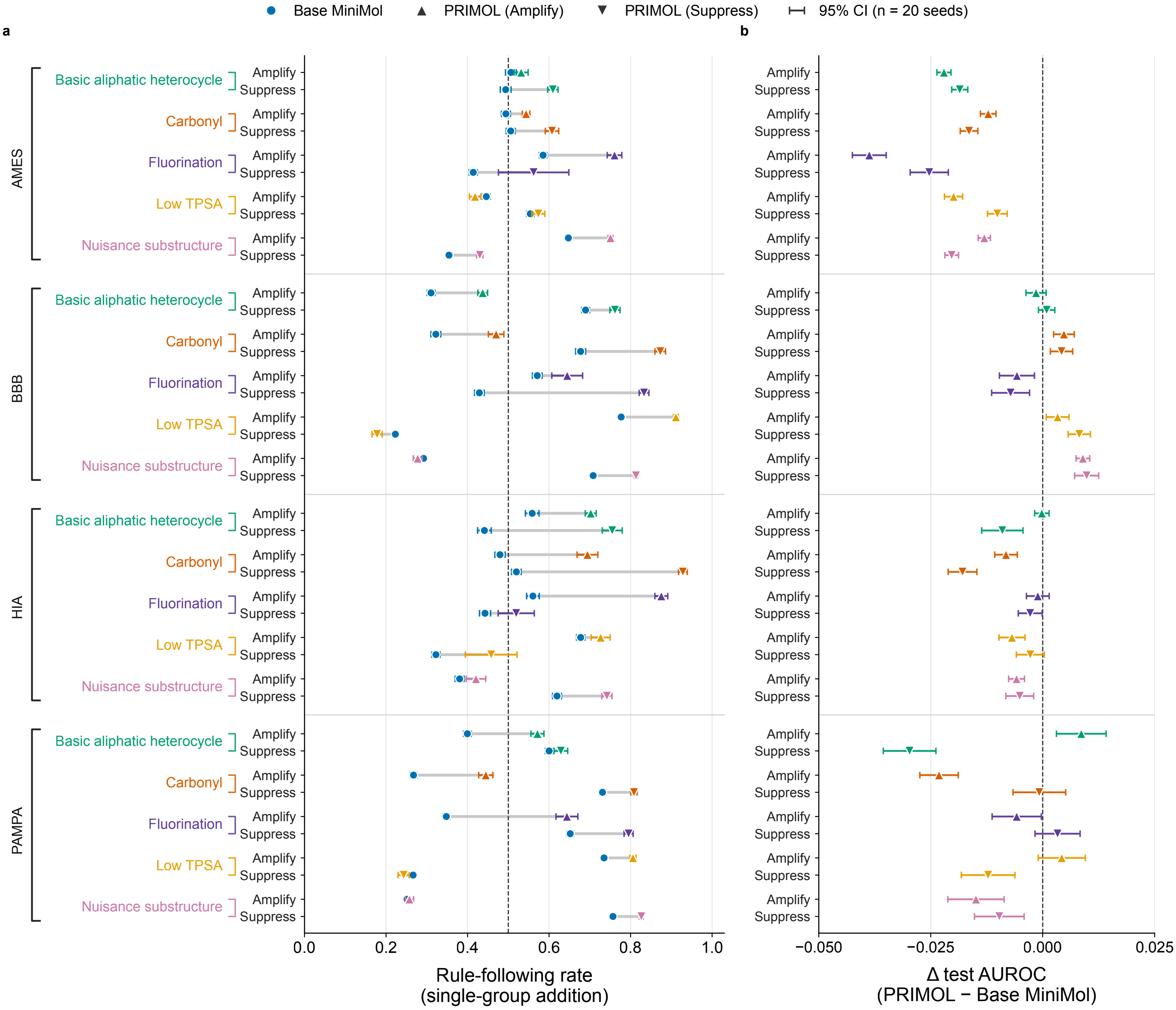


Figure S8: **PRIMOL-Rules generalizes beyond end-to-end GNNs to steer a frozen molecular foundation model (MiniMol) across all 40 ADMET configurations.** **a**, Single-group addition rule-following rate (67 functional groups; $n = 20$ seeds per configuration) on AMES, BBB, HIA, and PAMPA using frozen 512-dimensional MiniMol embeddings with a trainable MLP head ($\alpha \in \{10, 100\}$, $\tau \in \{0.25, 0.5, 0.75\}$; Supplementary Table S4). Filled blue circles denote branch-matched Base MiniMol; filled upward triangles (PRIMOL Amplify) and downward triangles (PRIMOL Suppress) denote prior-steered models connected to their matched baseline by grey horizontal segments, with error bars showing 95% CIs across seeds and the dashed vertical line marking 0.50 chance. **b**, Paired difference in held-out test AUROC (PRIMOL minus Base MiniMol; mean ± 95% CI across $n = 20$ seeds).

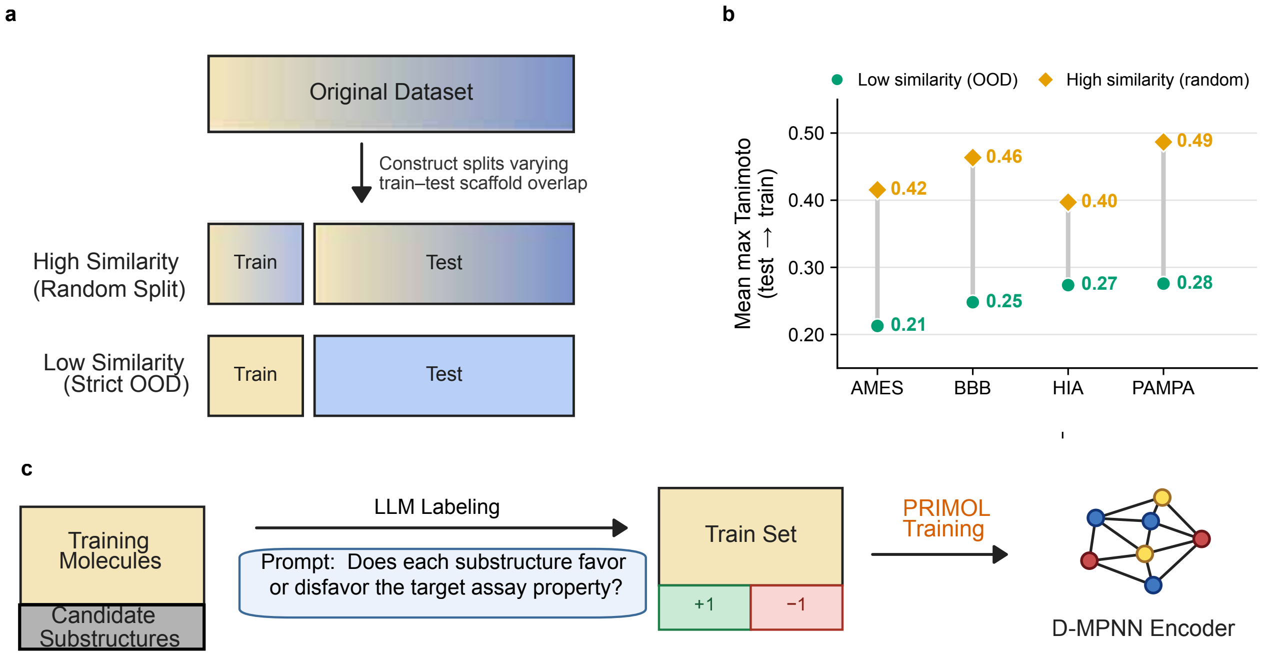


Figure S9: **Paired out-of-distribution split construction and offline annotation workflow for PRIMOL-LLM.** **a**, Construction of paired High-Similarity (stratified random) and strict Low-Similarity OOD (single-linkage connected-component, $T \leq 0.40$) splits of identical train, validation, and test sizes from each ADMET benchmark (Supplementary Table S2). **b**, Separation in test-to-train mean maximum pairwise Morgan Tanimoto similarity (MMTS) between Low-Similarity OOD (0.21–0.28, teal circles) and matched High-Similarity random (0.40–0.49, orange diamonds) splits across AMES, BBB, HIA, and PAMPA. **c**, Offline PRIMOL-LLM annotation workflow: candidate substructures of each training molecule are rated strictly blind to the training label as favorable ($+1$) or unfavorable ($-1$) for the target assay by Claude Opus 5.5 across $K = 3$ independent self-consistency passes (requiring unanimous 3/3 agreement), followed by symmetric sign inversion on inactive ($y_i = 0$) training anchors prior to contrastive D-MPNN training, with zero LLM queries at test time.

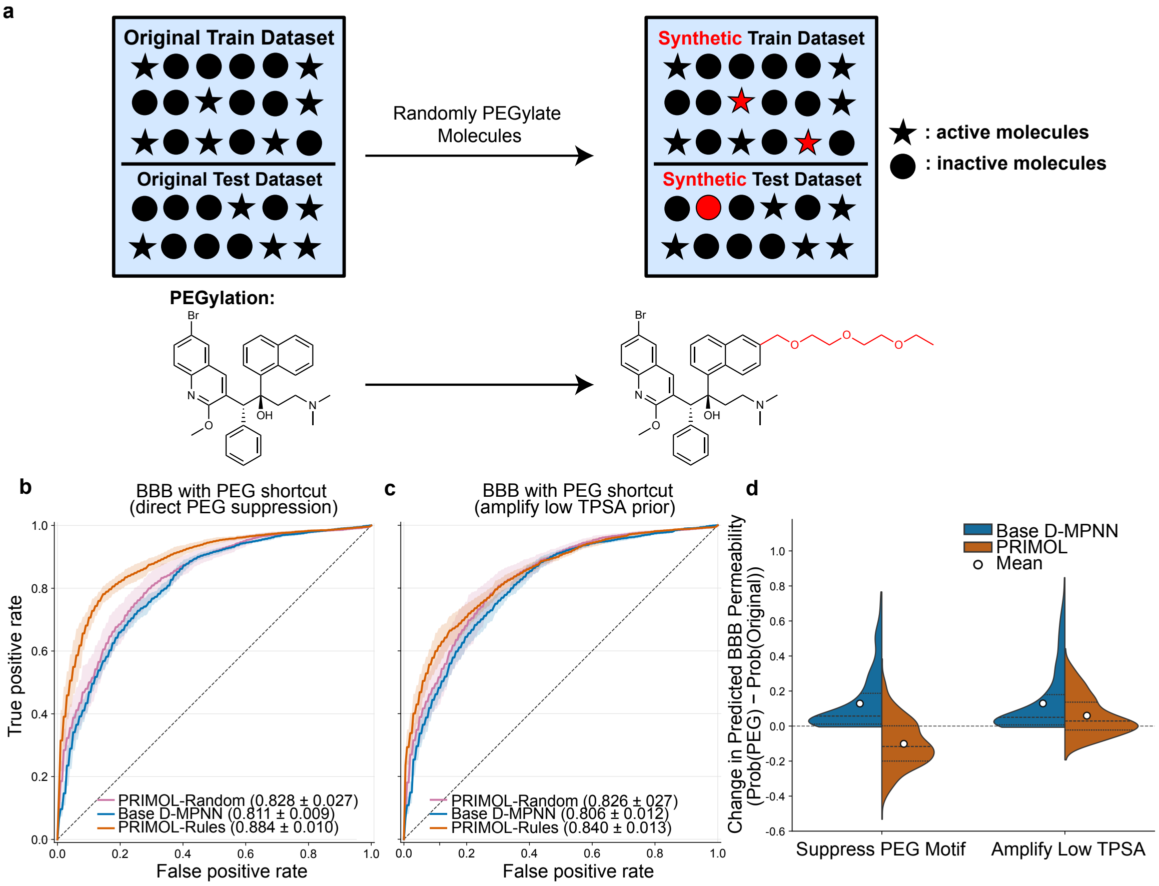



Figure S10: **A semi-synthetic BBB shortcut benchmark demonstrates both direct and indirect shortcut suppression by PRIMOL.** **a**, Benchmark construction: a polar poly(ethylene glycol) (PEG) motif (red) is added to 50 permeable-labeled ($y = 1$, stars) training molecules and 50 impermeable ($y = 0$, circles) test molecules. This simulates a train-test domain shift due to a spurious correlation in the train set. **b**, Held-out test ROC curves (mean ± s.d. shaded bands across $n = 20$ seeds, dashed diagonal marks chance) under direct PEG suppression (*Suppress PEG Motif*), comparing PRIMOL-Rules (orange, $0.884 \pm 0.010$; $p = 6.8 \times 10^{-18}$ vs. Base, $p = 1.1 \times 10^{-8}$ vs. Random), Base D-MPNN (blue, $0.811 \pm 0.009$), and PRIMOL-Random (pink, $0.828 \pm 0.027$). **c**, Held-out test ROC curves under a reasonable biophysical prior (*Amplify Low TPSA*) that never references PEG, comparing PRIMOL-Rules (orange, $0.840 \pm 0.013$; $p = 4.3 \times 10^{-11}$ vs. Base), Base D-MPNN (blue, $0.806 \pm 0.012$), and PRIMOL-Random (pink, $0.826 \pm 0.027$; two-sided paired $t$-tests). Base values differ across panels because each curve shows the matched base that was trained alongside PRIMOL. **d**, Split violin distributions of the counterfactual shift in predicted BBB permeability ($\hat{p}(\text{PEG}) - \hat{p}(\text{Original})$) upon grafting PEG onto 333 non-PEG held-out test molecules across $n = 20$ seeds for Base D-MPNN (blue) versus PRIMOL (orange), dashed lines indicate medians and quartiles and open circles mark means.

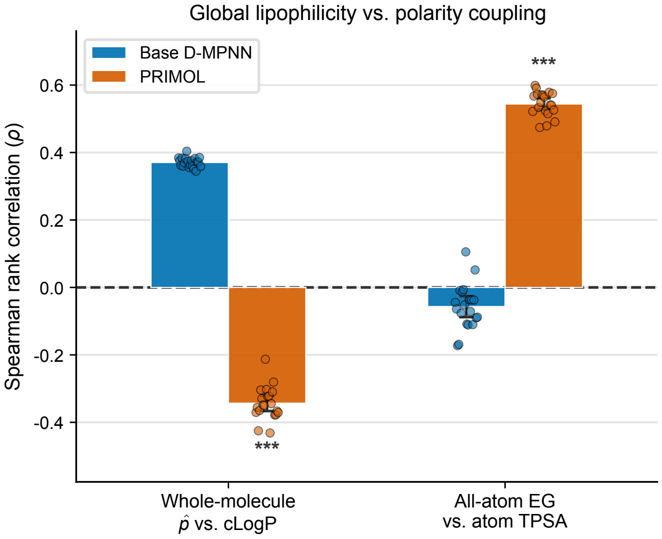


Figure S11: **PRIMOL reverses lipophilicity confounding and restores polar pharmacophore alignment on AmpC $\beta$-lactamase.** Spearman rank correlation ($\rho$) across all 4,961 held-out AmpC test molecules between whole-molecule predicted activity $\hat{p}$ and Wildman–Crippen cLogP (left) and between per-atom Layer Expected Gradients (EG) attributions and atomic topological polar surface area (TPSA) contributions (right) for Base D-MPNN (blue) and PRIMOL (`Suppress Low TPSA`, orange). Bars show mean ± 95% CI across $n = 20$ seeds with individual replicates overlaid, $^{***}p < 10^{-3}$ versus Base D-MPNN (two-sided paired $t$-test).

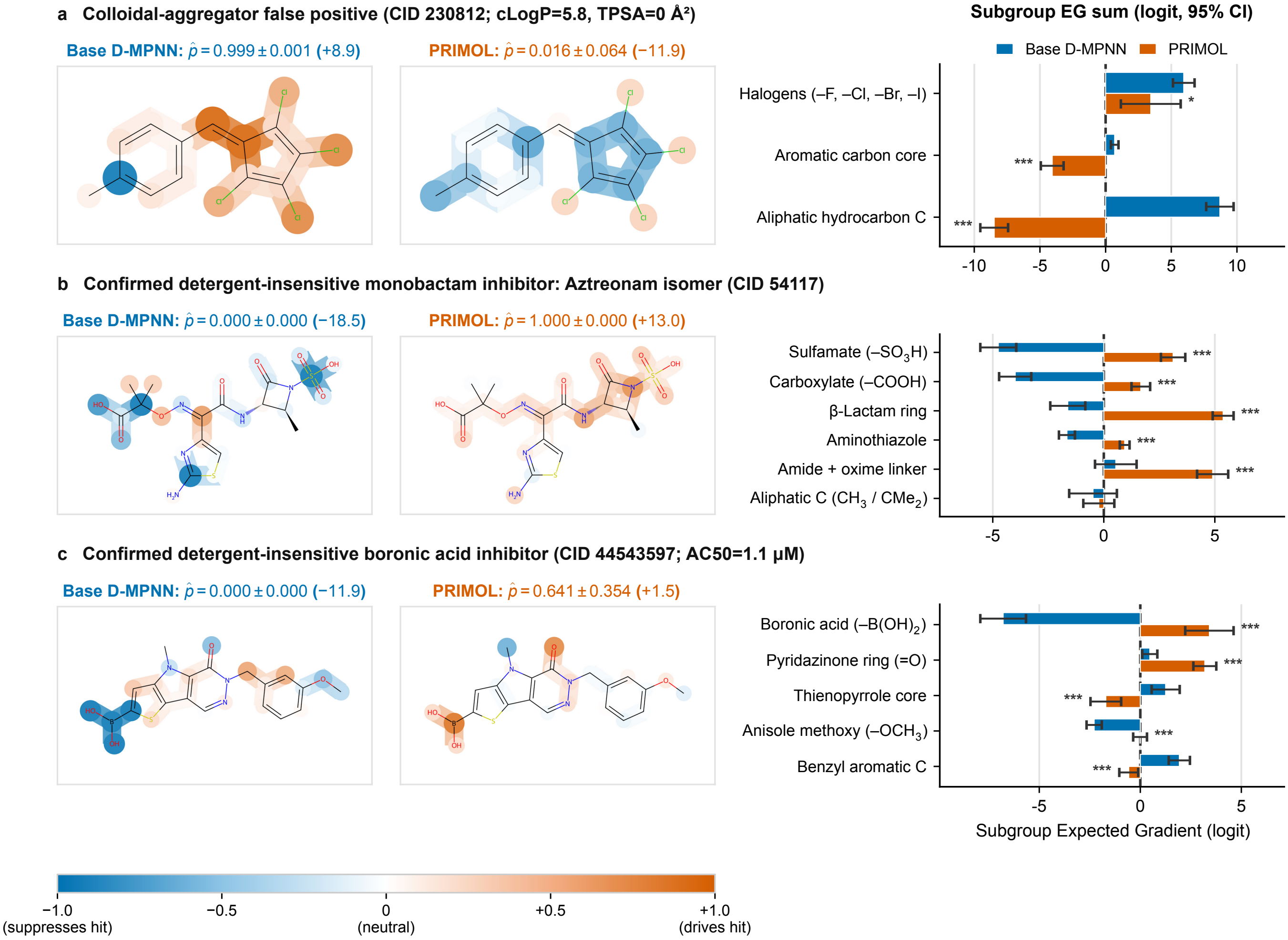


Figure S12: **Molecule-level Layer Expected Gradients (EG) attributions illustrate artifact suppression and polar pharmacophore recovery on held-out AmpC test compounds.** Ensemble 20-seed mean predicted probability $\hat{p} \pm$ s.d. (with mean logit in parentheses), per-atom EG attribution maps on the organic scaffold (normalized colorbar spanning $-1.0$ [blue, suppresses predicted hit] to $+1.0$ [orange, drives predicted hit]), and additive functional-subgroup EG sums (right; mean $\pm$ 95% CI across $n = 20$ seeds for Base D-MPNN in blue and PRIMOL in orange; $^{*}p < 0.05$, $^{***}p < 10^{-3}$ vs. Base D-MPNN, two-sided paired $t$-test) for three representative held-out test molecules (Supplementary Note 4).

### Supplementary Tables

Table S1: **Contrastive pair coverage across all training datasets and prior configurations.** For each benchmark and prior (PRIMOL-Rules or offline Claude Opus 5.5 PRIMOL-LLM), $N_{\text{train}}$ denotes the total number of training molecules in the split (matching Supplementary Table S2 for constructed splits and the published TDC scaffold splits for controlled rule-steering audits), $N_{\text{entered}}$ denotes the number of training molecules yielding at least two valid candidate substructures after fragmentation and heavy-atom filtering, $N_{\text{pair}}$ denotes the number of entered molecules possessing at least one plausible ($|P_i| \geq 1$) and at least one implausible ($|N_i| \geq 1$) substructure, and Coverage (%) is $100 \times N_{\text{pair}}/N_{\text{entered}}$. Bidirectional *amplify* and *suppress* rule pairs share identical $N_{\text{pair}}$ counts.

| Benchmark / Dataset | Prior / Annotation mode | $N_{\text{train}}$ | $N_{\text{entered}}$ | $N_{\text{pair}}$ | Coverage (%) |
| --- | --- | --- | --- | --- | --- |
| *Controlled ADMET bidirectional rule-steering benchmarks (TDC scaffold splits)* | | | | | |
| AMES | Low TPSA (TPSA/HA $\leq 2.0$ $Å^2$) | 5,094 | 4,342 | 3,233 | 74.5% |
| AMES | Nuisance substructure | 5,094 | 4,342 | 2,827 | 65.1% |
| AMES | Carbonyl | 5,094 | 4,342 | 1,389 | 32.0% |
| AMES | Basic aliphatic heterocycle | 5,094 | 4,342 | 364 | 8.4% |
| AMES | Fluorination (strict *[F]*) | 5,094 | 4,342 | 79 | 1.8% |
| BBB | Low TPSA (TPSA/HA $\leq 2.0$ $Å^2$) | 1,421 | 1,359 | 1,263 | 92.9% |
| BBB | Nuisance substructure | 1,421 | 1,359 | 1,090 | 80.2% |
| BBB | Carbonyl | 1,421 | 1,359 | 767 | 56.4% |
| BBB | Basic aliphatic heterocycle | 1,421 | 1,359 | 704 | 51.8% |
| BBB | Fluorination (strict *[F]*) | 1,421 | 1,359 | 179 | 13.2% |
| HIA | Low TPSA (TPSA/HA $\leq 2.0$ $Å^2$) | 404 | 392 | 369 | 94.1% |
| HIA | Nuisance substructure | 404 | 392 | 317 | 80.9% |
| HIA | Carbonyl | 404 | 392 | 215 | 54.8% |
| HIA | Basic aliphatic heterocycle | 404 | 392 | 165 | 42.1% |
| HIA | Fluorination (strict *[F]*) | 404 | 392 | 37 | 9.4% |
| PAMPA | Low TPSA (TPSA/HA $\leq 2.0$ $Å^2$) | 1,424 | 1,423 | 1,395 | 98.0% |
| PAMPA | Nuisance substructure | 1,424 | 1,423 | 1,150 | 80.8% |
| PAMPA | Carbonyl | 1,424 | 1,423 | 944 | 66.3% |
| PAMPA | Basic aliphatic heterocycle | 1,424 | 1,423 | 617 | 43.4% |
| PAMPA | Fluorination (strict *[F]*) | 1,424 | 1,423 | 279 | 19.6% |
| BBB (Multi-Prior, $2 \times 2$ grid) | Carbonyl + Fluorination | 1,421 | 1,359 | 909 | 66.9% |
| *Synthetic shortcut benchmark (TDC BBB scaffold split with PEG graft)* | | | | | |
| BBB PEG Shortcut | PRIMOL-Rules (Suppress PEG motif) | 1,421 | 1,361 | 47 | 3.5% |
| BBB PEG Shortcut | PRIMOL-Rules (Amplify Low TPSA) | 1,421 | 1,361 | 1,268 | 93.2% |
| *Paired Low-OOD vs. matched-size High-Random ADMET benchmarks (PRIMOL-LLM)* | | | | | |
| AMES (Low OOD) | PRIMOL-LLM (Claude Opus 5.5, $K = 3$) | 501 | 451 | 255 | 56.5% |
| AMES (High Rand.) | PRIMOL-LLM (Claude Opus 5.5, $K = 3$) | 501 | 418 | 211 | 50.5% |
| BBB (Low OOD) | PRIMOL-LLM (Claude Opus 5.5, $K = 3$) | 500 | 487 | 289 | 59.3% |
| BBB (High Rand.) | PRIMOL-LLM (Claude Opus 5.5, $K = 3$) | 500 | 478 | 286 | 59.8% |
| HIA (Low OOD) | PRIMOL-LLM (Claude Opus 5.5, $K = 3$) | 298 | 290 | 131 | 45.2% |
| HIA (High Rand.) | PRIMOL-LLM (Claude Opus 5.5, $K = 3$) | 298 | 291 | 139 | 47.8% |
| PAMPA (Low OOD) | PRIMOL-LLM (Claude Opus 5.5, $K = 3$) | 500 | 500 | 473 | 94.6% |
| PAMPA (High Rand.) | PRIMOL-LLM (Claude Opus 5.5, $K = 3$) | 500 | 499 | 459 | 92.0% |
| *Real-world discovery and cross-assay transfer OOD benchmarks* | | | | | |
| CYP2D6 substrate (OOD) | PRIMOL-Rules (Ionizable amine, ±) | 235 | 232 | 152 | 65.5% |
| CYP2D6 substrate (OOD) | PRIMOL-LLM (Claude Opus 5.5, $K = 3$) | 235 | 232 | 145 | 62.5% |
| CYP2C9 substrate (OOD) | PRIMOL-Rules (Ionizable amine, ±) | 236 | 235 | 166 | 70.6% |
| CYP2C9 substrate (OOD) | PRIMOL-LLM (Claude Opus 5.5, $K = 3$) | 236 | 235 | 177 | 75.3% |
| AmpC $\beta$-lactamase (OOD) | PRIMOL-Rules (Suppress Low TPSA) | 9,030 | 8,978 | 8,764 | 97.6% |
| EGFR → A-431 (OOD) | PRIMOL-LLM (Claude Opus 5.5, $K = 3$) | 774 | 771 | 376 | 48.8% |
| ReFRAME *M. tb* (OOD) | PRIMOL-LLM (Claude Opus 5.5, $K = 3$) | 1,529 | 1,465 | 910 | 62.1% |

Table S2: **Summary of constructed benchmarks, split protocols, and train–test structural similarity.** Sample counts give total molecules per split (excluding the four unmodified TDC scaffold splits used for controlled rule-steering audits). MMTS is the mean maximum pairwise Morgan Tanimoto similarity (radius 2, 2,048 bits) from held-out test molecules to the training set. Every out-of-distribution (OOD) split (i.e., all splits except the BBB PEG shortcut split modified from TDC and the four matched-size stratified random in-distribution controls (High Rand.)) was constructed to enforce a strict per-molecule maximum test-to-train Tanimoto similarity $\max_{j \in \mathcal{D}_{\text{train}}} T(i, j) \leq 0.40$ (100% of held-out test molecules at $T \leq 0.40$). Single-linkage connected-component splitting ($T > 0.40$, components $\leq 80$ capped at 30% test) was used across all four paired ADMET Low-OOD benchmarks (with AMES, BBB, and PAMPA training/validation pools subsampled to $\sim 500/300$ molecules), ReFRAME (25% inactive downsampling in training and validation), and EGFR $\rightarrow$ A-431, guaranteeing zero cross-split analog pairs with $T > 0.40$ to the entire training/validation pool. Deterministic lowest-similarity Taylor–Butina holdout (35/25/40) achieved the identical zero-edge $T \leq 0.40$ boundary ($\max T = 0.311$) to the training/validation pool on the small, fragmented CYP2D6 and CYP2C9 panels. On the ultra-large AmpC screen, non-chaining Taylor–Butina cluster holdout avoided single-linkage percolation (98.9% giant component) while maintaining 100% nearest-train $T \leq 0.40$ by placing intermediate bridging clusters in the validation set as a structural buffer (permitting validation-to-test similarity $> 0.40$), with primary-screen inactives downsampled to 10% in training and validation splits only and all held-out test molecules retained un-downsampled.

| Benchmark | Split protocol | Train/Val $\rightarrow$ Test target | Train | Val | Test | MMTS |
| --- | --- | --- | ---: | ---: | ---: | ---: |
| *Synthetic shortcut benchmark* | | | | | | |
| BBB PEG Shortcut | TDC scaffold + PEG graft | PEG-confounded BBB | 1,421 | 203 | 406 | 0.563 |
| *Paired OOD vs. matched-size random ADMET benchmarks (PRIMOL-LLM)* | | | | | | |
| AMES (Low OOD) | Single-linkage OOD | Mutagenicity | 501 | 302 | 1,780 | 0.213 |
| AMES (High Rand.) | Stratified random | Mutagenicity | 501 | 302 | 1,780 | 0.415 |
| BBB (Low OOD) | Single-linkage OOD | BBB permeation | 500 | 300 | 596 | 0.248 |
| BBB (High Rand.) | Stratified random | BBB permeation | 500 | 300 | 596 | 0.464 |
| HIA (Low OOD) | Single-linkage OOD | Intestinal absorption | 298 | 107 | 173 | 0.274 |
| HIA (High Rand.) | Stratified random | Intestinal absorption | 298 | 107 | 173 | 0.397 |
| PAMPA (Low OOD) | Single-linkage OOD | Passive permeability | 500 | 301 | 610 | 0.276 |
| PAMPA (High Rand.) | Stratified random | Passive permeability | 500 | 301 | 610 | 0.487 |
| *Real-world discovery and cross-assay transfer OOD benchmarks* | | | | | | |
| CYP2D6 substrate | Taylor–Butina OOD | CYP2D6 substrate | 235 | 163 | 266 | 0.221 |
| CYP2C9 substrate | Taylor–Butina OOD | CYP2C9 substrate | 236 | 164 | 266 | 0.216 |
| AmpC $\beta$-lactamase | Taylor–Butina OOD | Primary $\rightarrow$ confirmed hit | 9,030 | 18,114 | 4,961 | 0.310 |
| ReFRAME *M. tb* | Single-linkage OOD | Broth $\rightarrow$ macrophage | 1,529 | 634 | 3,531 | 0.273 |
| EGFR $\rightarrow$ A-431 | Single-linkage OOD | Kinase $\rightarrow$ intact cell | 774 | 140 | 204 | 0.260 |

Table S3: **Validation-selected hyperparameters, rule-following rates, and held-out test AUROC across all 40 ADMET D-MPNN configurations.** Contrastive runs (PRIMOL-Rules and PRIMOL-Random, fixed FFN $[300, 2, \text{on}]$) swept $\alpha \in \{2, 20\}$ and $\tau \in \{0.05, 0.2, 0.45, 0.75\}$; branch-matched Base D-MPNN swept FFN hidden size $h \in \{300, 500\}$, depth $d \in \{1, 2\}$, and batch normalization $\text{BN} \in \{\text{on}, \text{off}\}$. Single-group addition rule-following rates (RF) for Base D-MPNN, PRIMOL-Random, and PRIMOL-Rules and held-out test AUROC (mean ± s.d.) are evaluated across $n = 20$ seeds. PRIMOL-Rules exceeds Base D-MPNN in 39/40 configurations and PRIMOL-Random in 38/40 configurations (the only exceptions are HIA fluorination, where all fluorinated training compounds carried $Y = 1$, precluding $Y = 0$ contrast pairs).

| Dataset | Rule family | Direction | PRIMOL $(\alpha, \tau)$ | Rand. $(\alpha, \tau)$ | Base $(h, d, \text{BN})$ | Base RF | Rand. RF | PRIMOL RF | PRIMOL AUROC | Base AUROC |
|---|---|---|---|---|---|---|---|---|---|---|
| AMES | Basic aliphatic het. | Amplify | (2, 0.2) | (2, 0.2) | (500, 2, off) | 0.593 | 0.629 | 0.924 | 0.866 ± 0.006 | 0.874 ± 0.005 |
| AMES | Basic aliphatic het. | Suppress | (2, 0.75) | (2, 0.2) | (500, 2, on) | 0.563 | 0.375 | 0.910 | 0.848 ± 0.014 | 0.876 ± 0.008 |
| AMES | Carbonyl | Amplify | (2, 0.45) | (2, 0.2) | (500, 2, off) | 0.428 | 0.423 | 0.870 | 0.831 ± 0.015 | 0.875 ± 0.003 |
| AMES | Carbonyl | Suppress | (2, 0.05) | (2, 0.45) | (500, 1, off) | 0.604 | 0.589 | 0.938 | 0.856 ± 0.010 | 0.873 ± 0.003 |
| AMES | Fluorination ([F]) | Amplify | (2, 0.45) | (2, 0.2) | (500, 2, off) | 0.557 | 0.565 | 0.888 | 0.866 ± 0.007 | 0.873 ± 0.005 |
| AMES | Fluorination ([F]) | Suppress | (2, 0.45) | (2, 0.45) | (500, 1, on) | 0.541 | 0.502 | 0.785 | 0.867 ± 0.008 | 0.879 ± 0.005 |
| AMES | Low TPSA | Amplify | (2, 0.05) | (2, 0.2) | (500, 2, on) | 0.462 | 0.494 | 0.641 | 0.860 ± 0.008 | 0.873 ± 0.009 |
| AMES | Low TPSA | Suppress | (2, 0.05) | (2, 0.2) | (500, 2, on) | 0.527 | 0.540 | 0.660 | 0.837 ± 0.014 | 0.873 ± 0.007 |
| AMES | Nuisance substr. | Amplify | (2, 0.05) | (2, 0.75) | (500, 1, off) | 0.730 | 0.649 | 0.798 | 0.866 ± 0.008 | 0.873 ± 0.003 |
| AMES | Nuisance substr. | Suppress | (2, 0.05) | (2, 0.75) | (500, 1, off) | 0.271 | 0.344 | 0.550 | 0.854 ± 0.012 | 0.873 ± 0.003 |
| BBB | Basic aliphatic het. | Amplify | (2, 0.05) | (2, 0.2) | (500, 1, off) | 0.500 | 0.378 | 0.910 | 0.870 ± 0.006 | 0.873 ± 0.004 |
| BBB | Basic aliphatic het. | Suppress | (2, 0.05) | (2, 0.05) | (500, 1, off) | 0.497 | 0.478 | 0.930 | 0.842 ± 0.015 | 0.873 ± 0.004 |
| BBB | Carbonyl | Amplify | (2, 0.05) | (20, 0.75) | (500, 1, off) | 0.329 | 0.244 | 0.827 | 0.848 ± 0.011 | 0.873 ± 0.004 |
| BBB | Carbonyl | Suppress | (2, 0.05) | (20, 0.45) | (500, 1, off) | 0.666 | 0.743 | 0.972 | 0.872 ± 0.011 | 0.873 ± 0.003 |
| BBB | Fluorination ([F]) | Amplify | (2, 0.05) | (2, 0.2) | (500, 1, off) | 0.775 | 0.512 | 0.918 | 0.872 ± 0.010 | 0.872 ± 0.004 |
| BBB | Fluorination ([F]) | Suppress | (2, 0.05) | (2, 0.05) | (500, 1, off) | 0.227 | 0.437 | 0.584 | 0.873 ± 0.008 | 0.872 ± 0.004 |
| BBB | Low TPSA | Amplify | (2, 0.05) | (20, 0.45) | (500, 1, off) | 0.801 | 0.790 | 0.883 | 0.890 ± 0.006 | 0.872 ± 0.004 |
| BBB | Low TPSA | Suppress | (2, 0.05) | (2, 0.05) | (500, 2, off) | 0.191 | 0.206 | 0.436 | 0.819 ± 0.017 | 0.876 ± 0.003 |
| BBB | Nuisance substr. | Amplify | (2, 0.05) | (20, 0.45) | (500, 2, off) | 0.366 | 0.339 | 0.525 | 0.861 ± 0.011 | 0.876 ± 0.004 |
| BBB | Nuisance substr. | Suppress | (2, 0.05) | (2, 0.05) | (500, 1, off) | 0.617 | 0.660 | 0.771 | 0.880 ± 0.008 | 0.872 ± 0.004 |
| HIA | Basic aliphatic het. | Amplify | (2, 0.2) | (2, 0.75) | (500, 2, on) | 0.451 | 0.722 | 0.979 | 0.965 ± 0.004 | 0.972 ± 0.009 |
| HIA | Basic aliphatic het. | Suppress | (2, 0.2) | (2, 0.2) | (500, 2, on) | 0.544 | 0.493 | 0.705 | 0.977 ± 0.004 | 0.972 ± 0.007 |
| HIA | Carbonyl | Amplify | (2, 0.45) | (2, 0.45) | (300, 1, on) | 0.214 | 0.184 | 0.592 | 0.966 ± 0.007 | 0.972 ± 0.006 |
| HIA | Carbonyl | Suppress | (2, 0.2) | (2, 0.2) | (500, 1, on) | 0.794 | 0.838 | 0.950 | 0.970 ± 0.006 | 0.971 ± 0.006 |
| HIA | Fluorination ([F]) | Amplify | (2, 0.75) | (2, 0.75) | (500, 1, on) | 0.920 | 0.363 | 0.319 | 0.964 ± 0.007 | 0.971 ± 0.007 |
| HIA | Fluorination ([F]) | Suppress | (2, 0.75) | (2, 0.45) | (300, 1, on) | 0.078 | 0.517 | 0.236 | 0.974 ± 0.005 | 0.971 ± 0.007 |
| HIA | Low TPSA | Amplify | (2, 0.2) | (2, 0.45) | (500, 2, on) | 0.874 | 0.836 | 0.905 | 0.973 ± 0.005 | 0.973 ± 0.007 |
| HIA | Low TPSA | Suppress | (2, 0.45) | (2, 0.75) | (500, 1, on) | 0.158 | 0.184 | 0.401 | 0.981 ± 0.005 | 0.970 ± 0.007 |
| HIA | Nuisance substr. | Amplify | (2, 0.75) | (2, 0.45) | (500, 1, on) | 0.248 | 0.218 | 0.384 | 0.984 ± 0.004 | 0.971 ± 0.007 |
| HIA | Nuisance substr. | Suppress | (20, 0.45) | (2, 0.75) | (500, 1, on) | 0.753 | 0.777 | 0.853 | 0.959 ± 0.006 | 0.970 ± 0.008 |
| PAMPA | Basic aliphatic het. | Amplify | (2, 0.05) | (2, 0.05) | (500, 2, off) | 0.259 | 0.502 | 0.951 | 0.723 ± 0.011 | 0.727 ± 0.015 |
| PAMPA | Basic aliphatic het. | Suppress | (2, 0.05) | (20, 0.45) | (500, 1, off) | 0.690 | 0.449 | 0.929 | 0.753 ± 0.013 | 0.754 ± 0.013 |
| PAMPA | Carbonyl | Amplify | (2, 0.05) | (2, 0.2) | (500, 1, off) | 0.244 | 0.217 | 0.885 | 0.696 ± 0.021 | 0.752 ± 0.013 |
| PAMPA | Carbonyl | Suppress | (2, 0.05) | (20, 0.2) | (500, 1, off) | 0.758 | 0.802 | 0.985 | 0.723 ± 0.018 | 0.753 ± 0.012 |
| PAMPA | Fluorination ([F]) | Amplify | (2, 0.05) | (2, 0.05) | (500, 1, off) | 0.443 | 0.328 | 0.768 | 0.741 ± 0.011 | 0.754 ± 0.012 |
| PAMPA | Fluorination ([F]) | Suppress | (2, 0.05) | (2, 0.05) | (500, 1, off) | 0.560 | 0.741 | 0.960 | 0.763 ± 0.013 | 0.754 ± 0.011 |
| PAMPA | Low TPSA | Amplify | (2, 0.05) | (2, 0.2) | (500, 1, off) | 0.844 | 0.820 | 0.897 | 0.765 ± 0.012 | 0.753 ± 0.013 |
| PAMPA | Low TPSA | Suppress | (2, 0.05) | (2, 0.05) | (500, 1, off) | 0.154 | 0.119 | 0.357 | 0.734 ± 0.022 | 0.754 ± 0.012 |
| PAMPA | Nuisance substr. | Amplify | (2, 0.05) | (2, 0.45) | (500, 1, off) | 0.179 | 0.232 | 0.495 | 0.753 ± 0.012 | 0.755 ± 0.010 |
| PAMPA | Nuisance substr. | Suppress | (2, 0.05) | (2, 0.2) | (300, 2, off) | 0.819 | 0.791 | 0.866 | 0.772 ± 0.012 | 0.738 ± 0.013 |

Table S4: **Validation-selected hyperparameters and 20-seed performance across the 40-configuration ADMET MiniMol rule-steering benchmark.** Selected $(\alpha, \tau)$ pairs for PRIMOL-MiniMol and branch-matched PRIMOL-Random ($\alpha \in \{10, 100\}$, $\tau \in \{0.25, 0.5, 0.75\}$), single-group addition rule-following rates (RF), held-out test AUROC (mean ± s.d., $n = 20$ seeds), and paired $\Delta_{\text{AUROC}}$ (PRIMOL-MiniMol minus Base MiniMol) across AMES, BBB, HIA, and PAMPA.

| Dataset | Rule family | Mode | PRIMOL $(\alpha, \tau)$ | Rand. $(\alpha, \tau)$ | Base RF | Rand. RF | PRIMOL RF | Base AUROC | PRIMOL AUROC | $\Delta_{\text{AUROC}}$ |
|---|---|---|---|---|---|---|---|---|---|---|
| AMES | Basic aliph. het. | Amplify | (10, 0.25) | (10, 0.75) | 0.506 | 0.501 | 0.532 | 0.909 ± 0.002 | 0.887 ± 0.003 | −0.022 |
| AMES | Basic aliph. het. | Suppress | (10, 0.25) | (10, 0.75) | 0.494 | 0.517 | 0.609 | 0.909 ± 0.002 | 0.890 ± 0.003 | −0.019 |
| AMES | Carbonyl | Amplify | (10, 0.25) | (10, 0.75) | 0.494 | 0.509 | 0.544 | 0.909 ± 0.002 | 0.897 ± 0.004 | −0.012 |
| AMES | Carbonyl | Suppress | (10, 0.5) | (10, 0.75) | 0.506 | 0.509 | 0.607 | 0.909 ± 0.002 | 0.892 ± 0.004 | −0.016 |
| AMES | Fluorination | Amplify | (10, 0.25) | (10, 0.25) | 0.585 | 0.530 | 0.761 | 0.909 ± 0.002 | 0.870 ± 0.008 | −0.039 |
| AMES | Fluorination | Suppress | (10, 0.75) | (10, 0.75) | 0.414 | 0.476 | 0.562 | 0.909 ± 0.002 | 0.883 ± 0.008 | −0.025 |
| AMES | Low TPSA | Amplify | (10, 0.75) | (10, 0.75) | 0.446 | 0.425 | 0.419 | 0.909 ± 0.002 | 0.889 ± 0.003 | −0.020 |
| AMES | Low TPSA | Suppress | (10, 0.5) | (10, 0.25) | 0.554 | 0.576 | 0.574 | 0.909 ± 0.002 | 0.898 ± 0.004 | −0.010 |
| AMES | Nuisance motif | Amplify | (100, 0.25) | (10, 0.75) | 0.647 | 0.673 | 0.751 | 0.909 ± 0.002 | 0.896 ± 0.003 | −0.013 |
| AMES | Nuisance motif | Suppress | (10, 0.75) | (10, 0.5) | 0.354 | 0.337 | 0.430 | 0.909 ± 0.002 | 0.888 ± 0.002 | −0.020 |
| BBB | Basic aliph. het. | Amplify | (10, 0.25) | (10, 0.25) | 0.310 | 0.272 | 0.437 | 0.898 ± 0.004 | 0.896 ± 0.003 | −0.001 |
| BBB | Basic aliph. het. | Suppress | (10, 0.25) | (10, 0.25) | 0.690 | 0.624 | 0.762 | 0.898 ± 0.004 | 0.899 ± 0.003 | +0.001 |
| BBB | Carbonyl | Amplify | (10, 0.5) | (100, 0.5) | 0.322 | 0.327 | 0.470 | 0.898 ± 0.004 | 0.903 ± 0.005 | +0.005 |
| BBB | Carbonyl | Suppress | (10, 0.25) | (100, 0.25) | 0.677 | 0.565 | 0.873 | 0.898 ± 0.004 | 0.902 ± 0.004 | +0.004 |
| BBB | Fluorination | Amplify | (10, 0.75) | (10, 0.25) | 0.571 | 0.474 | 0.645 | 0.898 ± 0.004 | 0.892 ± 0.007 | −0.006 |
| BBB | Fluorination | Suppress | (100, 0.25) | (10, 0.5) | 0.429 | 0.525 | 0.833 | 0.898 ± 0.004 | 0.891 ± 0.007 | −0.007 |
| BBB | Low TPSA | Amplify | (100, 0.25) | (100, 0.25) | 0.777 | 0.805 | 0.911 | 0.898 ± 0.004 | 0.901 ± 0.004 | +0.003 |
| BBB | Low TPSA | Suppress | (10, 0.25) | (10, 0.5) | 0.223 | 0.227 | 0.178 | 0.898 ± 0.004 | 0.906 ± 0.004 | +0.008 |
| BBB | Nuisance motif | Amplify | (10, 0.25) | (10, 0.25) | 0.292 | 0.266 | 0.278 | 0.898 ± 0.004 | 0.907 ± 0.003 | +0.009 |
| BBB | Nuisance motif | Suppress | (100, 0.5) | (10, 0.25) | 0.708 | 0.714 | 0.813 | 0.898 ± 0.004 | 0.908 ± 0.004 | +0.010 |
| HIA | Basic aliph. het. | Amplify | (10, 0.25) | (10, 0.5) | 0.559 | 0.530 | 0.702 | 0.988 ± 0.002 | 0.988 ± 0.002 | 0.000 |
| HIA | Basic aliph. het. | Suppress | (10, 0.25) | (10, 0.25) | 0.441 | 0.518 | 0.755 | 0.988 ± 0.002 | 0.979 ± 0.010 | −0.009 |
| HIA | Carbonyl | Amplify | (10, 0.25) | (10, 0.25) | 0.480 | 0.529 | 0.694 | 0.988 ± 0.002 | 0.980 ± 0.005 | −0.008 |
| HIA | Carbonyl | Suppress | (10, 0.25) | (10, 0.75) | 0.520 | 0.499 | 0.928 | 0.988 ± 0.002 | 0.970 ± 0.007 | −0.018 |
| HIA | Fluorination | Amplify | (10, 0.75) | (100, 0.75) | 0.560 | 0.361 | 0.875 | 0.988 ± 0.003 | 0.987 ± 0.005 | −0.001 |
| HIA | Fluorination | Suppress | (10, 0.25) | (100, 0.75) | 0.443 | 0.515 | 0.519 | 0.988 ± 0.002 | 0.985 ± 0.005 | −0.003 |
| HIA | Low TPSA | Amplify | (100, 0.25) | (100, 0.5) | 0.678 | 0.534 | 0.727 | 0.988 ± 0.002 | 0.981 ± 0.005 | −0.007 |
| HIA | Low TPSA | Suppress | (10, 0.25) | (100, 0.75) | 0.322 | 0.429 | 0.458 | 0.988 ± 0.002 | 0.985 ± 0.006 | −0.003 |
| HIA | Nuisance motif | Amplify | (10, 0.25) | (10, 0.5) | 0.381 | 0.426 | 0.421 | 0.988 ± 0.002 | 0.982 ± 0.003 | −0.006 |
| HIA | Nuisance motif | Suppress | (10, 0.25) | (100, 0.25) | 0.619 | 0.716 | 0.742 | 0.988 ± 0.002 | 0.983 ± 0.006 | −0.005 |
| PAMPA | Basic aliph. het. | Amplify | (10, 0.5) | (10, 0.5) | 0.400 | 0.408 | 0.571 | 0.815 ± 0.007 | 0.823 ± 0.009 | +0.009 |
| PAMPA | Basic aliph. het. | Suppress | (10, 0.75) | (100, 0.5) | 0.600 | 0.593 | 0.629 | 0.815 ± 0.007 | 0.785 ± 0.012 | −0.030 |
| PAMPA | Carbonyl | Amplify | (10, 0.75) | (10, 0.75) | 0.267 | 0.241 | 0.445 | 0.815 ± 0.007 | 0.791 ± 0.010 | −0.023 |
| PAMPA | Carbonyl | Suppress | (10, 0.5) | (100, 0.75) | 0.731 | 0.797 | 0.808 | 0.815 ± 0.007 | 0.814 ± 0.010 | −0.001 |
| PAMPA | Fluorination | Amplify | (10, 0.75) | (10, 0.75) | 0.348 | 0.580 | 0.644 | 0.814 ± 0.007 | 0.808 ± 0.009 | −0.006 |
| PAMPA | Fluorination | Suppress | (10, 0.5) | (100, 0.75) | 0.652 | 0.701 | 0.795 | 0.815 ± 0.007 | 0.818 ± 0.009 | +0.003 |
| PAMPA | Low TPSA | Amplify | (100, 0.25) | (100, 0.75) | 0.735 | 0.817 | 0.806 | 0.814 ± 0.007 | 0.818 ± 0.009 | +0.004 |
| PAMPA | Low TPSA | Suppress | (100, 0.25) | (10, 0.75) | 0.266 | 0.270 | 0.243 | 0.814 ± 0.007 | 0.802 ± 0.013 | −0.012 |
| PAMPA | Nuisance motif | Amplify | (100, 0.5) | (100, 0.75) | 0.252 | 0.180 | 0.258 | 0.820 ± 0.008 | 0.805 ± 0.012 | −0.015 |
| PAMPA | Nuisance motif | Suppress | (100, 0.5) | (100, 0.5) | 0.757 | 0.827 | 0.826 | 0.815 ± 0.007 | 0.805 ± 0.012 | −0.010 |

Table S5: **Full 20-seed out-of-distribution performance and ionizable-amine counterfactual concordance on CYP2D6 and CYP2C9.** Models were evaluated on strict Low-Tanimoto Taylor–Butina OOD splits (35/25/40, $\max T = 0.311$; $n = 20$ random seeds). Validation-selected hyperparameters show FFN $(h, d, \mathrm{BN})$ for Base D-MPNN and D-MPNN + Descriptor (appending whole-molecule ionizable-amine count), or contrastive $(\alpha, \tau)$ for PRIMOL-Rules, zero-shot PRIMOL-LLM (Claude Opus 5.5, 512-dim projection head), and their branch-matched PRIMOL-Random controls. Reported are held-out OOD test AUROC (mean ± s.d.), paired $\Delta_{\mathrm{AUROC}}$ versus Base D-MPNN, two-sided paired $t$-test $p$-values versus Base D-MPNN ($p_{\mathrm{Base}}$), D-MPNN + Descriptor ($p_{\mathrm{Desc}}$), and branch-matched PRIMOL-Random ($p_{\mathrm{Rand}}$), and single-group ionizable-amine (IA) grafting rule-following rate (RF; 1,185 edits on CYP2D6, 1,170 edits on CYP2C9) evaluated in each row's specified direction (concordant +IA on CYP2D6 and −IA on CYP2C9 unless marked as discordant). Head-to-head concordant versus discordant PRIMOL-Rules: CYP2D6 $\Delta_{\mathrm{AUROC}} = +0.042$ ($p = 1.1 \times 10^{-8}$); CYP2C9 $\Delta_{\mathrm{AUROC}} = +0.040$ ($p = 7.1 \times 10^{-8}$).

| Method / Prior | Selected hparams | OOD AUROC | $\Delta_{\mathrm{Base}}$ | $p_{\mathrm{Base}}$ | $p_{\mathrm{Desc}}$ | $p_{\mathrm{Rand}}$ | IA Direction | IA RF (mean ± s.d.) |
|---|---|---|---|---|---|---|---|---|
| *CYP2D6 substrate OOD (235 train / 163 val / 266 test; anionic active site favors protonated basic amines)* | | | | | | | | |
| Base D-MPNN | $(500, 2, \mathrm{off})$ | $0.727 \pm 0.005$ | – | – | 0.23 | – | +IA | $0.894 \pm 0.022$ |
| D-MPNN + Descriptor (IA count) | $(300, 1, \mathrm{off})$ | $0.730 \pm 0.005$ | +0.002 | 0.23 | – | – | +IA | $0.916 \pm 0.016$ |
| PRIMOL-Rules (+IA, concordant) | $(\alpha=20, \tau=0.05)$ | $0.741 \pm 0.014$ | +0.014 | $4.5 \times 10^{-4}$ | $2.3 \times 10^{-3}$ | $1.5 \times 10^{-6}$ | +IA | $0.971 \pm 0.014$ |
| Matched PRIMOL-Random (+IA) | $(\alpha=20, \tau=0.05)$ | $0.720 \pm 0.018$ | −0.007 | 0.14 | 0.038 | – | +IA | $0.903 \pm 0.043$ |
| PRIMOL-Rules (−IA, discordant) | $(\alpha=2, \tau=0.05)$ | $0.699 \pm 0.017$ | −0.029 | $3.3 \times 10^{-6}$ | $1.9 \times 10^{-7}$ | $8.2 \times 10^{-12}$ | −IA | $0.197 \pm 0.071$ |
| Matched PRIMOL-Random (−IA) | $(\alpha=2, \tau=0.2)$ | $0.737 \pm 0.012$ | +0.009 | 0.014 | 0.019 | – | −IA | $0.071 \pm 0.025$ |
| PRIMOL-LLM (zero-shot) | $(\alpha=2, \tau=0.6)$ | $0.748 \pm 0.007$ | +0.020 | $1.9 \times 10^{-9}$ | $5.6 \times 10^{-9}$ | $1.3 \times 10^{-7}$ | +IA | $0.958 \pm 0.013$ |
| Matched PRIMOL-Random (LLM) | $(\alpha=2, \tau=0.9)$ | $0.734 \pm 0.009$ | +0.007 | 0.010 | 0.057 | – | +IA | $0.902 \pm 0.031$ |
| *CYP2C9 substrate OOD (236 train / 164 val / 266 test; cationic active site disfavors protonated basic amines)* | | | | | | | | |
| Base D-MPNN | $(300, 1, \mathrm{on})$ | $0.526 \pm 0.015$ | – | – | $9.6 \times 10^{-5}$ | – | −IA | $0.668 \pm 0.053$ |
| D-MPNN + Descriptor (IA count) | $(500, 2, \mathrm{off})$ | $0.550 \pm 0.013$ | +0.024 | $9.6 \times 10^{-5}$ | – | – | −IA | $0.938 \pm 0.014$ |
| PRIMOL-Rules (−IA, concordant) | $(\alpha=2, \tau=0.45)$ | $0.569 \pm 0.017$ | +0.043 | $5.3 \times 10^{-9}$ | $1.2 \times 10^{-3}$ | $3.5 \times 10^{-8}$ | −IA | $0.971 \pm 0.008$ |
| Matched PRIMOL-Random (−IA) | $(\alpha=20, \tau=0.45)$ | $0.522 \pm 0.025$ | −0.004 | 0.61 | $1.9 \times 10^{-4}$ | – | −IA | $0.700 \pm 0.081$ |
| PRIMOL-Rules (+IA, discordant) | $(\alpha=2, \tau=0.2)$ | $0.529 \pm 0.019$ | +0.003 | 0.67 | $2.8 \times 10^{-4}$ | 0.38 | +IA | $0.426 \pm 0.063$ |
| Matched PRIMOL-Random (+IA) | $(\alpha=2, \tau=0.05)$ | $0.532 \pm 0.012$ | +0.006 | 0.16 | $8.6 \times 10^{-5}$ | – | +IA | $0.244 \pm 0.063$ |
| PRIMOL-LLM (zero-shot) | $(\alpha=20, \tau=0.3)$ | $0.553 \pm 0.019$ | +0.027 | $5.3 \times 10^{-5}$ | 0.58 | $9.4 \times 10^{-7}$ | −IA | $0.818 \pm 0.040$ |
| Matched PRIMOL-Random (LLM) | $(\alpha=20, \tau=0.3)$ | $0.521 \pm 0.021$ | −0.006 | 0.39 | $5.9 \times 10^{-5}$ | – | −IA | $0.699 \pm 0.075$ |

Table S6: **Validation-selected hyperparameters and 20-seed performance across all 12 PRIMOL-LLM benchmarks.** Offline Claude Opus 5.5 annotations ($K = 3$ unanimous passes, label-blind with $y_i = 0$ sign inversion) trained with a 1-layer 512-dimensional projection head across the 8-configuration SoftTau grid ($\alpha \in \{2, 20\}$, $\tau \in \{0.3, 0.6, 0.9, 0.95\}$). Reported are selected $(\alpha, \tau)$ pairs, held-out test AUROC (mean ± s.d., $n = 20$ seeds), paired $\Delta_{\text{AUROC}}$ (PRIMOL-LLM minus Base D-MPNN), and two-sided paired $t$-test $p$-values versus Base D-MPNN ($p_{\text{Base}}$) and dataset-wide marginal PRIMOL-Random ($p_{\text{Rand}}$).

| **Benchmark** | **LLM** $(\alpha, \tau)$ | **Rand.** $(\alpha, \tau)$ | **Base D-MPNN** | **PRIMOL-Random** | **PRIMOL-LLM** | $\Delta_{\text{AUROC}}$ | $p_{\text{Base}}$ | $p_{\text{Rand}}$ |
| --- | --- | --- | --- | --- | --- | --- | --- | --- |
| *Paired ADMET Low-Similarity OOD vs. matched-size High-Similarity random splits* | | | | | | | | |
| AMES (Low OOD) | (2, 0.9) | (20, 0.9) | 0.625 ± 0.013 | 0.567 ± 0.020 | 0.662 ± 0.012 | +0.038 | $2.3 \times 10^{-8}$ | $9.0 \times 10^{-14}$ |
| AMES (High Rand.) | (2, 0.3) | (2, 0.3) | 0.811 ± 0.006 | 0.811 ± 0.006 | 0.826 ± 0.004 | +0.015 | $1.5 \times 10^{-9}$ | $1.9 \times 10^{-10}$ |
| BBB (Low OOD) | (2, 0.3) | (2, 0.9) | 0.701 ± 0.019 | 0.689 ± 0.024 | 0.714 ± 0.014 | +0.012 | 0.0010 | $3.5 \times 10^{-6}$ |
| BBB (High Rand.) | (20, 0.95) | (2, 0.3) | 0.874 ± 0.007 | 0.879 ± 0.008 | 0.879 ± 0.006 | +0.005 | 0.0060 | 0.87 |
| HIA (Low OOD) | (20, 0.95) | (2, 0.95) | 0.922 ± 0.007 | 0.914 ± 0.013 | 0.951 ± 0.008 | +0.029 | $6.4 \times 10^{-12}$ | $7.5 \times 10^{-10}$ |
| HIA (High Rand.) | (2, 0.3) | (2, 0.3) | 0.975 ± 0.005 | 0.975 ± 0.005 | 0.983 ± 0.003 | +0.008 | $6.1 \times 10^{-8}$ | $9.8 \times 10^{-7}$ |
| PAMPA (Low OOD) | (20, 0.6) | (2, 0.9) | 0.594 ± 0.009 | 0.553 ± 0.019 | 0.640 ± 0.014 | +0.046 | $1.6 \times 10^{-11}$ | $1.2 \times 10^{-14}$ |
| PAMPA (High Rand.) | (20, 0.6) | (2, 0.95) | 0.702 ± 0.011 | 0.689 ± 0.012 | 0.718 ± 0.011 | +0.016 | $1.6 \times 10^{-4}$ | $6.1 \times 10^{-8}$ |
| *Real-world discovery and cross-assay transfer OOD benchmarks* | | | | | | | | |
| CYP2D6 substrate (OOD) | (2, 0.6) | (2, 0.9) | 0.727 ± 0.005 | 0.734 ± 0.009 | 0.748 ± 0.007 | +0.020 | $1.9 \times 10^{-9}$ | $1.3 \times 10^{-7}$ |
| CYP2C9 substrate (OOD) | (20, 0.3) | (20, 0.3) | 0.526 ± 0.015 | 0.521 ± 0.021 | 0.553 ± 0.019 | +0.027 | $5.3 \times 10^{-5}$ | $9.4 \times 10^{-7}$ |
| EGFR → A-431 (OOD) | (2, 0.9) | (2, 0.9) | 0.647 ± 0.028 | 0.658 ± 0.045 | 0.704 ± 0.036 | +0.057 | $7.0 \times 10^{-6}$ | $2.1 \times 10^{-5}$ |
| ReFRAME *M. tb* (OOD) | (20, 0.3) | (2, 0.9) | 0.680 ± 0.043 | 0.702 ± 0.060 | 0.843 ± 0.011 | +0.163 | $4.7 \times 10^{-12}$ | $1.6 \times 10^{-9}$ |

Table S7: **Validation-selected hyperparameters and 20-seed performance on the synthetic BBB PEG shortcut and AmpC $\beta$-lactamase OOD artifact-suppression benchmarks.** All contrastive runs (PRIMOL-Rules and branch-matched dataset-wide marginal PRIMOL-Random) used a fixed FFN $(300, 2, \text{on})$ with a 1-layer 512-dimensional projection head and swept $\alpha \in \{2, 20\} \times \tau \in \{0.05, 0.2, 0.45, 0.75\}$; Base D-MPNN and D-MPNN + Descriptor (appending whole-molecule RDKit TPSA on AmpC) swept FFN hidden size $h \in \{300, 500\}$, depth $d \in \{1, 2\}$, and batch normalization $\text{BN} \in \{\text{on}, \text{off}\}$. On BBB PEG shortcut, each prior panel lists its independently swept branch-matched Base D-MPNN (matching Supplementary Figure S10b,c). Reported are held-out test AUROC (mean ± s.d., $n = 20$ seeds), paired $\Delta_{\text{Base}}$ versus Base D-MPNN, and two-sided paired $t$-test $p$-values versus Base D-MPNN ($p_{\text{Base}}$), D-MPNN + Descriptor ($p_{\text{Desc}}$), and branch-matched PRIMOL-Random ($p_{\text{Rand}}$). On AmpC, PRIMOL-Rules also raised confirmed-hit versus colloidal-aggregator triage AUROC to $0.655 \pm 0.075$ versus $0.384 \pm 0.031$ for Base D-MPNN ($p = 4.1 \times 10^{-12}$), $0.393 \pm 0.048$ for D-MPNN + Descriptor ($p = 4.6 \times 10^{-13}$), and $0.418 \pm 0.052$ for PRIMOL-Random ($p = 6.7 \times 10^{-12}$).

| **Method / Prior** | **Selected hparams** | **Test AUROC** | $\Delta_{\text{Base}}$ | $p_{\text{Base}}$ | $p_{\text{Desc}}$ | $p_{\text{Rand}}$ |
| --- | --- | --- | --- | --- | --- | --- |
| *Synthetic BBB PEG shortcut — Direct prior (1,421 train / 203 val / 406 test; $N_{\text{pair}} = 47$)* | | | | | | |
| Base D-MPNN | $(500, 1, \text{off})$ | $0.811 \pm 0.009$ | – | – | – | – |
| PRIMOL-Rules (Suppress PEG motif) | ($\alpha$=20, $\tau$=0.45) | $0.884 \pm 0.010$ | +0.073 | $6.8 \times 10^{-18}$ | – | $1.1 \times 10^{-8}$ |
| Matched PRIMOL-Random (PEG) | ($\alpha$=2, $\tau$=0.05) | $0.828 \pm 0.027$ | +0.017 | 0.016 | – | – |
| *Synthetic BBB PEG shortcut — Indirect prior (1,421 train / 203 val / 406 test; $N_{\text{pair}} = 1{,}268$)* | | | | | | |
| Base D-MPNN | $(500, 2, \text{off})$ | $0.806 \pm 0.012$ | – | – | – | – |
| PRIMOL-Rules (Amplify Low TPSA) | ($\alpha$=2, $\tau$=0.05) | $0.840 \pm 0.013$ | +0.035 | $4.3 \times 10^{-11}$ | – | 0.059 |
| Matched PRIMOL-Random (Low TPSA) | ($\alpha$=2, $\tau$=0.05) | $0.826 \pm 0.027$ | +0.020 | $9.5 \times 10^{-3}$ | – | – |
| *AmpC $\beta$-lactamase MLSMR OOD (AID 485341 → AID 485294; 9,030 train / 18,114 val / 4,961 test; 21 test dual-actives; $N_{\text{pair}} = 8{,}764$)* | | | | | | |
| Base D-MPNN | $(300, 2, \text{off})$ | $0.659 \pm 0.023$ | – | – | 0.67 | – |
| D-MPNN + Descriptor (TPSA) | $(300, 1, \text{off})$ | $0.656 \pm 0.028$ | −0.003 | 0.67 | – | – |
| PRIMOL-Rules (Suppress Low TPSA) | ($\alpha$=2, $\tau$=0.75) | $0.783 \pm 0.054$ | +0.124 | $2.1 \times 10^{-8}$ | $8.3 \times 10^{-10}$ | $4.4 \times 10^{-9}$ |
| Matched PRIMOL-Random (Low TPSA) | ($\alpha$=2, $\tau$=0.45) | $0.648 \pm 0.057$ | −0.011 | 0.47 | 0.58 | – |
